# Protein Module Detection Analysis in Single-Cell Proteomics

**DOI:** 10.64898/2026.12.11.773216

**Authors:** Enes Sefa Ayar, Laurent Gatto

## Abstract

Proteins do not operate in isolation. They interact with other protein to form complexes and act as part of large networks to execute their functions. Identifying groups of correlated proteins, or protein modules, can reveal this functional organization. Single-cell proteomics (SCP) enables the detection of modules at cellular resolution, but strong batch effects and abundant missing values challenge correlation-based analyses, and it remains unclear how analysis choices shape the resulting modules. Here, we evaluate protein module detection in seven public SCP datasets, combining four pre-processing strategies, nine module detection methods and a parameter grid into 16,347 module sets. Module composition and biological interpretation are highly sensitive to these choices, with pre-processing having the largest effect. Ranking module sets by their biological homogeneity against KEGG and GO annotations, standardized against randomized module sets, shows that SCP-specific pre-processing (scplainer and omicsGMF), combined with spectral clustering or self-organizing maps, produced the most coherent modules. The best module sets recover housekeeping modules related to translation, proteostasis and energy metabolism alongside context-specific themes, but they favored well-quantified proteins. We provide recommendations to make more robust correlation-based analysis and make all results available as an opensource R package scpCor.

## Introduction

Proteins are the key molecules in executing biological functions, and they cooperate as part of protein complexes or biological pathways. Correlation in their abundance suggests functional interdependence, offering insight into biological functions. ^1,2^ Many computational approaches have been developed to detect groups of correlated proteins, also called modules. However, most were developed for transcriptomic data and rely on the assumption that gene expression levels can be used to identify functionally related protein groups. In contrast, proteomics directly measures protein levels, eliminating this assumption and offering a more accurate view of functional protein relationships. Until the last decade, technical hurdles such as severe sample loss, and the cost of high-throughput scaling, restricted proteomics to bulk measurements. ^3^ Bulk measurements, however, obscure cell-to-cell variability by averaging signals across heterogeneous populations. Advances in sample preparation and multiplexing workflows enabled high-throughput single-cell proteomics (SCP). SCP quantifies protein levels at single-cell resolution and preserves cellular heterogeneity, enabling the discovery of dynamic and context-specific protein modules that are often masked in bulk measurements. ^4,5^ Existing computational workflows optimized for transcriptomic and bulk data may not be well-suited for SCP data, which presents unique challenges such as strong batch effects and a high number of missing values. ^6^ Collectively, these technical issues may confound correlation-based analyses, inflate false associations, and bias module detection. SCP studies employ widely varying workflows, differing both in pre-processing and in downstream module detection. ^7^ Each method includes numerous tunable parameters that further shape the detected modules. Consequently, different combinations of pre-processing choices, module detection methods, and parameter settings yield markedly different module sets and biological interpretations for the same dataset. These uncertainties highlight the need for a systematic and reliable evaluation of SCP module detection workflows. There is thus a pressing need to highlight the impact of analysis decisions and guide the biologically reliable strategies for protein module detection in SCP.

To address this need, we generated module sets using widely used pre-processing approaches and module detection methods applied to single-cell proteomics datasets. First, we show that different pre-processing strategies, module detection methods, and parameter settings can lead to distinct protein module sets and, consequently, inconsistency in biological interpretations. We then assessed the biological relevance of the resulting modules based on their concordance with known biology, such as KEGG (Kyoto Encyclopedia of Genes and Genomes) Pathways, and GO (Gene Ontology) Terms. ^8,9^ We also generated random module sets for each real module set, constrained by protein occurrences in the annotation databases, and computed empirical p-values and z-scores, which enabled the more robust evaluation of pipelines. Finally, we evaluated biologically most coherent module sets and their interpretations. All our results are provided as an R ^10^ package scpCor, ^11^ allowing full reproducibility and inspection our this work. This comprehensive evaluation highlights the inherent inconsistency of protein module detection analysis and provides a critical view for distinguishing true biological signals from technical artifacts in SCP.

## Materials and Methods

### Overview

We evaluated how analysis decisions shape protein module detection in single cell proteomics data (Figure 1). We applied 4 pre-processing strategies and 9 module detection methods, across many parameter settings, to 7 publicly available datasets, detecting module sets separately within each treatment or cell-type. We then compare the resulting module sets that are obtained from the same dataset and condition but different analysis choices. First, we show how much analysis choices change the modules and their interpretations using the Jaccard Index. Then, we rank module sets by comparing them against known pathway and ontology annotations by their biological coherence using the Biological Homogeneity Index. Ranking involves randomized module sets as a null baseline to derive empirical significance. The most biologically coherent module sets point to the combinations of pre-processing and module detection choices that best match biological annotations. Finally, we assessed the robustness of interpretations made for one of the best-ranked module sets across the GO releases and protein-protein interaction networks.

**Figure 1:**
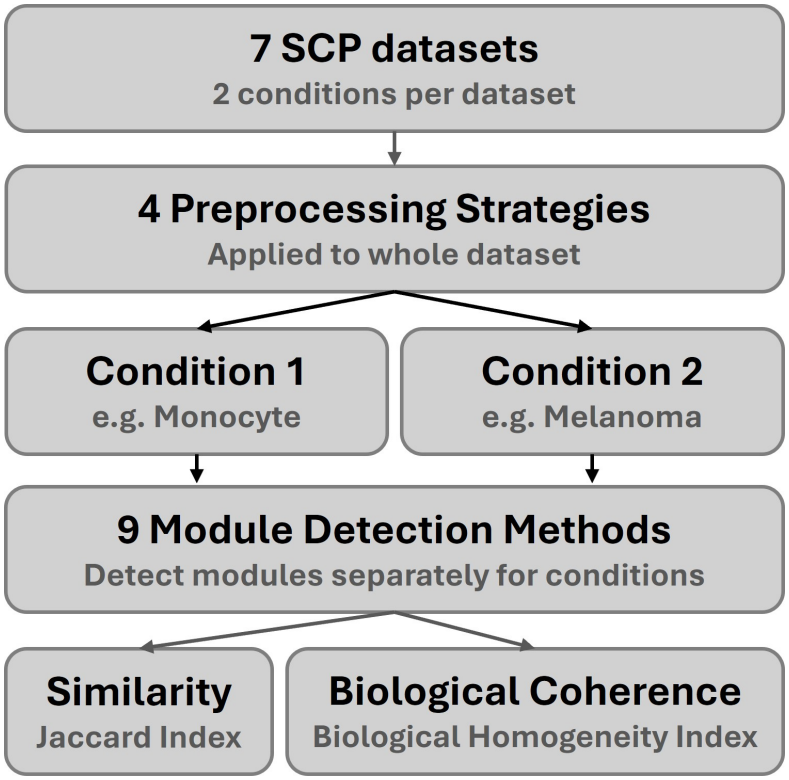
Overview of the protein module detection evaluation using single-cell proteomics datasets and common module detection analysis practices.

### Data collection and pre-processing

We analyzed seven publicly available single-cell proteomics (SCP) datasets. ^4,5,12–16^ Each dataset consists of at least two cell types or experimental conditions, providing a broad landscape of biological and technical heterogeneity (Table 1, Supporting Information Figures 1.1–1.7). Given the numerous pre-processing options in SCP, we selected four strategies to evaluate their impact on protein module detection. The first strategy used the original publication pre-processing where available or minimal processing procedures described in the scplainer but batch correction methods were not applied to keep technical variability. The second strategy followed the original publications, where missing values were typically imputed, and batch effects were corrected based on the imputed data. The third strategy used the scplainer approach to correct batch effects without imputation. ^17^ The fourth strategy used omicsGMF, a generalized matrix factorization framework that performs batch correction and dimensionality reduction. ^18^ We further processed the scplainer and omicsGMF outputs to accommodate module detection methods that cannot handle missing values. For this, we filtered out proteins with the highest proportion of missing data until a complete protein-protein correlation matrix could be computed. These filtered proteins were removed from the quantitative protein-cell matrix, and the remaining missing values were imputed using sample-wise KNN. Detailed descriptions of all pre-processing steps applied to each dataset are provided in the Supporting Information Notes 1.

**Table 1:** Single-Cell Proteomics (SCP) Datasets Used For Module Detection Evaluation. This table summarizes the seven publicly available single-cell proteomics datasets selected to evaluate the robustness of protein module detection workflows. They reflect the technical landscape of the field (raw data analysis, multiplexing, and throughput) and biological heterogeneity (treatments and cell types).

| **Study** | **Data processing** | **Multiplexing** | **Conditions** | **Cells** | **Proteins** |
|---|---|---|---|---|---|
| Leduc et al. (2022) | MaxQuant (1.6.17.0)<br>+ DART-ID | TMT-18plex | Melanoma / Monocytes | 773/783 | 2844 |
| Derks et al. (2023) | DIA-NN (1.8.1 beta 16) | mTRAQ-3plex | Melanoma / U-937 | 53/47 | 1475 |
| Khan et al. (2025) | MaxQuant (2.4.13.0)<br>+ DART-ID | TMT-16plex | TGFβ Treatment (MCF-10A cells) | 137/132 | 4096 |
| Schoof et al. (2021) | PD 2.4<br>+ Sequest | TMT-16plex | LSC / BLAST CD38+ | 85/522 | 2723 |
| Krull et al. (2024) | DIA-NN (1.8.0)<br>+ Spectronaut 18 | Label-Free | IFNγ Treatment (U-2 OS cells) | 56/57 | 1553 |
| Specht et al. (2021) | MaxQuant (1.6.2.3)<br>+ DART-ID | TMT-16plex | Macrophages / Monocytes | 1073/396 | 3042 |
| Woo et al. (2022) | MaxQuant (1.6.2.10)<br>Andromeda | Label-Free | LPS Treatment (macrophage cells) | 44/48 | 1984 |

### Module Detection Methods

We applied a variety of module detection methods to capture a spectrum of strategies. These included different adaptations of hierarchical clustering (agglomerative nesting, hierarchical and differential hierarchical clustering), ^4,19,20^ weighted gene co-expression network analysis (WGCNA), ^21^ WGCNA-based co-expression (DiffCoEx), ^22^ self-organizing maps (SOM), ^23^ spectral clustering, ^24^ penalized weighted normalized cut (PWNCut) ^25^ and independent component analysis-based clustering (ICAclust). ^26^ Together, these methods cover unsupervised clustering, decomposition-, network- and learning-based techniques, and include both hard and fuzzy clustering analyses (Table 2). Detailed descriptions of all module detection methods provided in the Supporting Information Notes 2.

**Table 2:** Overview of Module Detection Methods. The Clustering column indicates the underlying algorithmic approach. The Year column refers to the original publication or significant adaptation of the method cited in our bibliography. The Imputation Required column specifies whether the algorithm requires a complete quantitative matrix.

| **Method** | **Clustering** | **Year** | **Imputation Required** |
|---|---|---|---|
| Hierarchical | Hierarchical | 2014 | — |
| Differential Hierarchical | Hierarchical | 2025 | — |
| Agglomerative | Hierarchical | 1997 | — |
| WGCNA | Network-based | 2008 | — |
| DiffCoEx | Network-based | 2010 | — |
| SOM | Learning-based | 2018 | ✓ |
| ICAclust | Decomposition | 2017 | ✓ |
| Spectral Clustering | Spectral | 2001 | ✓ |
| PWNCut | Network-based | 2018 | ✓ |

SOM, ICAclust, PWNCut, and spectral clustering require a feature-by-sample quantitative matrix as input, whereas the remaining methods operate on a similarity matrix. For similarity-based methods, similarity was computed as 1 - Pearson or Spearman correlation coefficients. We also performed a comprehensive grid search across method parameters to evaluate the influence of parameter choices on module detection. The minimum module size parameter, applied to all methods except PWNCut, varied from 5 to 50 in increments of 5. For SOM, grid dimensions of (6,6), (7,7), and (8,8) were tested. In WGCNA, both signed and unsigned network constructions were evaluated. For ICAclust, variance thresholds of 0.5, 0.6, 0.7, and 0.8 were examined. In spectral clustering, the number of clusters varied over the same range as the minimum module size. For PWNCut, the number of modules varied from 5 to 50, and the membership threshold was adjusted from 0.35 to 0.5 in increments of 0.05. Table 3 summarizes the tested parameters.

**Table 3:** Parameter Grid Search for Module Detection. The Parameters column lists the specific variables adjusted in module detection, and the Range of Values column defines the discrete settings or step intervals applied.

| **Method** | **Parameters** | **Range of Values** |
|---|---|---|
| Hierarchical | Correlation Type; Module Size | pearson/spearman; 5–50 (step 5) |
| Differential Hierarchical | Correlation Type; Module Size | pearson/spearman; 5–50 (step 5) |
| WGCNA | Correlation Type; Module Size | pearson/spearman; 5–50 (step 5) |
|  | Network Type | (un)signed |
| DiffCoEx | Module Size | 5–50 (step 5) |
| SOM | Module Size; Grid Size | 5–50 (step 5); 6–8 (step 1) |
| ICAclust | Module Size; Variance Threshold | 5–50 (step 5); 0.5–0.8 (step 0.1) |
| Agglomerative | Correlation Type; Module Size | pearson/spearman; 5–50 (step 5) |
| Spectral Clustering | Module Size; Number of Clusters | 5–50 (step 5); 5–50 (step 5) |
| PWNCut | Number of Clusters; Membership Thresh-old | 5–50 (step 5); 0.35–0.5 (step 0.05) |

### Module Set Detection and Randomly Generated Module Sets

For the seven datasets each with two cell types or treatment conditions, four pre-processing strategies, nine module detection methods, and multiple parameter settings, we generated a total of 16,347 module sets out of possible 17,080. Certain combinations of module detection methods and parameter settings failed to yield any modules. For each module, we performed over-representation analyses to identify enriched Gene Ontology (GO) terms and KEGG pathways using the R package `clusterProfiler`^27^ (version 4.18.3), with an adjusted p-value threshold of 0.01. We also generated 200 randomized module sets for each real module set. In random module sets the distribution of annotation (pathway and term) occurrences per protein was preserved. This ensured that proteins in the randomized sets appeared in a comparable number of annotations as in the real module sets. All module sets, along with their associated enrichment results and randomizations, were stored and made accessible for downstream exploration and evaluation.

### Similarity of Module Sets and Interpretations

Each module set was generated from a specific combination of analysis parameters and consisted of multiple protein modules. We quantified the overlap between identified protein module sets using the Jaccard Index (JI). Let S be a module set:

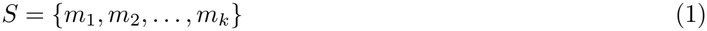

where *m* represents an individual set of proteins (a module) and *k* is the total number of modules in that set. For any two module sets *S_i_* (containing *M* modules) and *S_j_* (containing *N* modules), we computed the *JI* for every possible pair of modules (*m ∈ S_i_, n ∈ S_j_*):

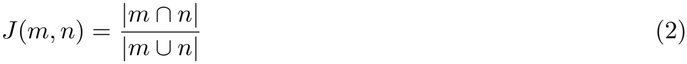

Here, *|m ∩ n|* represents the number of proteins shared between modules, and *|m ∪ n|* represents the total unique proteins across both. This calculation results in an *M ×N* similarity matrix. To determine the overall similarity between the two sets, we employed a best-match strategy. For each module in *S_i_*, we identified its highest *JI* value among all modules in *S_j_*. Conversely, we identified the highest *JI* for each module in *S_j_* relative to *S_i_*. A JI of 1 indicates identical modules between the two module sets, whereas a JI of 0 indicates that a module in one set has no overlapping proteins with any module in the other set. We used the median values of these distributions to assess how different analysis choices resulted in distinct module set proteins. We extended this overlap analysis to biological interpretations. Rather than comparing individual modules, we aggregated all significantly enriched KEGG pathways associated with a complete module set *A*:

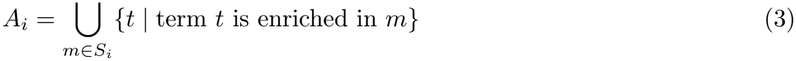

where *t* is a functional annotation term. The annotation Jaccard Index (*JI_an_*) was then calculated between the total sets of unique annotations to measure the overlap of the biological interpretations:

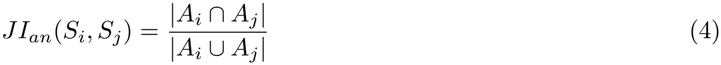

To assess whether module composition predicts biological interpretation, we correlated the median *JI* against *JI_an_* within a dataset. Pearson correlation coefficients were computed per dataset, and trends were visualized using locally estimated scatter plot smoothing (LOESS).

### Biological Homogeneity Index

The BHI was used to quantify the functional coherence of module members. We adapted the BHI function from the clValid package ^28^ (version 0.7) to support overlapping module structures. The BHI for a module set *S* with *k* modules is calculated as:

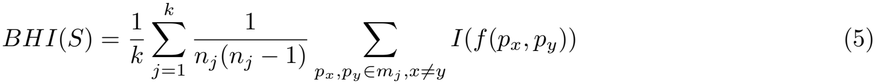

where *n_j_* is the number of proteins in module *m_j_*. *p_x_* and *p_y_* are a pair of distinct proteins within that module. *I*(*f* (*p_x_, p_y_*)) is an indicator function that equals 1 if proteins *p_x_* and *p_y_* share at least one common annotation, and 0 otherwise. The term 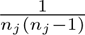 normalizes the score by the number of possible pairs in the module. We calculated BHI against KEGG pathways and GO terms (Cellular Component, Molecular Function, and Biological Process). To reduce the influence of broad functional categories, pathways and GO terms associated with more than 200 proteins were excluded.

### Ranking and Evaluation of Module Sets

We used the BHI and z-scores to rank generated module sets. To evaluate the statistical significance of the biological coherence, we calculated empirical p-values:

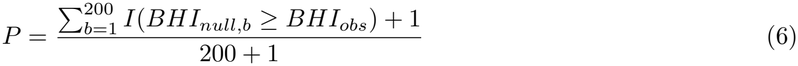

where *I*(*BHI_null,b_ ≥ BHI_obs_*) is an indicator function that counts how many times a randomized set achieved a higher BHI than our observed result (*BHI_obs_*). We applied the Benjamini-Hochberg method to adjust these p-values for multiple testing across all module sets.

Then, we only retained module sets with an adjusted p-value *<* 0.05. For the remaining module sets, we calculated z-scores, obtained by standardizing each observed BHI against its matched randomized distribution.

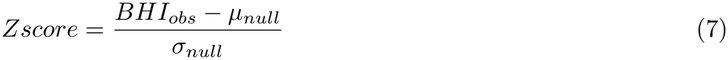

where *µ_null_* and *σ_null_* are the mean and standard deviation of the BHIs from the randomized sets, respectively. The normality of the resulting score distributions was assessed using the Shapiro-Wilk test (*α* = 0.0001). Outliers (values lying beyond 1.5× the interquartile range from the third quartile) were then excluded.

### Module Interpretations Across GO Releases

We performed the over-representation analysis of a best-ranked module set of Leduc et al. (2022) melanoma cells against 78 archived GO releases between January 2017 and April 2024. We evaluated the robustness of interpretations made for a module over time. For each release, release-specific protein-term annotations were used with the same `clusterProfiler` settings: adjusted p-value threshold of 0.01, the protein groups quantified in each dataset as background, and restricted to Biological Process terms. Considering the terms of a module that were significant in the last release, we tracked the adjusted p-values and evidence codes across previous releases. Evidence codes were grouped into nine classes following the GO Consortium classification: direct experimental (EXP, IDA, IPI, IMP, IGI, IEP), high-throughput (HTP, HDA, HMP, HGI, HEP), phylogenetic (IBA, IBD, IKR, IRD), computational (ISS, ISO, ISA, ISM, IGC, RCA), traceable author statement (TAS), non-traceable author statement (NAS), inferred by curator (IC), inferred from electronic annotation (IEA), and no biological data (ND). For a given module, term and release, we computed the proportion of evidence groups linking module proteins to that term.

### Network Proximity of Module Proteins

Module proteins were mapped onto two human protein-protein interaction networks: the BioPlex 3.0 HEK293T network ^29^ and STRING v12.0, ^30^ restricted to high-confidence interactions (combined score *≥* 700). Both networks were analyzed as undirected graphs with the `igraph` package^31^ (version 2.3.4). For each module, we computed the mean shortest path length between all pairs of proteins in the module, excluding pairs in disconnected components. To build a null distribution, we generated 200 random protein sets per module by replacing each module protein with a randomly selected protein of identical degree in the network. We computed their mean shortest path in the same way. Empirical p-values were calculated as:

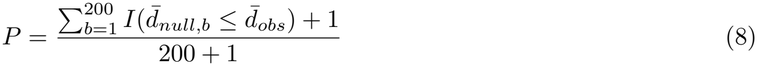

where 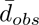 and 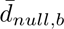 are the mean shortest path lengths of the module and of the *b*-th random set, respectively, and *I* is an indicator function. Modules with *P ≤* 0.05 were considered significantly closer in the network than expected by chance.

## Results and Discussion

### Overlap of Module Proteins and Interpretations

Protein module detection in SCP depends on a sequence of analysis decisions each of which may alter both the composition of the detected modules and their biological interpretations. The similarity of module sets was quantified using the Jaccard Indices (JI) for pairwise comparisons of modules in module sets. The overlap of module proteins resulted in a distribution of JI and we used the median of the distributions for assessment. For the overlap of interpretations, we didn’t consider modules individually but we considered interpretations made for all the modules in a module set. A low JI suggests high divergence between sets, while a high value indicates similar module proteins or interpretations. We assessed three sources of inconsistency: (i) pre-processing strategies, (ii) module detection methods, and (iii) parameter settings.

(i) Impact of pre-processing: To evaluate the impact of data pre-processing on module sets, we compared module sets generated using the same module detection method and parameter settings but applied to different pre-processed versions of the same dataset. Across seven datasets and cell types, the median JI ranged between 0.03 and 0.10, indicating a low degree of similarity (Figure 2A, red). While some divergence is expected, as different pre-processing pipelines result in different sets of proteins due to different filtering procedures, the impact on downstream biological interpretations remains pronounced. Median JI values for biological interpretations (enriched KEGG pathways) varied between 0.06 and 0.27 (Figure 2B, red). These low similarity values show that different pre-processing pipelines lead to vastly different biological conclusions from the same dataset.

(ii) Impact of module detection methods: We next evaluated how the choice of module detection method influences module composition by comparing module sets generated from the same pre-processed data but across all module detection methods. This comparison revealed substantial sensitivity to the module detection method, with median JI values for protein overlap falling between 0.05 and 0.10 (Figure 2A, green). The similarity of biological interpretations also remained low, with medians ranging from 0.12 to 0.28 (Figure 2B, green). This shows that the choice of module detection method contributes to inconsistencies similar to pre-processing choices.

(iii) Impact of parameter settings: Finally, we examined the similarity of module sets with regard to parameter tuning within the same module detection method and pre-processing. We compared module sets generated from the same pre-processed data using the same module detection methods but across a range of parameter settings. Parameters resulted in higher consistency than changes in pre-processing or module detection method choice, with median JI values for protein membership between 0.12 and 0.22 (Figure 2A, blue). Interpretation overlap was also higher, with medians between 0.22 and 0.41 (Figure 2B, blue). We also observed that similarity was inversely proportional to the magnitude of parameter change; for instance, small changes in minimum module size from 10 to 15 produced nearly identical biological interpretations (high Jaccard Index).

**Figure 2:**
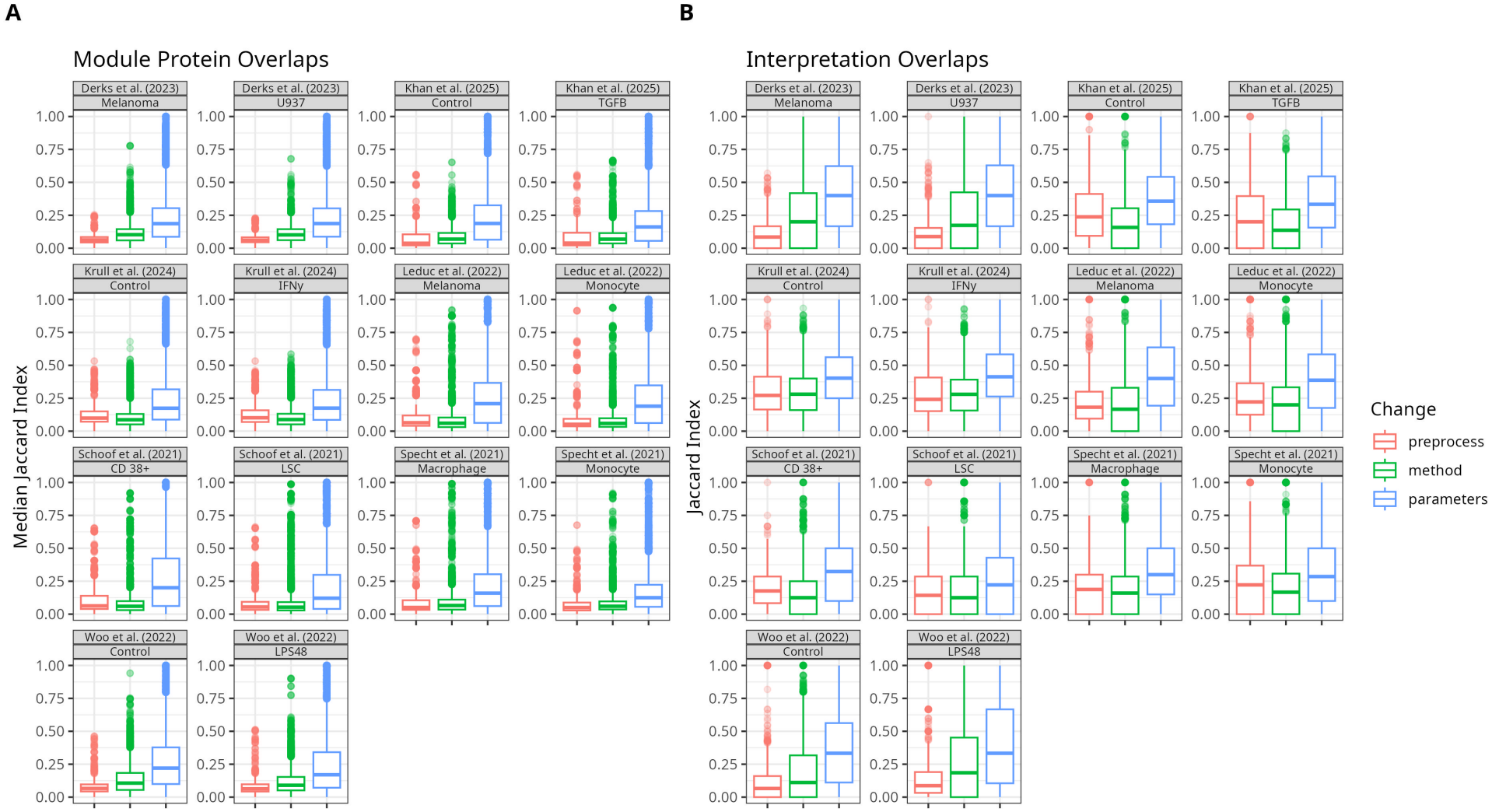
Impact of analysis choices on protein modules and biological interpretations. (A) Module Protein Overlaps. Boxplots illustrate the distribution of median Jaccard Index (JI) values for protein membership overlap across seven SCP datasets and cell-types/treatments. Comparisons are grouped by three sources of inconsistency: (i) pre-process, comparing different pre-processing strategies while holding methods and parameters constant (red); (ii) method, comparing different module detection methods applied to the same pre-processed data (green); and (iii) parameters, comparing different parameter settings within the same method and pre-processing strategy (blue). (B) Interpretation Overlaps. Boxplots show the JI for enriched KEGG pathways resulting from the same three sources of inconsistency. Unlike panel (A), which evaluates individual modules, these values represent the similarity between the total set of enriched KEGG terms for each module set.

These comparisons reveal a cascading effect of analysis choices: earlier decisions in the workflow, specifically pre-processing, lead the most profound influence on the outcomes, while the choice of module detection method and parameter tuning cause less, yet still substantial, differences in protein modules and their interpretations. We also investigated the relationship between the overlap of module proteins and the overlap of resulting biological interpretations. We found a positive correlation across datasets (Supporting Information Figure 2). While a correlation is expected, as similar protein modules should yield similar enrichment results, moderate shifts in protein membership can sometimes lead to disproportionately large changes in interpretations.

### Assessing Functional Coherence of Module Sets

Given the high inconsistency introduced by the analysis choices described above, we evaluated the biological coherence of the identified module sets. Since the ground truth for protein modules is unknown, we assume that biologically coherent modules should consist of proteins participating in the same cellular processes. Therefore, we ranked the module sets by BHI values to identify which analysis choices output module sets that best match existing annotated protein groups in GO and KEGG. To account for differences in number of modules, module sizes and for randomness across module sets, we standardized each BHI against its matched randomized distribution as a z-score, yielding a more robust ranking of the module sets (Supporting Information Figures 3.1–3.28).

### Performance of Pre-processing Strategies

Compared to the original publication pipelines, scplainer and omicsGMF consistently yielded higher BHI values and *Z*-scores (Figure 3). For KEGG pathways, scplainer and omicsGMF were the top performers in 11 of 14 conditions based on BHI values and 12 out of 14 based on *Z*-scores (Figure 3A). Module sets produced from original pre-processing and uncorrected data were better in 3 out of 14 conditions based on BHI. A similar trend was observed for GO Cellular Component annotations (Figure 3B), GO Molecular Function annotations (Figure 3C), and GO Biological Process (Figure 3D). Overall, batch correction methods (scplainer and omicsGMF) that are developed to address the unique technical challenges of SCP datasets produced the most biologically coherent module sets by reducing technical variability and enhancing correlations between biologically related protein groups. The occasional better performance of uncorrected data was observed only for BHI scores. This suggests that standardizing BHI values against matched randomized module sets possibly reduces the influence of randomness and provides a more robust assessment of biological coherence.

**Figure 3:**
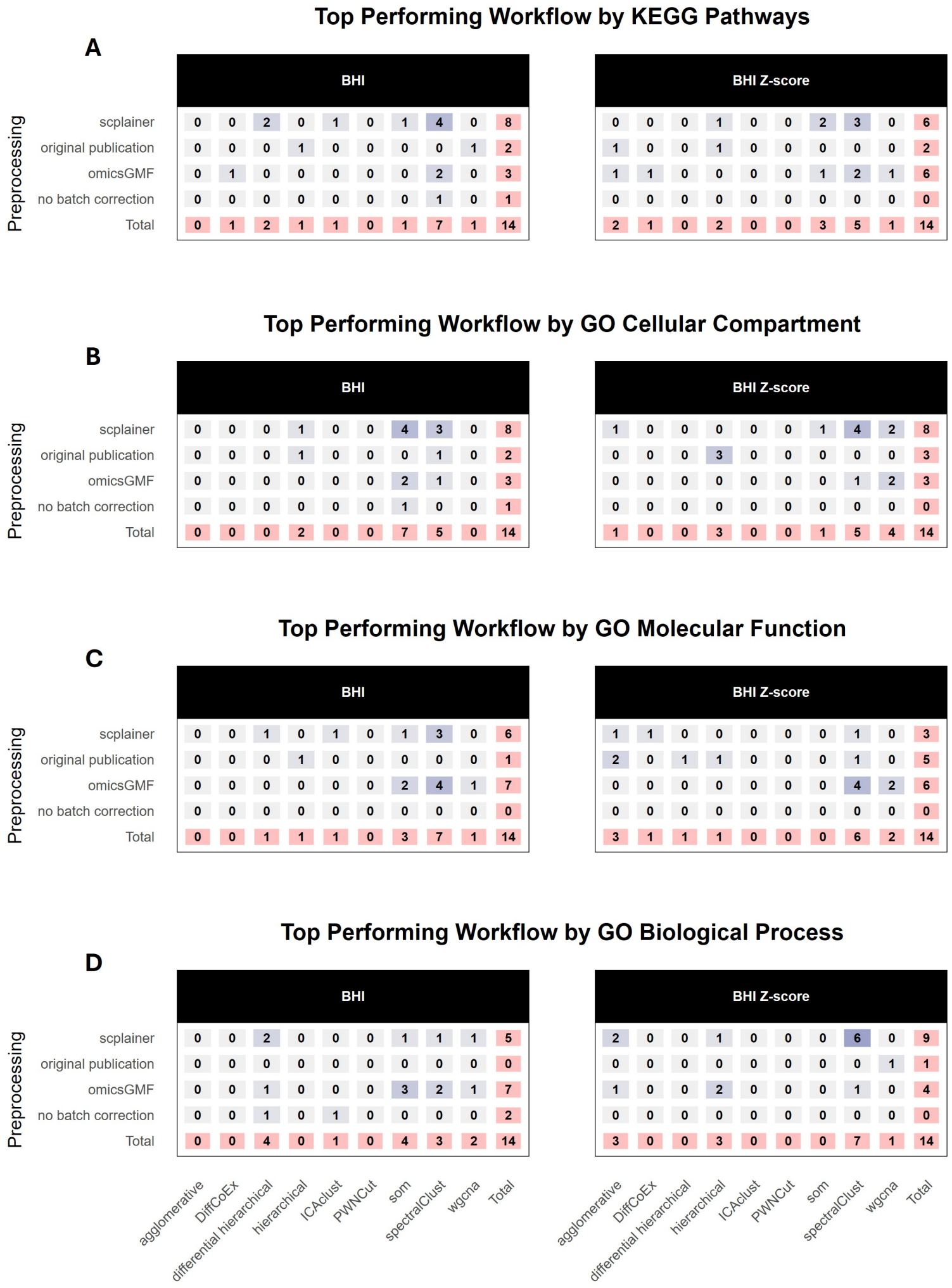
Frequency of top-performing workflows across annotations. Heatmaps display the number of times specific combinations of pre-processing strategies and module detection methods achieved the highest performance score across 14 experimental conditions (7 datasets, each with 2 cell-types/treatments). The analysis is presented for four annotation categories: Top Performing Workflow by KEGG (A), GO Cellular Component (B), GO Molecular Function (C) and GO Biological Process (D). Within each category, results are partitioned by evaluation metric: BHI (left) and BHI z-score (right). Rows denote the pre-processing strategies (scplainer, original publication, omicsGMF, and no batch correction), and columns represent the nine module detection algorithms. Numerical values within the grid indicate the count of datasets/cell types where a specific combination was the top performer. Marginal “Total” columns and rows provide the aggregate counts of top performance for each pre-processing strategy and module detection method, respectively.

### Performance of Module Detection Methods

Our analysis identified spectral clustering and self-organizing maps (SOM) as the best-performing module detection methods across the majority of tested conditions (Figure 3). However, performance was highly dependent on the annotation category, evaluation metric, and datasets. For instance, spectral clustering frequently achieved the highest z-scores in KEGG annotations, whereas SOM remained highly competitive for GO Cellular Component annotations, yielding high BHI values. In contrast, methods such as DiffCoEx and PWNCut consistently produced the lowest-performing module sets across the evaluated conditions. One possible explanation is that spectral clustering operates on a similarity-derived affinity matrix rather than directly on pairwise correlations. Similarly, SOM projects high-dimensional data onto a low-dimensional grid while preserving topological relationships. In both approaches, clustering is driven by this transformed representation rather than direct correlation structure, which may contribute to their robustness in sparse SCP data. Methods that rely more directly on pairwise correlation structure, such as DiffCoEx and PWNCut, may be more susceptible to data sparsity and technical variability.

### Shared Biological Themes in Top Module Sets

To identify the pipelines that produce the most biologically coherent module sets, namely scplainer or omicsGMF pre-processing combined with spectral clustering or SOM module detection, we next sought to characterize the biological themes captured by these approaches (Supporting Information Figures 4.1–4.56). We considered an annotation term shared if it was enriched in the best module sets of the majority of datasets and conditions (at least eight of fourteen), and specific otherwise.

Shared enrichments of best module sets across datasets were dominated by housekeeping cellular processes (Figure 4A). The Ribosome term was the most frequently observed annotation, appearing among the top enriched terms in the majority of best module sets across datasets, reflecting the central role of ribosomal protein complexes as a tightly co-regulated module across all cell types. Proteostasis-related annotations were similarly common, including protein refolding, chaperone cofactor-dependent protein folding, and the proteasome core complex, indicating that protein quality control machinery forms a coherent and recurrent module independent of the specific dataset or cell type. Energy metabolism terms were also broadly shared, including proton-transporting ATP synthase complex and activity, proton channel activity, Carbon metabolism, and Biosynthesis of amino acids, consistent with the tight co-regulation of oxidative phosphorylation and central metabolic machinery. Together, these shared annotations suggest that the most biologically coherent module sets contain conserved core of housekeeping modules related to translation, proteostasis, and energy metabolism.

**Figure 4:**
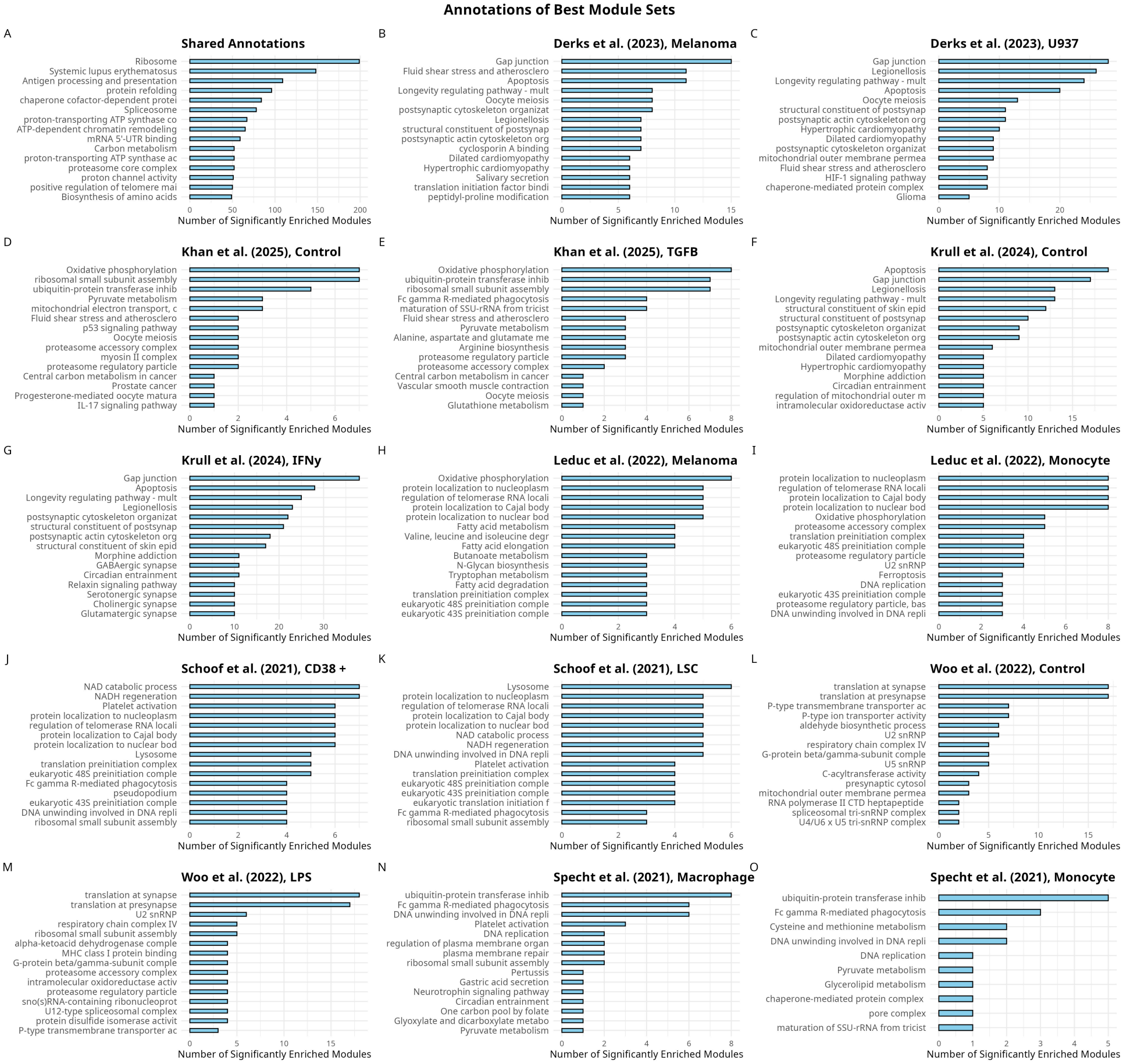
Shared and specific biological annotations of the best performing module sets. Bar plots show the number of modules significantly enriched in KEGG pathways and GO terms among the top-ranked module sets for each dataset. (A) shows shared annotations that were enriched across the best module sets in the majority of conditions. (B-O) show specific annotations observed otherwise.

### Specific Biological Themes in Top Module Sets

Dataset and cell-type/treatment specific best module set annotations reflected the distinct biological contexts (Figure 4B–O). In the best module sets of Schoof et al. (2021) CD38+ cells, NAD catabolic process and NADH regeneration are top enriched terms. Indeed, CD38 is a major NAD+ consuming ecto-enzyme on the cell surface. ^32^ In the best module sets of Krull et al. (2024) IFN*γ* treated cells, gap junction, apoptosis, the longevity regulating pathway, and Legionellosis were the most prominent annotations. IFN*γ* is a cytokine that restricts intracellular pathogens like Legionella. ^33^ In the best module sets of Specht et al. (2021) macrophage and monocyte cells, Fc gamma R-mediated phagocytosis is near the top, which is the receptor-defined function of the monocyte/macrophage lineage. ^34^ The best module sets thus represent both housekeeping processes (translation, proteostasis, energy metabolism) and dataset-specific biological themes (e.g., NAD catabolic process, legionellosis mechanism, Fc gamma R-mediated phagocytosis), capturing both global and context-dependent cellular organizations. Notably, the original publications mostly reported the expected housekeeping modules, particularly ribosome-related ones, whereas the more context-specific annotations identified here were mostly not mentioned.

Comparing equivalent cell-types across independent datasets showed little agreement in module interpretations. For melanoma cells, the modules from Derks et al. (2023) and Leduc et al. (2022) gave barely overlapped interpretations. The monocytic samples diverged in the same way. Derks et al. (2023) U937 cells closely resembled the Derks et al. (2023) melanoma profile, Leduc et al. (2022) monocytes resembled the Leduc et al. (2022) melanoma profile. Interpretations therefore grouped by study rather than by cell type. This might suggest that dataset-specific factors such as acquisition strategy, proteome depth, and sample preparation shape the recovered module sets more than the underlying biology does.

### Individual Module Interpretations

We repeated the over-representation analysis of the best-ranked module sets against 78 GO releases, and traced the evidence codes supporting each module-term association. We illustrate this analysis with the best module set obtained for Leduc et al. (2022) melanoma cells (best-ranked by GO Biological Process z-score), pre-processed with scplainer and 7 modules detected by spectral clustering. In the most recent release, 34 module-term associations were significant across six of the 7 modules (Figure 5A).

**Figure 5:**
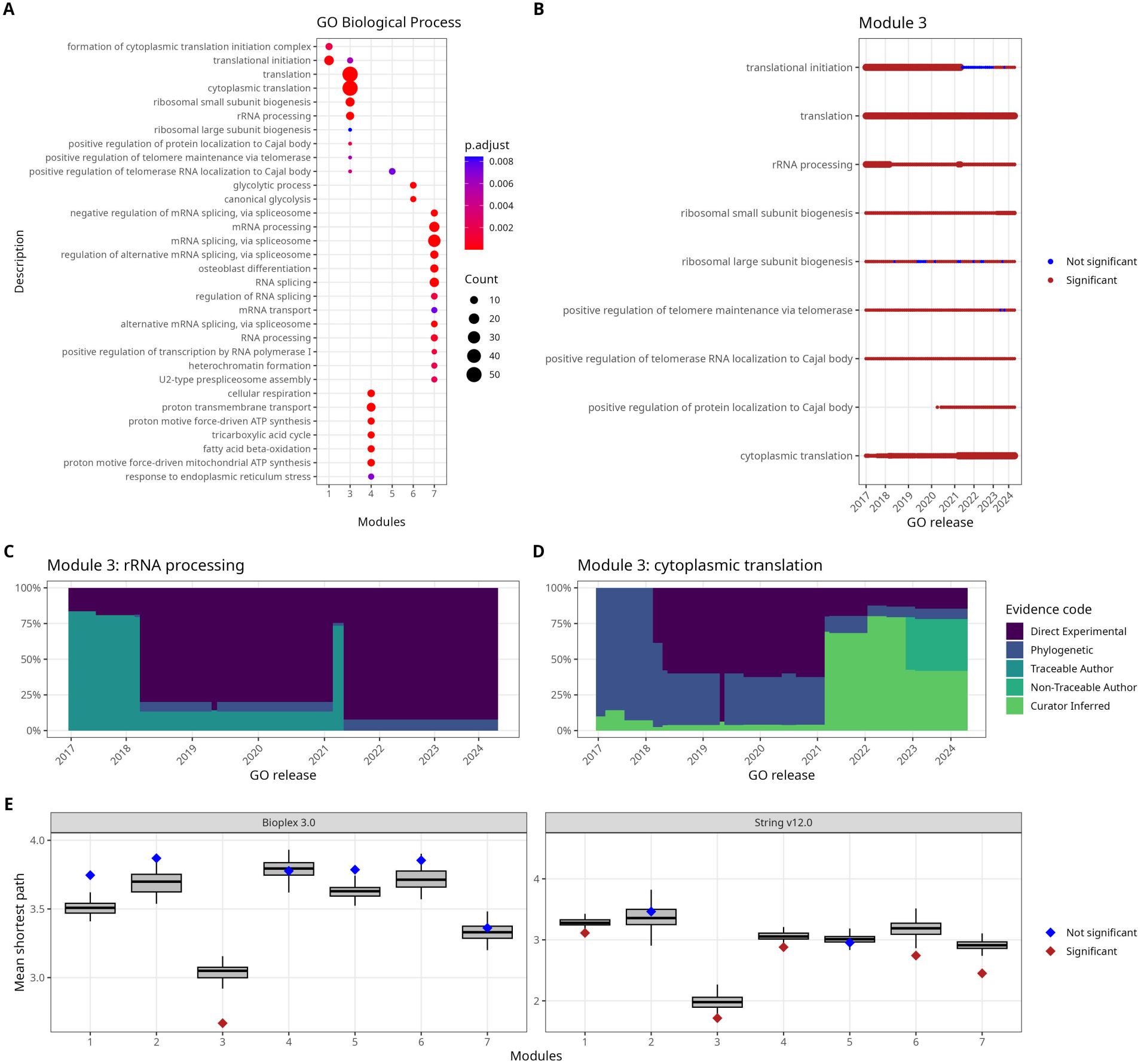
Robustness of module interpretations across GO releases and interaction networks, illustrated with the best module set of Leduc et al. (2022) melanoma cells (scplainer pre-processing, spectral clustering). (A) All GO Biological Process terms significantly enriched (adjusted p-value *≤* 0.01) in each module in the last GO release in 2024. Dot size indicates the number of module proteins annotated to the term and color the adjusted p-value. (B) Enrichment of module 3 terms across 78 GO releases (2017-2024). Dot size is proportional to *−* log_10_(adjusted p-value); red and blue indicate significant (adjusted p-value *≤* 0.01) and non-significant enrichment, respectively. (C, D) Evidence codes supporting the annotation of module 3 proteins to rRNA processing (C) and cytoplasmic translation (D) across GO releases, shown as proportions of evidence codes. (E) Network proximity of module proteins in BioPlex 3.0 and STRING v12.0 (high-confidence interactions, combined score *≥* 700). Boxplots show the mean shortest path between members of 200 degree-matched random protein sets; diamonds show the observed value for each module, colored by significance (empirical p-value *≤* 0.05).

Enrichment significance of some annotations were not stable across releases. For module 3, cytoplasmic translation was significantly enriched in every release and its significance increase markedly from 2021 onwards (Figure 5B). On the other hand, the significance of rRNA processing decreased from 2018 (Figure 5B). We further examined the evidence codes of these 2 annotations across releases (Figure 5C-D). The increase in the significance of cytoplasmic translation coincided with a shift towards curator-inferred and non-traceable author statement annotations (Figure 5D). The significance of rRNA processing decreased when traceable author statements were largely removed; then, its annotations were predominantly supported by direct experimental evidence (Figure 5C).

As an orthogonal validation independent of functional annotations, we mapped module proteins onto two protein-protein interaction networks, BioPlex 3.0 and STRING v12.0, the latter restricted to high-confidence interactions. We then compared the mean shortest path between module members with that of 200 degree-matched random protein sets (Figure 5E). Module 3 was the only module whose members were significantly closer than expected by chance in both networks (empirical *p* = 0.05). Modules 1, 4, 6 and 7 were significant in STRING only, and modules 2 and 5 in neither network. The smaller number of significant modules in BioPlex likely reflects its narrower scope, as it is based on physical interactions identified by direct experiments. In contrast, the STRING combined score integrates multiple channels. Taken together, the evidence behind the annotations and proximity in interaction networks, and combining such strategies can help to make more elaborate and robust interpretations from those that depend on a single annotation release.

### Module Detection Favors Well-Quantified Proteins

Correlation-based module detection depends on sufficiently complete quantitative measurements: proteins with sparse quantification are either removed during pre-processing or yield non-significant correlations, and are therefore rarely assigned to a module. Consistent with this, in 11 of the 14 conditions, proteins assigned to the best-performing module sets had more overlapping observations than unassigned proteins (Figure 6). The exceptions were both conditions of Derks et al. (2023) and the control cells of Krull et al. (2024), which have among the fewest cells of all datasets, around 50 per cell condition (Table 1). The detected modules are thus mostly enriched for well-quantified proteins, meaning that any biological interpretation drawn from them reflects the more completely measured fraction of the proteome rather than its full complement. This bias is also apparent in the ribosomal and energy metabolism protein clusters, which are common findings in SCP studies ^2,4,5^ and likely reflect their favorable detection rates.

**Figure 6:**
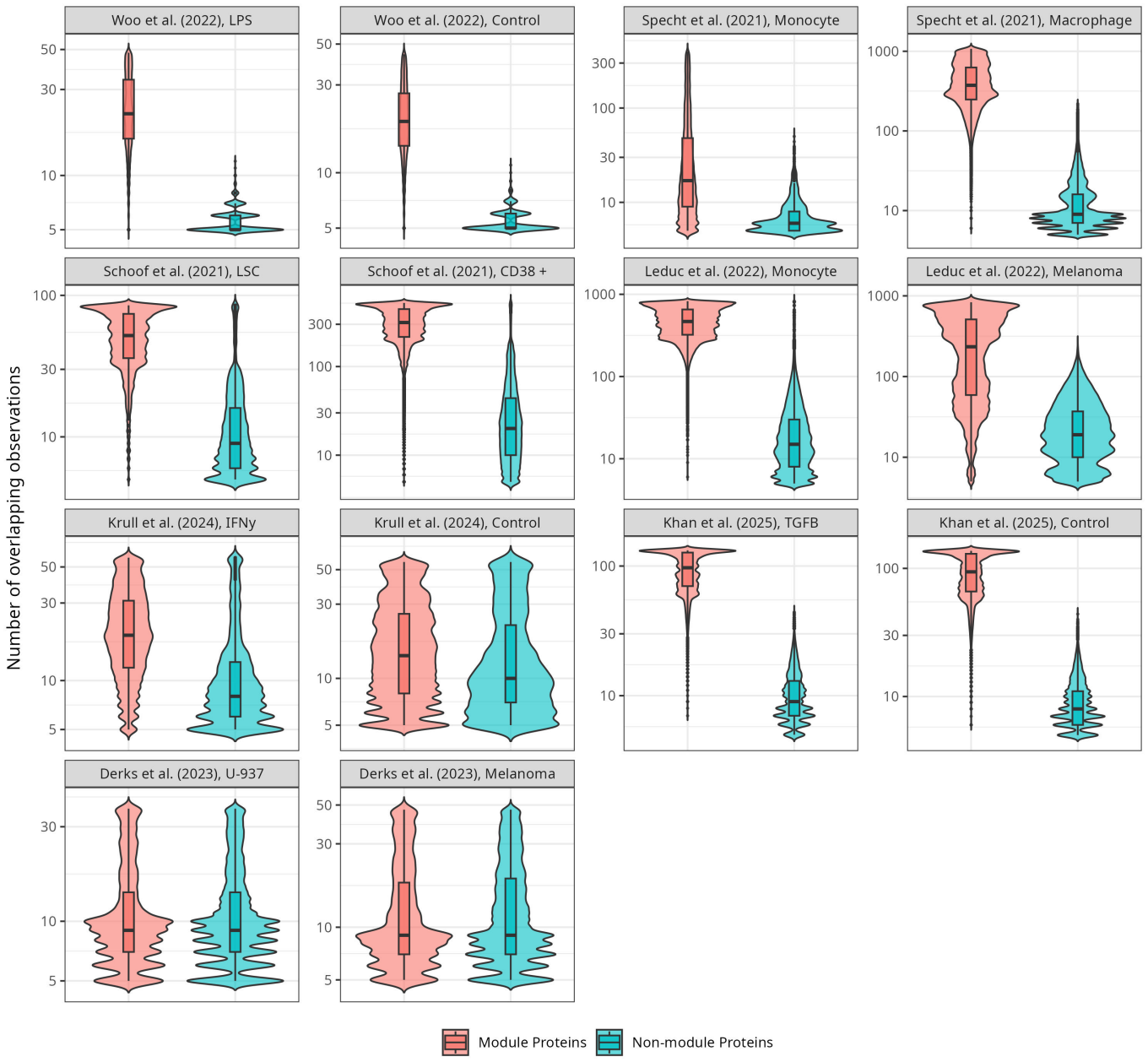
Missingness of module versus non-module proteins in the best-performing module sets. Red violin plots show the distribution of overlapping observations between pairwise proteins assigned to modules (Module Proteins, red) in the best-performing module set of each dataset and cell-type/treatment. Blue violin plots show the distribution of overlapping observations between pairwise proteins not assigned to any module (Non-module Proteins, blue) for the corresponding dataset and cell-type/treatment.

Beyond this bias towards well-quantified proteins, module detection in SCP faces another major challenge: pairwise protein correlations can be confounded by batch effects. Correlation observed within individual batches may differ from, or even reverse, those observed after the batches are combined. As a result, batch-driven correlations can give rise to modules that reflect technical rather than biological relationships (Supporting Information Notes 3). Conversely, batch effects can mask genuine biological relationships, so that protein pairs that are positively correlated within each batch appear uncorrelated or even negatively correlated across batches. Correcting batch effects is therefore essential before module detection. However, there is no single way of correcting batch effects, different correction methods change pairwise correlations in different ways and, as shown in this article, produce distinct module sets and biological interpretations for the same dataset. The choice of batch correction strategy should be treated as a major decision rather than a routine pre-processing step. Based on our results, we recommend SCP-specific methods such as scplainer and omicsGMF, which consistently outperformed common practices across datasets.

### Recommendations for Robust Module Detection in SCP

These findings translate into several practical recommendations. Pre-processing is the dominant source of inconsistency. SCP-specific approaches that account for missingness directly, such as scplainer and omicsGMF, are preferable to the common practice of imputing missing values and subsequently correcting batch effects on the imputed data. Among detection methods, spectral clustering and self-organizing maps provide reasonable defaults. Because parameter settings also introduce variation, conclusions should not rest on a single configuration; reporting the stability of modules across a range of settings offers more robust conclusions than any individual result. Module sets should be evaluated by module permutations and against a randomized null. The recurring housekeeping modules identified here, most consistently ribosomal, proteostasis, and energy-metabolism complexes, offer a convenient positive control in this regard because these tightly co-regulated complexes are expected in essentially any cell type, a workflow that fails to recover them is unlikely to resolve more subtle, context-specific biology, and their detection provides a sanity check on a given pipeline. More broadly, because no single workflow was optimal across all datasets, we advocate treating module detection as a multi-pipeline exercise and reporting how biological conclusions depend on analysis choices, together with the enrichment background and randomizations for full reproducibility.

### Limitations of the BHI and Future Directions

While the BHI provides a useful quantitative measure of biological coherence, it is a global metric that evaluates the overall quality of a complete module set rather than individual modules. Because it calculates a mean score across all *k* modules in a set, modules representing novel or understudied biology may receive low scores despite being biologically insightful, and high-quality modules with strong biological signals can be averaged out if a detection method simultaneously produces many noisy or unannotated modules. Conversely, a method that produces only a small number of modules composed entirely of well-characterized housekeeping proteins can achieve a near-perfect BHI while offering very limited potential for biological discovery. Restricting BHI calculations to pathways and terms with fewer than 200 annotated proteins, and applying the *Z*-score transformation against randomized module sets, mitigated this limitation to some extent, but the resulting metric still lacks the resolution required for reliable validation of individual modules.

A further limitation stems from the annotation resources themselves. SCP data could capture dynamic, context-specific protein associations that may not be represented in current KEGG and GO annotations, which are largely derived from bulk-level or transcriptomic experiments. In the absence of a gold standard set of protein modules for single-cell data, it remains difficult to determine whether a module that fails functional enrichment represents a false positive or a genuine, single-cell-specific biological association. Addressing this gap, for instance through the development of SCP-specific module annotation resources or orthogonal validation approaches, represents an important direction for future works.

## Conclusion

Protein module detection in single-cell proteomics is highly sensitive to analysis choices. Across seven public SCP datasets and 16,347 module sets, pre-processing, module detection method, and parameter settings each altered module composition and, consequently, the biological conclusions drawn from the same data, with pre-processing exerting the strongest influence. We scored each module set by how often proteins within the same module share KEGG and GO annotations, both directly and relative to size-matched randomized module sets. By these measures, scplainer or omicsGMF batch correction, combined with spectral clustering or self-organizing maps, yielded the most biologically coherent module sets. These module sets recovered conserved housekeeping modules related to translation, proteostasis, and energy metabolism, alongside dataset-specific themes. However, modules were biased toward well-quantified proteins, interpretations grouped more by study than by cell type, and support for individual modules varied across GO releases and interaction networks. We recommend applying SCP-specific batch correction before module detection, assessing module robustness across methods and parameter settings, benchmarking against randomized module sets, and reporting the enrichment background and annotation version used. All module sets, enrichment results, and randomizations are available in the R package scpCor.

## Supporting Information

The following supporting information are available free of charge.

- Supporting figures: PCA under different pre-processing strategies.
- Supporting figures: Module membership vs. annotation overlap.
- Supporting figures: BHI benchmark of module sets.
- Supporting figures: Enrichment of best-ranked module sets.
- Supporting notes: Data retrieval and pre-processing.
- Supporting notes: Module detection methods.
- Supporting notes: Batch effects and protein correlations.

## Acknowledgements

The authors thank Dr Christophe Vanderaa for technical advise on data processing.

## Data and Code Availability

All data used and produced as part of this work is available on Zenodo (https://zenodo.org/records/25014154). ^35^ All the code needed to reproduce the results presented are available on GitHub (https://github.com/UCLouvain-CBIO/scpCor).

