## Supplementary material for "Protein Module Detection Analysis in Single-Cell Proteomics": Supplemenatry material

Corresponding author: laurent.gatto@uclouvain.be

#### Table of Contents

- **Supplementary Figures** **5**
  - PCA under different pre-processing strategies 5
    - Supplementary Figure 1.1: Leduc et al. (2022) 5
    - Supplementary Figure 1.2: Derks et al. (2023) 6
    - Supplementary Figure 1.3: Specht et al. (2021) 7
    - Supplementary Figure 1.4: Woo et al. (2022) 8
    - Supplementary Figure 1.5: Schoof et al. (2021) 9
    - Supplementary Figure 1.6: Khan et al. (2025) 10
    - Supplementary Figure 1.7: Krull et al. (2024) 11
  - Supplementary Figure 2: Module membership vs. annotation overlap 12
  - BHI benchmark of module sets 13
    - Supplementary Figure 3.1: GO Cellular Compartment, Woo et al. (2022) 13
    - Supplementary Figure 3.2: GO Cellular Compartment, Krull et al. (2024) 13
    - Supplementary Figure 3.3: GO Cellular Compartment, Specht et al. (2021) 14
    - Supplementary Figure 3.4: GO Cellular Compartment, Schoof et al. (2021) 14
    - Supplementary Figure 3.5: GO Cellular Compartment, Leduc et al. (2022) 15
    - Supplementary Figure 3.6: GO Cellular Compartment, Khan et al. (2025) 15
    - Supplementary Figure 3.7: GO Cellular Compartment, Derks et al. (2023) 16
    - Supplementary Figure 3.8: GO Molecular Function, Woo et al. (2022) 16
    - Supplementary Figure 3.9: GO Molecular Function, Krull et al. (2024) 17
    - Supplementary Figure 3.10: GO Molecular Function, Specht et al. (2021) 17
    - Supplementary Figure 3.11: GO Molecular Function, Schoof et al. (2021) 18
    - Supplementary Figure 3.12: GO Molecular Function, Leduc et al. (2022) 18
    - Supplementary Figure 3.13: GO Molecular Function, Khan et al. (2025) 19

### Supplementary Figures

#### PCA under different pre-processing strategies

##### Supplementary Figure 1.1: Leduc et al. (2022)

(a)

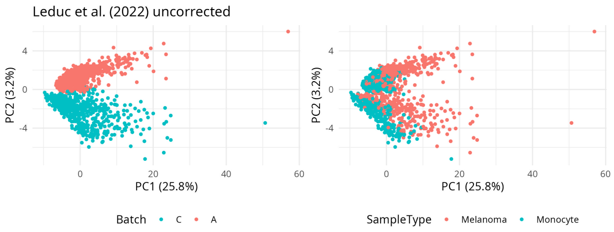

(b)

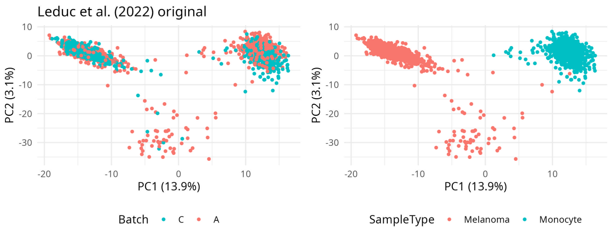

(c)

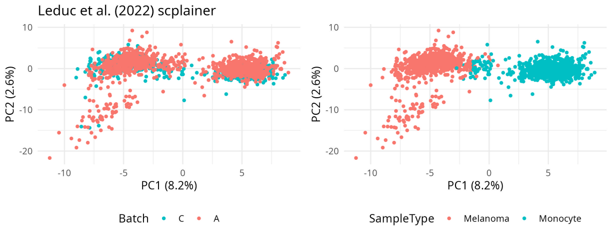

(d)

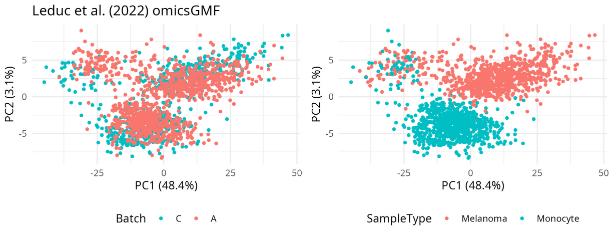

Supplementary Figure 1.1. Principal component analysis of Leduc et al. (2022) dataset under different pre-processing strategies. Principal component analysis (PCA) plots illustrating sample distributions under four conditions: (a) uncorrected data, (b) original data as reported by Leduc et al. (2022), (c) data processed using scplainer, and (d) data processed using omicsGMF. In each panel, the left plot shows samples colored by technical batch, while the right plot shows samples colored by sample type. Axes represent the first two principal components (PC1 and PC2), with the percentage of explained variance indicated in parentheses.

### Supplementary Figure 1.2: Derks et al. (2023)

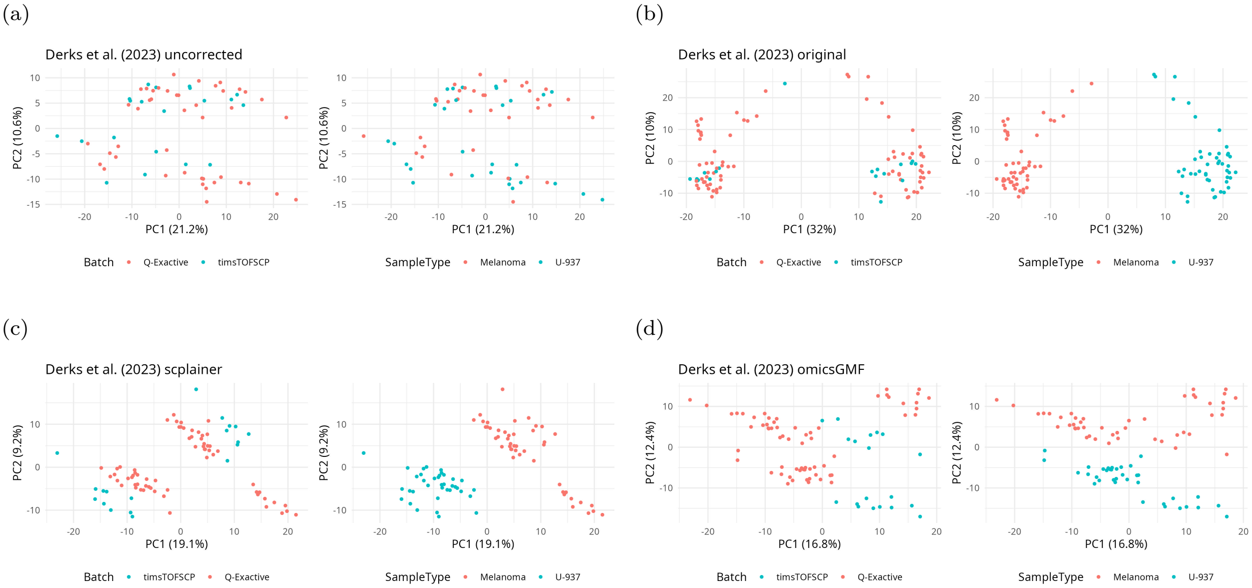

Supplementary Figure 1.2. Principal component analysis of Derks et al. (2023) dataset under different preprocessing strategies. Principal component analysis (PCA) plots illustrating sample distributions under four conditions: (a) uncorrected data, (b) original data as reported by Derks et al. (2023), (c) data processed using scplainer, and (d) data processed using omicsGMF. In each panel, the left plot shows samples colored by technical batch, while the right plot shows samples colored by sample type. Axes represent the first two principal components (PC1 and PC2), with the percentage of explained variance indicated in parentheses.

### Supplementary Figure 1.3: Specht et al. (2021)

(a)

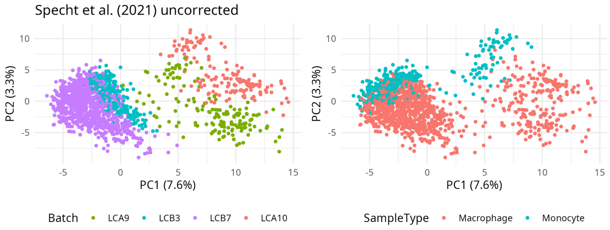

(b)

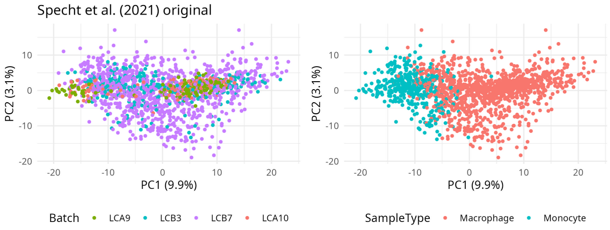

(c)

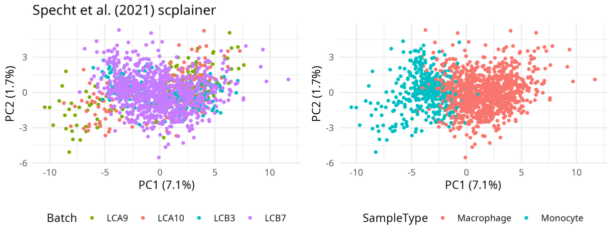

(d)

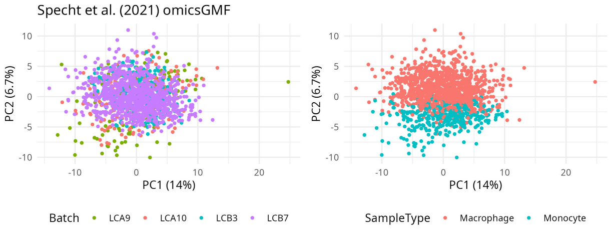

Supplementary Figure 1.3. Principal component analysis of Specht et al. (2021) dataset under different preprocessing strategies. Principal component analysis (PCA) plots illustrating sample distributions under four conditions: (a) uncorrected data, (b) original data as reported by Specht et al. (2021), (c) data processed using scplainer, and (d) data processed using omicsGMF. In each panel, the left plot shows samples colored by technical batch, while the right plot shows samples colored by sample type. Axes represent the first two principal components (PC1 and PC2), with the percentage of explained variance indicated in parentheses.

### Supplementary Figure 1.4: Woo et al. (2022)

(a)

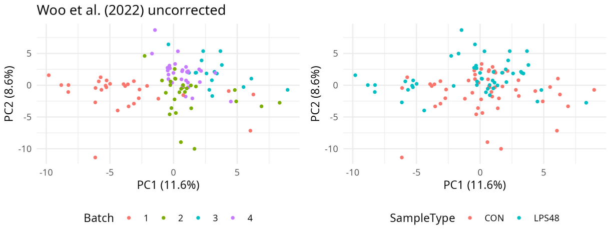

(b)

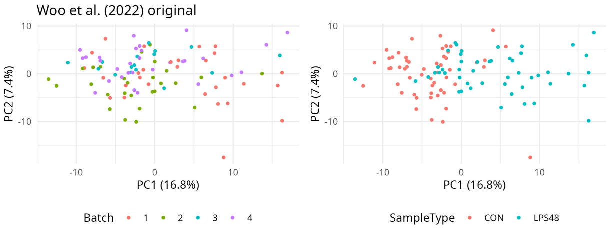

(c)

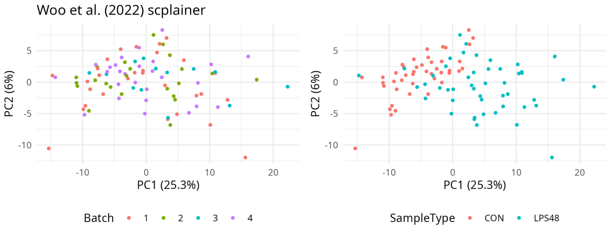

(d)

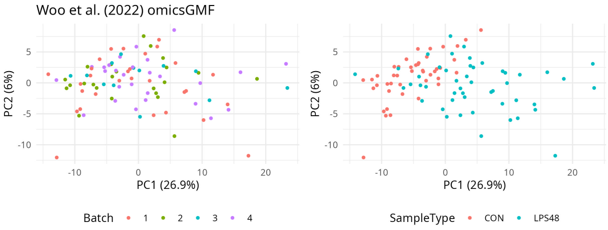

Supplementary Figure 1.4. Principal component analysis of Woo et al. (2022) dataset under different preprocessing strategies. Principal component analysis (PCA) plots illustrating sample distributions under four conditions: (a) uncorrected data, (b) original data as reported by Woo et al. (2022), (c) data processed using scplainer, and (d) data processed using omicsGMF. In each panel, the left plot shows samples colored by technical batch, while the right plot shows samples colored by sample type. Axes represent the first two principal components (PC1 and PC2), with the percentage of explained variance indicated in parentheses.

### Supplementary Figure 1.5: Schoof et al. (2021)

(a)

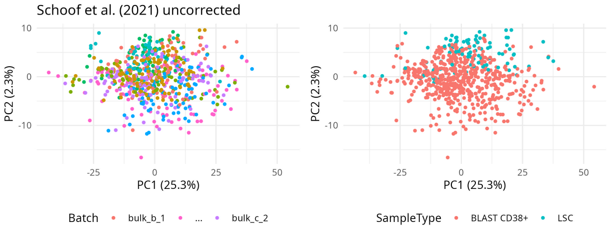

(b)

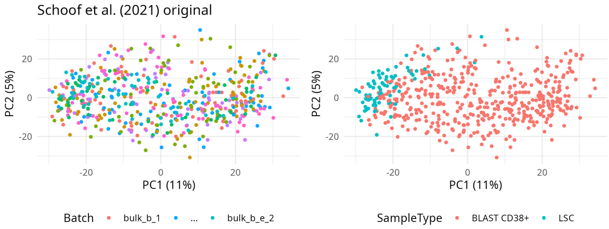

(c)

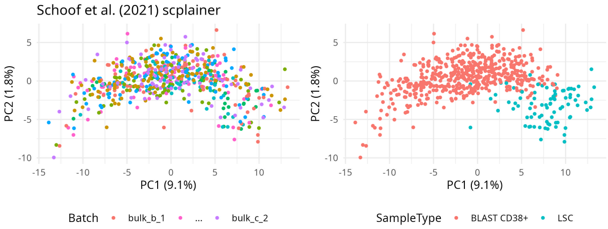

(d)

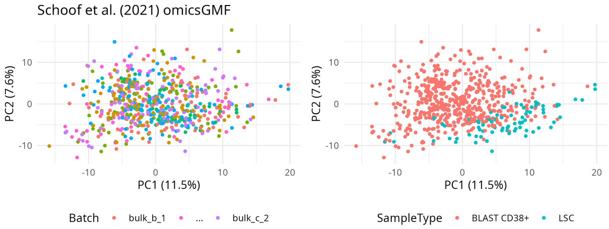

Supplementary Figure 1.5. Principal component analysis of Schoof et al. (2021) dataset under different preprocessing strategies. Principal component analysis (PCA) plots illustrating sample distributions under four conditions: (a) uncorrected data, (b) original data as reported by Schoof et al. (2021), (c) data processed using scplainer, and (d) data processed using omicsGMF. In each panel, the left plot shows samples colored by technical batch, while the right plot shows samples colored by sample type. Axes represent the first two principal components (PC1 and PC2), with the percentage of explained variance indicated in parentheses.

### Supplementary Figure 1.6: Khan et al. (2025)

(a)

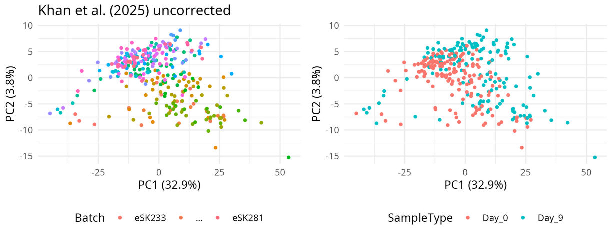

(b)

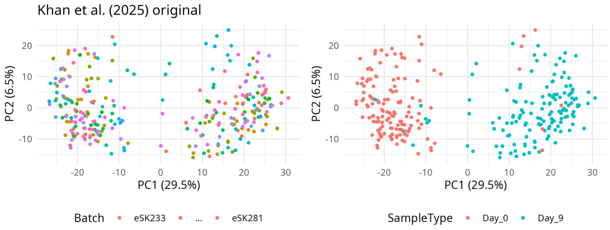

(c)

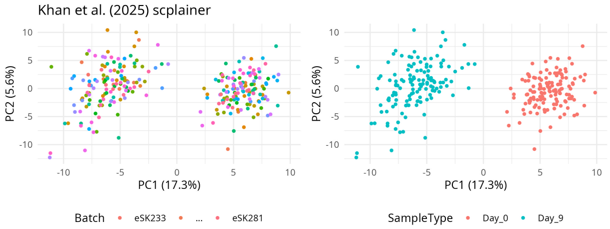

(d)

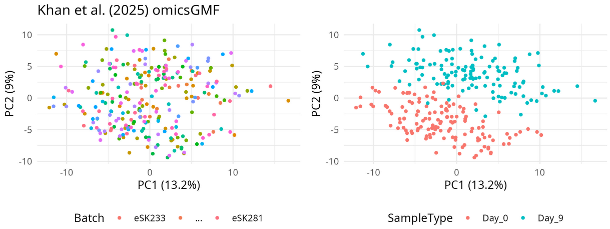

Supplementary Figure 1.6. Principal component analysis of Khan et al. (2025) dataset under different preprocessing strategies. Principal component analysis (PCA) plots illustrating sample distributions under four conditions: (a) uncorrected data, (b) original data as reported by Khan et al. (2025), (c) data processed using scplainer, and (d) data processed using omicsGMF. In each panel, the left plot shows samples colored by technical batch, while the right plot shows samples colored by sample type. Axes represent the first two principal components (PC1 and PC2), with the percentage of explained variance indicated in parentheses.

### Supplementary Figure 1.7: Krull et al. (2024)

(a)

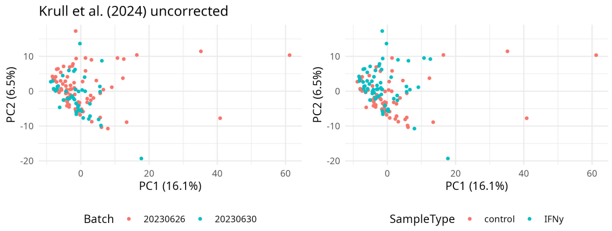

(b)

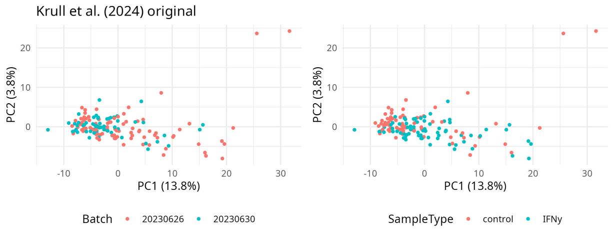

(c)

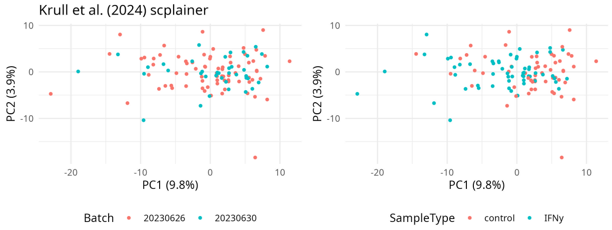

(d)

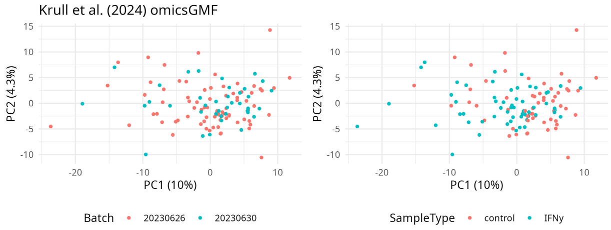

Supplementary Figure 1.7. Principal component analysis of Krull et al. (2024) dataset under different preprocessing strategies. Principal component analysis (PCA) plots illustrating sample distributions under four conditions: (a) uncorrected data, (b) original data as reported by Krull et al. (2024), (c) data processed using scplainer, and (d) data processed using omicsGMF. In each panel, the left plot shows samples colored by technical batch, while the right plot shows samples colored by sample type. Axes represent the first two principal components (PC1 and PC2), with the percentage of explained variance indicated in parentheses.

#### Supplementary Figure 2: Module membership vs. annotation overlap

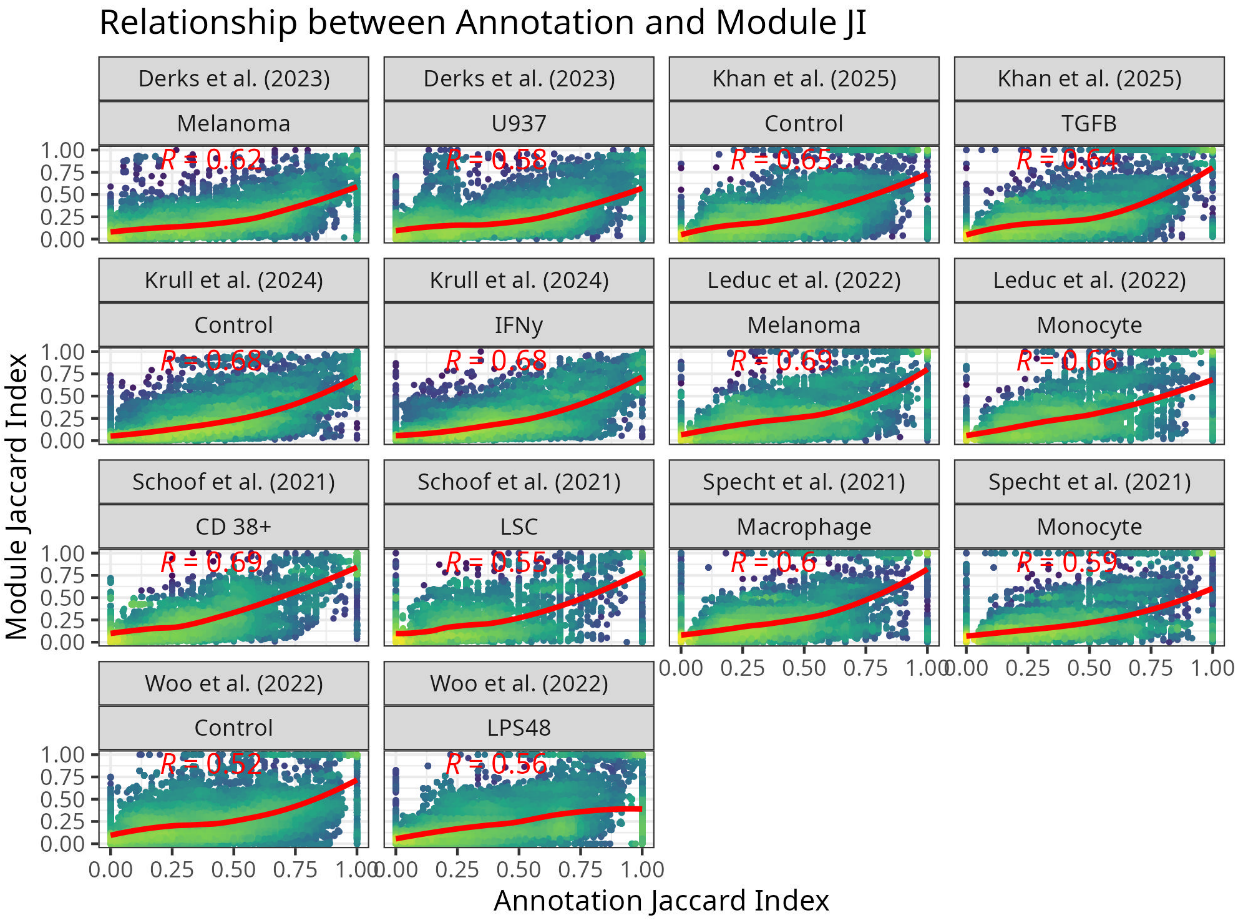

Supplementary Figure 2. Relationship between module protein membership and biological functional interpretation overlap. Scatter plots display the Spearman correlation between the Median Jaccard Index (y-axis) and the Annotation Jaccard Index (x-axis). Each panel represents one of the seven evaluated single-cell proteomics datasets and cell-type/treatment. Individual data points correspond to pairwise comparisons of module sets generated through varying pre-processing strategies, detection methods, and parameter configurations. Red curves indicate locally estimated smoothing (LOESS) fits. Spearman correlation coefficients ($R$) are reported.

### BHI benchmark of module sets

#### Supplementary Figure 3.1: GO Cellular Compartment, Woo et al. (2022)

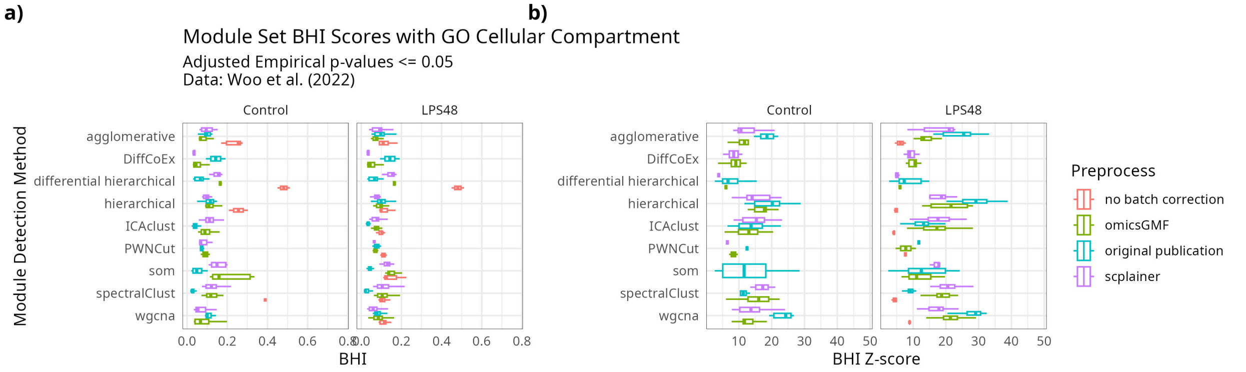

Supplementary Figure 3.1. Comparison of module sets with GO Cellular Compartment for the Woo et al. (2022) dataset. Performance is displayed for two experimental conditions: control (left) and LPS48 (right). (a) Biological Homogeneity Index (BHI) scores across various module detection methods. (b) BHI $Z$-scores standardized against matched randomized distributions. The y-axis lists nine distinct module detection methods. Horizontal lines and points indicate the range of scores achieved across the tested parameter configurations for each method. Colors represent the four pre-processing strategies evaluated: original publication (blue), no batch correction (red), omicsGMF (green) and scplainer (purple). All displayed data points correspond to module sets with an adjusted empirical $p$-value $\leq 0.05$ and Shapiro-Wilk test ($p \geq 0.0001$).

#### Supplementary Figure 3.2: GO Cellular Compartment, Krull et al. (2024)

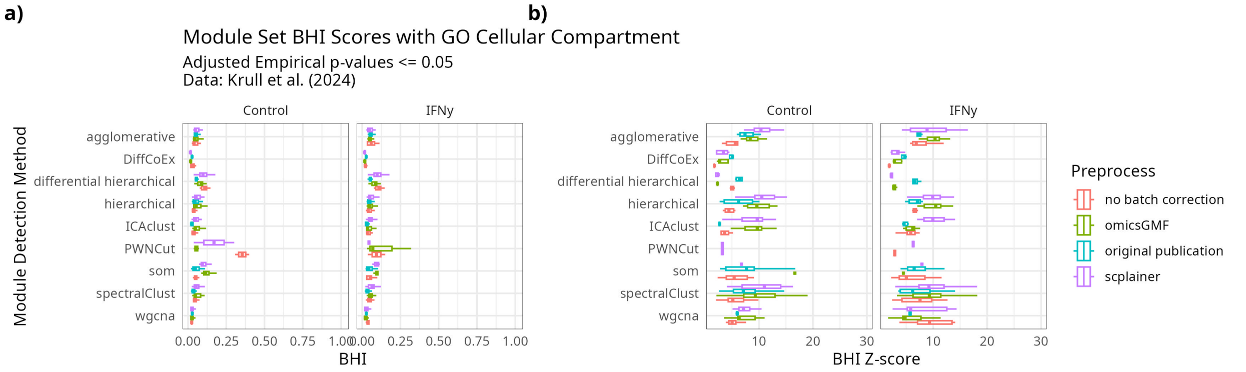

Supplementary Figure 3.2. Comparison of module sets with GO Cellular Compartment for the Krull et al. (2024) dataset. Performance is displayed for two experimental conditions: control (left) and IFN$\gamma$ (right). (a) Biological Homogeneity Index (BHI) scores across various module detection methods. (b) BHI $Z$-scores standardized against matched randomized distributions. The y-axis lists nine distinct module detection methods. Horizontal lines and points indicate the range of scores achieved across the tested parameter configurations for each method. Colors represent the four pre-processing strategies evaluated: original publication (blue), no batch correction (red), omicsGMF (green) and scplainer (purple). All displayed data points correspond to module sets with an adjusted empirical $p$-value $\leq 0.05$ and Shapiro-Wilk test ($p \geq 0.0001$).

#### Supplementary Figure 3.3: GO Cellular Compartment, Specht et al. (2021)

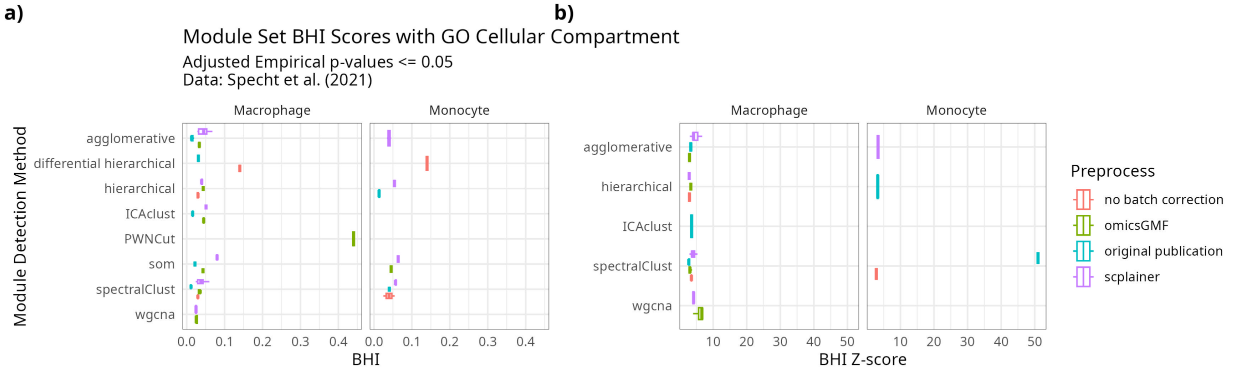

Supplementary Figure 3.3. Comparison of module sets with GO Cellular Compartment for the Specht et al. (2021) dataset. Performance is displayed for two experimental conditions: macrophages (left) and monocytes (right). (a) Biological Homogeneity Index (BHI) scores across various module detection methods. (b) BHI $Z$-scores standardized against matched randomized distributions. The y-axis lists nine distinct module detection methods. Horizontal lines and points indicate the range of scores achieved across the tested parameter configurations for each method. Colors represent the four pre-processing strategies evaluated: original publication (blue), no batch correction (red), omicsGMF (green) and scplainer (purple). All displayed data points correspond to module sets with an adjusted empirical $p$-value $\leq 0.05$ and Shapiro-Wilk test ($p \geq 0.0001$).

#### Supplementary Figure 3.4: GO Cellular Compartment, Schoof et al. (2021)

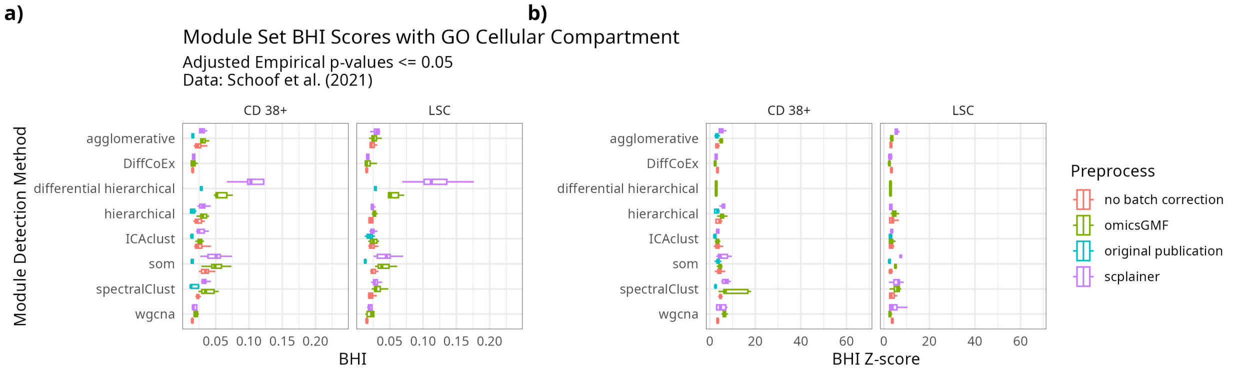

Supplementary Figure 3.4. Comparison of module sets with GO Cellular Compartment for the Schoof et al. (2021) dataset. Performance is displayed for two experimental conditions: CD38+ (left) and LSC (right). (a) Biological Homogeneity Index (BHI) scores across various module detection methods. (b) BHI $Z$-scores standardized against matched randomized distributions. The y-axis lists nine distinct module detection methods. Horizontal lines and points indicate the range of scores achieved across the tested parameter configurations for each method. Colors represent the four pre-processing strategies evaluated: original publication (blue), no batch correction (red), omicsGMF (green) and scplainer (purple). All displayed data points correspond to module sets with an adjusted empirical $p$-value $\leq 0.05$ and Shapiro-Wilk test ($p \geq 0.0001$).

#### Supplementary Figure 3.5: GO Cellular Compartment, Leduc et al. (2022)

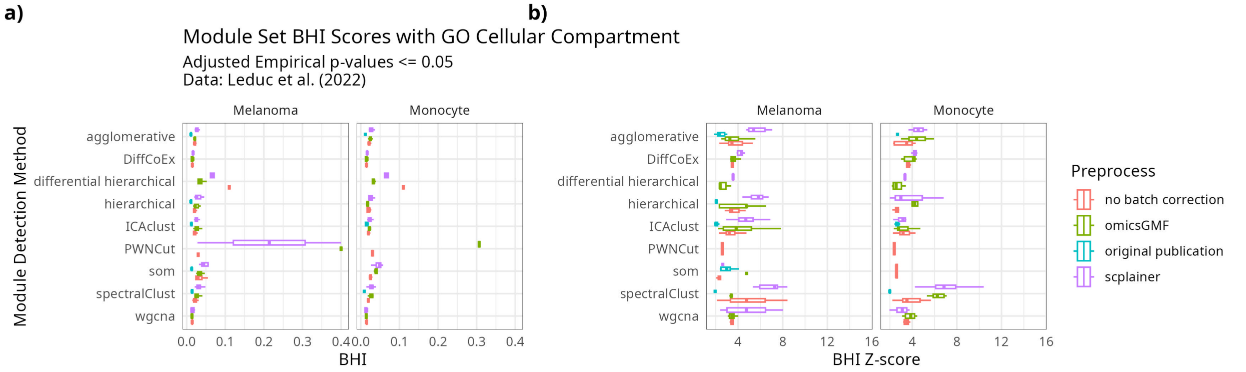

Supplementary Figure 3.5. Comparison of module sets with GO Cellular Compartment for the Leduc et al. (2022) dataset. Performance is displayed for two experimental conditions: melanoma (left) and monocytes (right). (a) Biological Homogeneity Index (BHI) scores across various module detection methods. (b) BHI $Z$-scores standardized against matched randomized distributions. The y-axis lists nine distinct module detection methods. Horizontal lines and points indicate the range of scores achieved across the tested parameter configurations for each method. Colors represent the four pre-processing strategies evaluated: original publication (blue), no batch correction (red), omicsGMF (green) and scplainer (purple). All displayed data points correspond to module sets with an adjusted empirical $p$-value $\leq 0.05$ and Shapiro-Wilk test ($p \geq 0.0001$).

#### Supplementary Figure 3.6: GO Cellular Compartment, Khan et al. (2025)

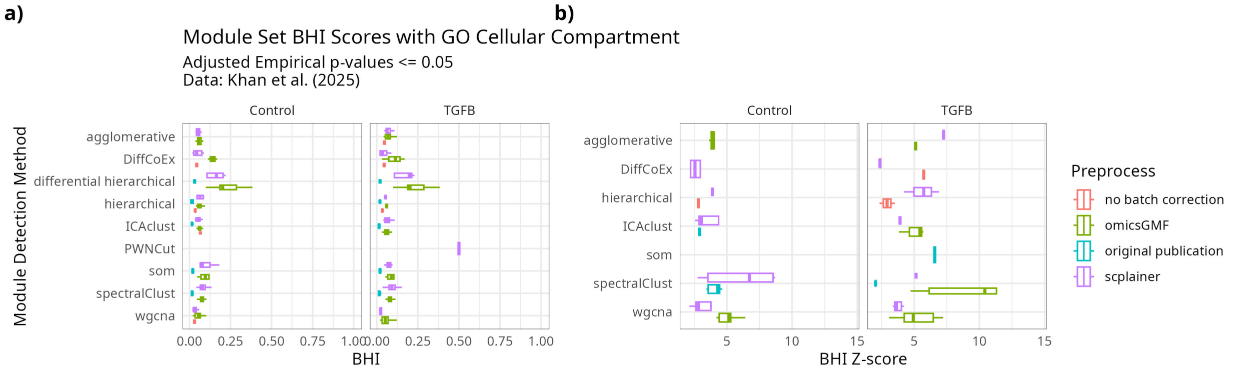

Supplementary Figure 3.6. Comparison of module sets with GO Cellular Compartment for the Khan et al. (2025) dataset. Performance is displayed for two experimental conditions: Day 0 (left) and Day 9 (right). (a) Biological Homogeneity Index (BHI) scores across various module detection methods. (b) BHI $Z$-scores standardized against matched randomized distributions. The y-axis lists nine distinct module detection methods. Horizontal lines and points indicate the range of scores achieved across the tested parameter configurations for each method. Colors represent the four pre-processing strategies evaluated: original publication (blue), no batch correction (red), omicsGMF (green) and scplainer (purple). All displayed data points correspond to module sets with an adjusted empirical $p$-value $\leq 0.05$ and Shapiro-Wilk test ($p \geq 0.0001$).

### Supplementary Figure 3.7: GO Cellular Compartment, Derks et al. (2023)

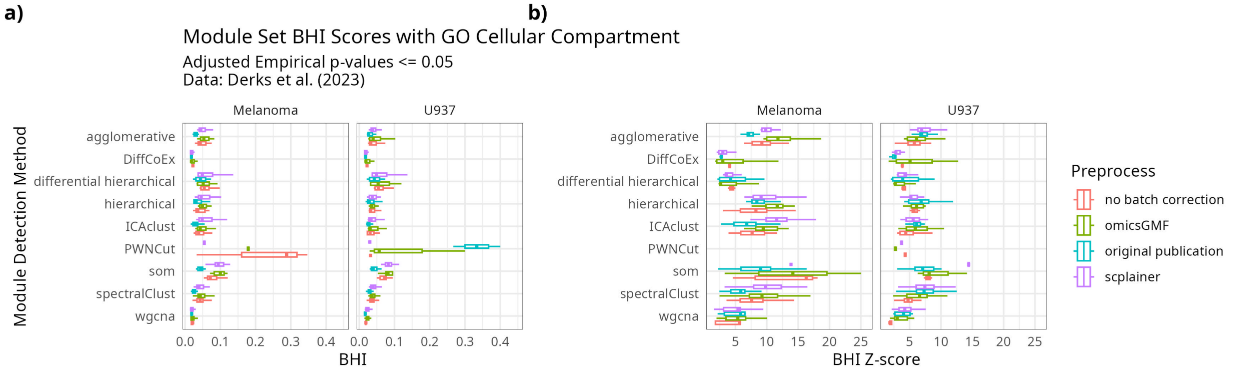

Supplementary Figure 3.7. Comparison of module sets with GO Cellular Compartment for the Derks et al. (2023) dataset. Performance is displayed for two experimental conditions: melanoma (left) and U937 (right). (a) Biological Homogeneity Index (BHI) scores across various module detection methods. (b) BHI $Z$-scores standardized against matched randomized distributions. The y-axis lists nine distinct module detection methods. Horizontal lines and points indicate the range of scores achieved across the tested parameter configurations for each method. Colors represent the four pre-processing strategies evaluated: original publication (blue), no batch correction (red), omicsGMF (green) and scplainer (purple). All displayed data points correspond to module sets with an adjusted empirical $p$-value $\leq 0.05$ and Shapiro-Wilk test ($p \geq 0.0001$).

### Supplementary Figure 3.8: GO Molecular Function, Woo et al. (2022)

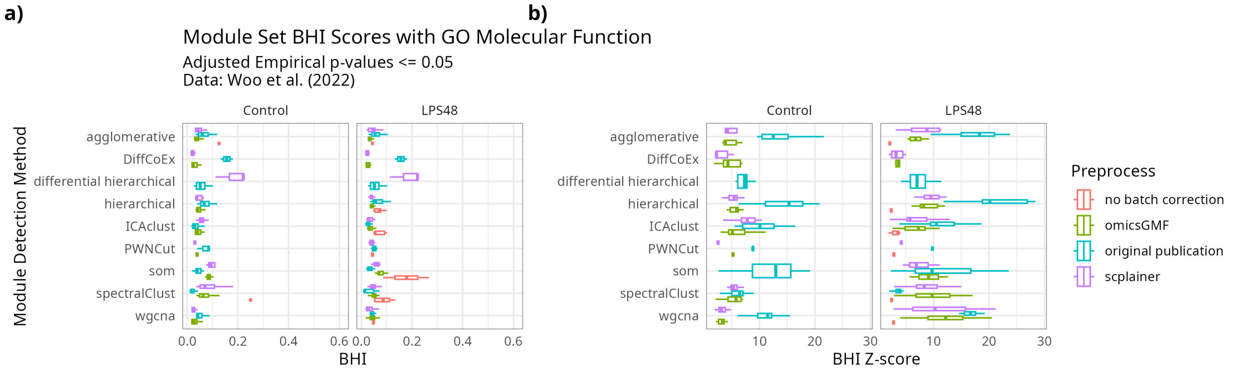

Supplementary Figure 3.8. Comparison of module sets with GO Molecular Function for the Woo et al. (2022) dataset. Performance is displayed for two experimental conditions: control (left) and LPS48 (right). (a) Biological Homogeneity Index (BHI) scores across various module detection methods. (b) BHI $Z$-scores standardized against matched randomized distributions. The y-axis lists nine distinct module detection methods. Horizontal lines and points indicate the range of scores achieved across the tested parameter configurations for each method. Colors represent the four pre-processing strategies evaluated: original publication (blue), no batch correction (red), omicsGMF (green) and scplainer (purple). All displayed data points correspond to module sets with an adjusted empirical $p$-value $\leq 0.05$ and Shapiro-Wilk test ($p \geq 0.0001$).

#### Supplementary Figure 3.9: GO Molecular Function, Krull et al. (2024)

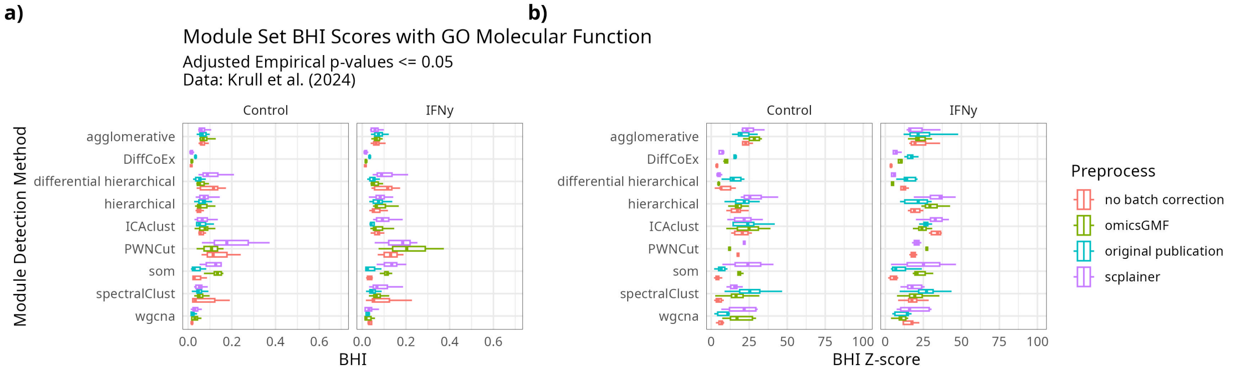

Supplementary Figure 3.9. Comparison of module sets with GO Molecular Function for the Krull et al. (2024) dataset. Performance is displayed for two experimental conditions: control (left) and IFN$\gamma$ (right). (a) Biological Homogeneity Index (BHI) scores across various module detection methods. (b) BHI $Z$-scores standardized against matched randomized distributions. The y-axis lists nine distinct module detection methods. Horizontal lines and points indicate the range of scores achieved across the tested parameter configurations for each method. Colors represent the four pre-processing strategies evaluated: original publication (blue), no batch correction (red), omicsGMF (green) and scplainer (purple). All displayed data points correspond to module sets with an adjusted empirical $p$-value $\leq 0.05$ and Shapiro-Wilk test ($p \geq 0.0001$).

#### Supplementary Figure 3.10: GO Molecular Function, Specht et al. (2021)

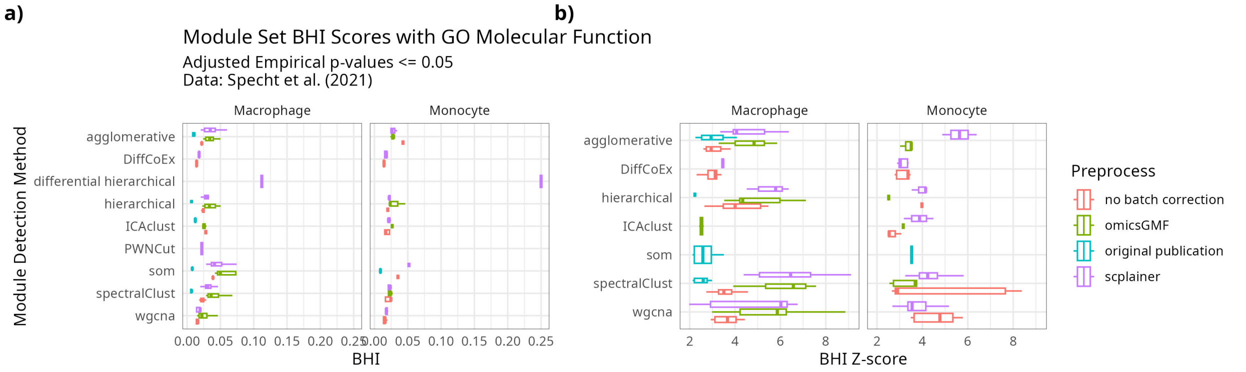

Supplementary Figure 3.10. Comparison of module sets with GO Molecular Function for the Specht et al. (2021) dataset. Performance is displayed for two experimental conditions: macrophages (left) and monocytes (right). (a) Biological Homogeneity Index (BHI) scores across various module detection methods. (b) BHI $Z$-scores standardized against matched randomized distributions. The y-axis lists nine distinct module detection methods. Horizontal lines and points indicate the range of scores achieved across the tested parameter configurations for each method. Colors represent the four pre-processing strategies evaluated: original publication (blue), no batch correction (red), omicsGMF (green) and scplainer (purple). All displayed data points correspond to module sets with an adjusted empirical $p$-value $\leq 0.05$ and Shapiro-Wilk test ($p \geq 0.0001$).

#### Supplementary Figure 3.11: GO Molecular Function, Schoof et al. (2021)

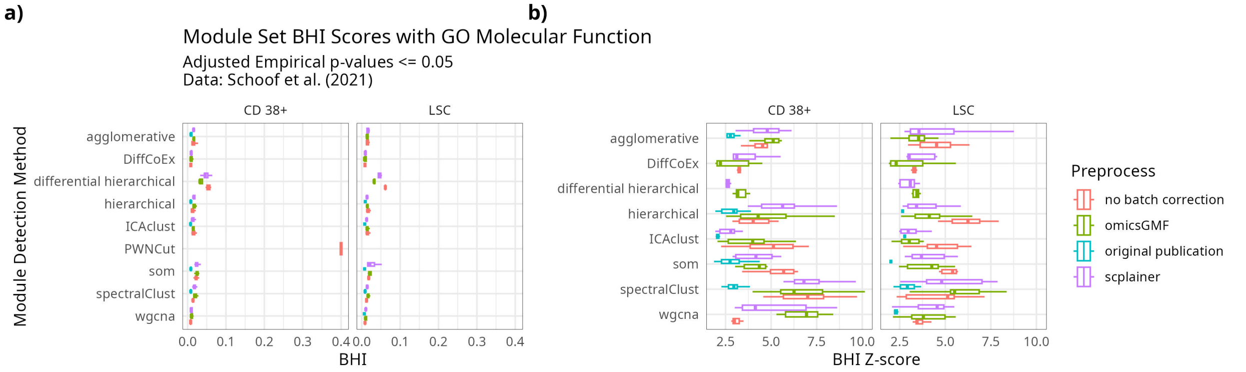

Supplementary Figure 3.11. Comparison of module sets with GO Molecular Function for the Schoof et al. (2021) dataset. Performance is displayed for two experimental conditions: CD38+ (left) and LSC (right). (a) Biological Homogeneity Index (BHI) scores across various module detection methods. (b) BHI $Z$-scores standardized against matched randomized distributions. The y-axis lists nine distinct module detection methods. Horizontal lines and points indicate the range of scores achieved across the tested parameter configurations for each method. Colors represent the four pre-processing strategies evaluated: original publication (blue), no batch correction (red), omicsGMF (green) and scplainer (purple). All displayed data points correspond to module sets with an adjusted empirical $p$-value $\leq 0.05$ and Shapiro-Wilk test ($p \geq 0.0001$).

#### Supplementary Figure 3.12: GO Molecular Function, Leduc et al. (2022)

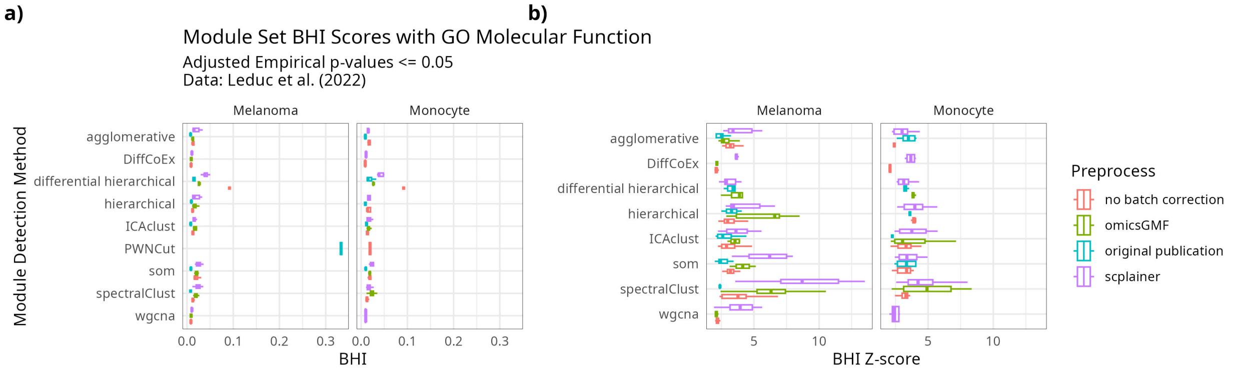

Supplementary Figure 3.12. Comparison of module sets with GO Molecular Function for the Leduc et al. (2022) dataset. Performance is displayed for two experimental conditions: melanoma (left) and monocytes (right). (a) Biological Homogeneity Index (BHI) scores across various module detection methods. (b) BHI $Z$-scores standardized against matched randomized distributions. The y-axis lists nine distinct module detection methods. Horizontal lines and points indicate the range of scores achieved across the tested parameter configurations for each method. Colors represent the four pre-processing strategies evaluated: original publication (blue), no batch correction (red), omicsGMF (green) and scplainer (purple). All displayed data points correspond to module sets with an adjusted empirical $p$-value $\leq 0.05$ and Shapiro-Wilk test ($p \geq 0.0001$).

#### Supplementary Figure 3.13: GO Molecular Function, Khan et al. (2025)

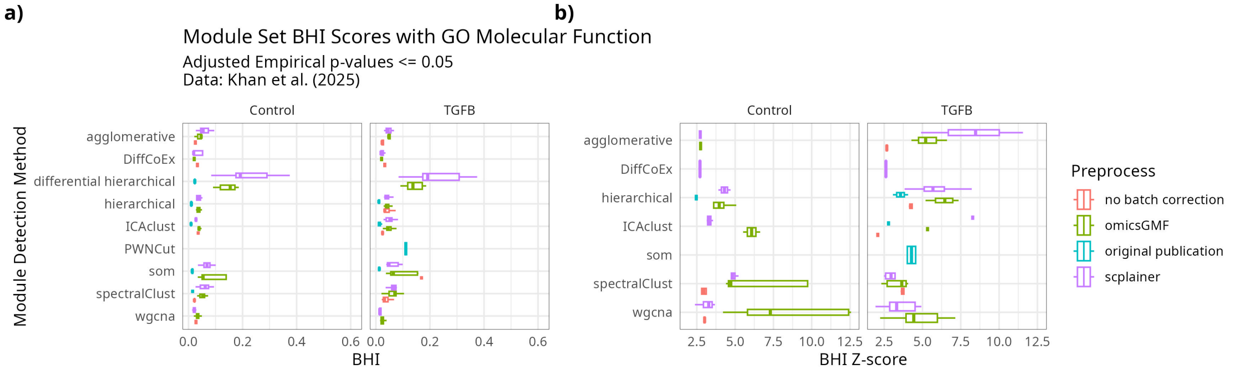

Supplementary Figure 3.13. Comparison of module sets with GO Molecular Function for the Khan et al. (2025) dataset. Performance is displayed for two experimental conditions: Day 0 (left) and Day 9 (right). (a) Biological Homogeneity Index (BHI) scores across various module detection methods. (b) BHI $Z$-scores standardized against matched randomized distributions. The y-axis lists nine distinct module detection methods. Horizontal lines and points indicate the range of scores achieved across the tested parameter configurations for each method. Colors represent the four pre-processing strategies evaluated: original publication (blue), no batch correction (red), omicsGMF (green) and scplainer (purple). All displayed data points correspond to module sets with an adjusted empirical $p$-value $\leq 0.05$ and Shapiro-Wilk test ($p \geq 0.0001$).

#### Supplementary Figure 3.14: GO Molecular Function, Derks et al. (2023)

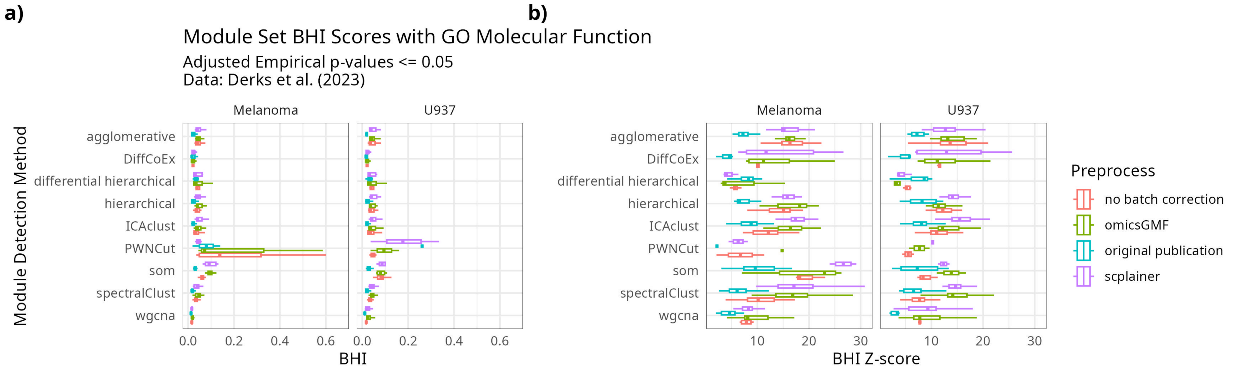

Supplementary Figure 3.14. Comparison of module sets with GO Molecular Function for the Derks et al. (2023) dataset. Performance is displayed for two experimental conditions: melanoma (left) and U937 (right). (a) Biological Homogeneity Index (BHI) scores across various module detection methods. (b) BHI $Z$-scores standardized against matched randomized distributions. The y-axis lists nine distinct module detection methods. Horizontal lines and points indicate the range of scores achieved across the tested parameter configurations for each method. Colors represent the four pre-processing strategies evaluated: original publication (blue), no batch correction (red), omicsGMF (green) and scplainer (purple). All displayed data points correspond to module sets with an adjusted empirical $p$-value $\leq 0.05$ and Shapiro-Wilk test ($p \geq 0.0001$).

#### Supplementary Figure 3.15: GO Biological Process, Woo et al. (2022)

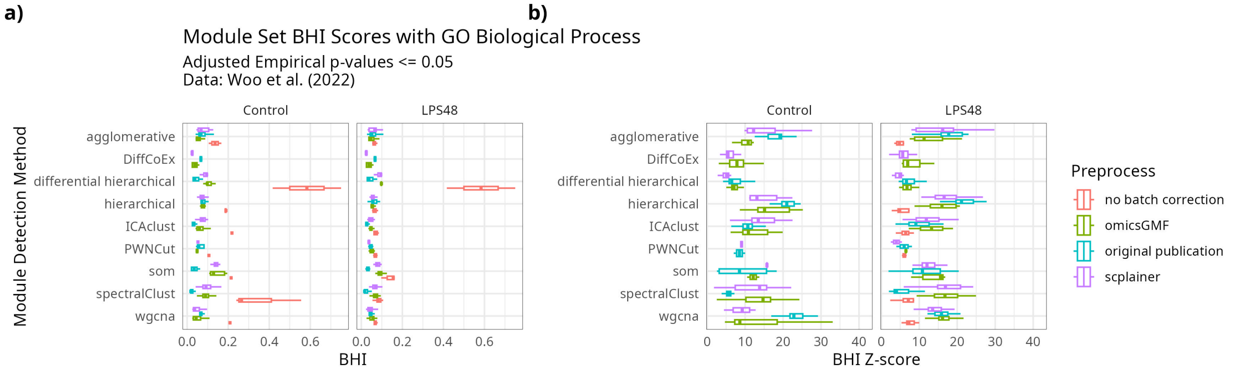

Supplementary Figure 3.15. Comparison of module sets with GO Biological Process for the Woo et al. (2022) dataset. Performance is displayed for two experimental conditions: control (left) and LPS48 (right). (a) Biological Homogeneity Index (BHI) scores across various module detection methods. (b) BHI $Z$-scores standardized against matched randomized distributions. The y-axis lists nine distinct module detection methods. Horizontal lines and points indicate the range of scores achieved across the tested parameter configurations for each method. Colors represent the four pre-processing strategies evaluated: original publication (blue), no batch correction (red), omicsGMF (green) and scplainer (purple). All displayed data points correspond to module sets with an adjusted empirical $p$-value $\leq 0.05$ and Shapiro-Wilk test ($p \geq 0.0001$).

#### Supplementary Figure 3.16: GO Biological Process, Krull et al. (2024)

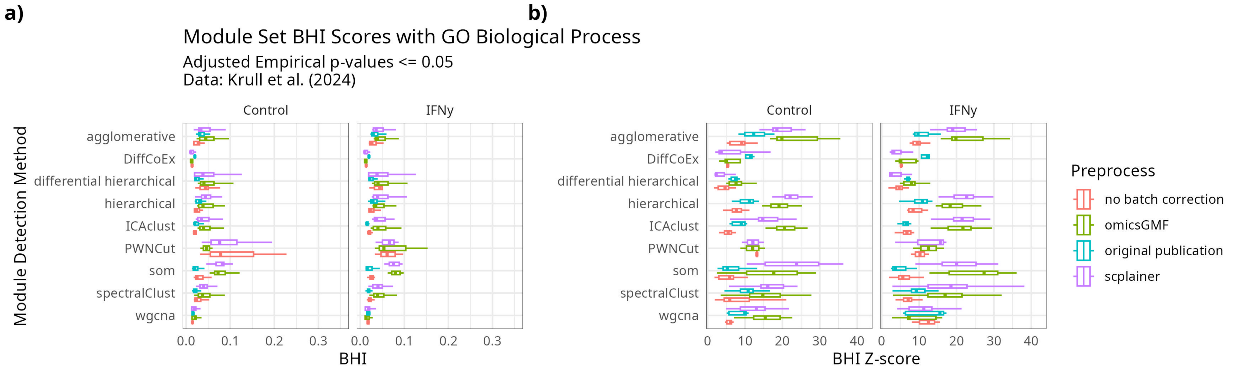

Supplementary Figure 3.16. Comparison of module sets with GO Biological Process for the Krull et al. (2024) dataset. Performance is displayed for two experimental conditions: control (left) and IFN$\gamma$ (right). (a) Biological Homogeneity Index (BHI) scores across various module detection methods. (b) BHI $Z$-scores standardized against matched randomized distributions. The y-axis lists nine distinct module detection methods. Horizontal lines and points indicate the range of scores achieved across the tested parameter configurations for each method. Colors represent the four pre-processing strategies evaluated: original publication (blue), no batch correction (red), omicsGMF (green) and scplainer (purple). All displayed data points correspond to module sets with an adjusted empirical $p$-value $\leq 0.05$ and Shapiro-Wilk test ($p \geq 0.0001$).

#### Supplementary Figure 3.17: GO Biological Process, Specht et al. (2021)

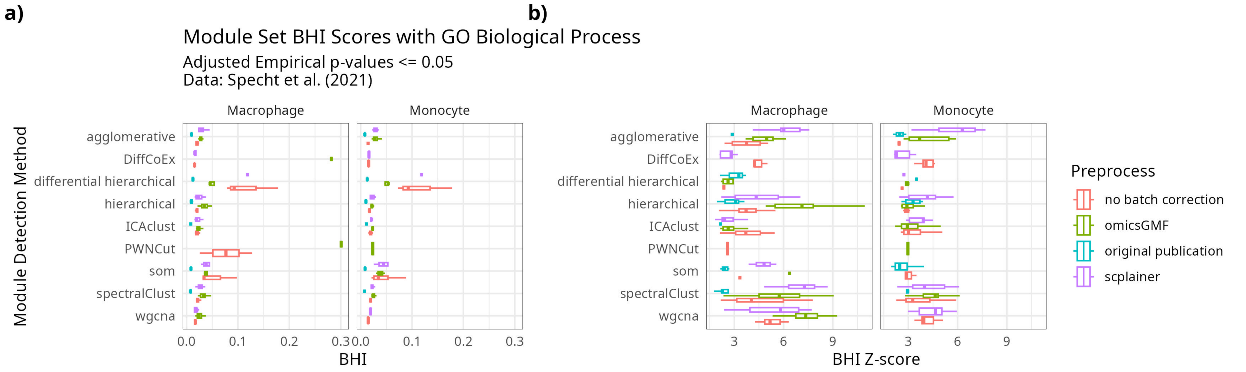

Supplementary Figure 3.17. Comparison of module sets with GO Biological Process for the Specht et al. (2021) dataset. Performance is displayed for two experimental conditions: macrophages (left) and monocytes (right). (a) Biological Homogeneity Index (BHI) scores across various module detection methods. (b) BHI $Z$-scores standardized against matched randomized distributions. The y-axis lists nine distinct module detection methods. Horizontal lines and points indicate the range of scores achieved across the tested parameter configurations for each method. Colors represent the four pre-processing strategies evaluated: original publication (blue), no batch correction (red), omicsGMF (green) and scplainer (purple). All displayed data points correspond to module sets with an adjusted empirical $p$-value $\leq 0.05$ and Shapiro-Wilk test ($p \geq 0.0001$).

#### Supplementary Figure 3.18: GO Biological Process, Schoof et al. (2021)

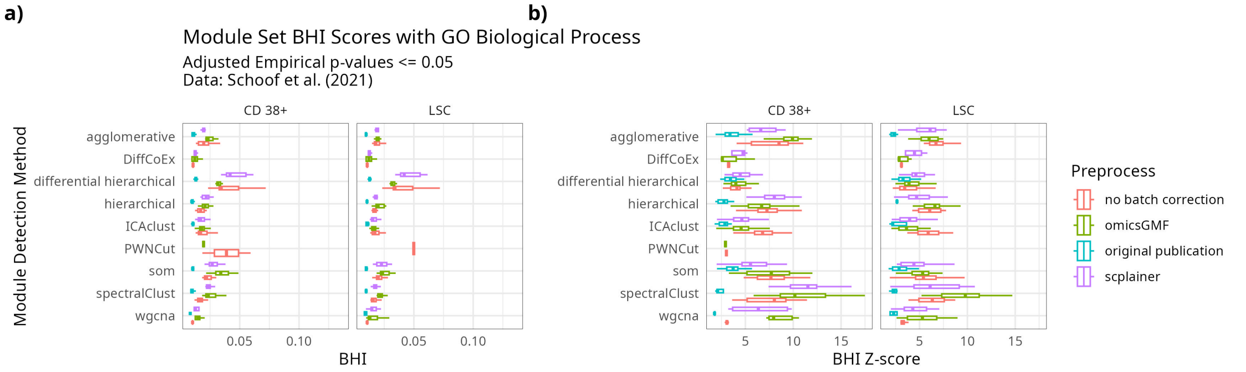

Supplementary Figure 3.18. Comparison of module sets with GO Biological Process for the Schoof et al. (2021) dataset. Performance is displayed for two experimental conditions: CD38+ (left) and LSC (right). (a) Biological Homogeneity Index (BHI) scores across various module detection methods. (b) BHI $Z$-scores standardized against matched randomized distributions. The y-axis lists nine distinct module detection methods. Horizontal lines and points indicate the range of scores achieved across the tested parameter configurations for each method. Colors represent the four pre-processing strategies evaluated: original publication (blue), no batch correction (red), omicsGMF (green) and scplainer (purple). All displayed data points correspond to module sets with an adjusted empirical $p$-value $\leq 0.05$ and Shapiro-Wilk test ($p \geq 0.0001$).

### Supplementary Figure 3.19: GO Biological Process, Leduc et al. (2022)

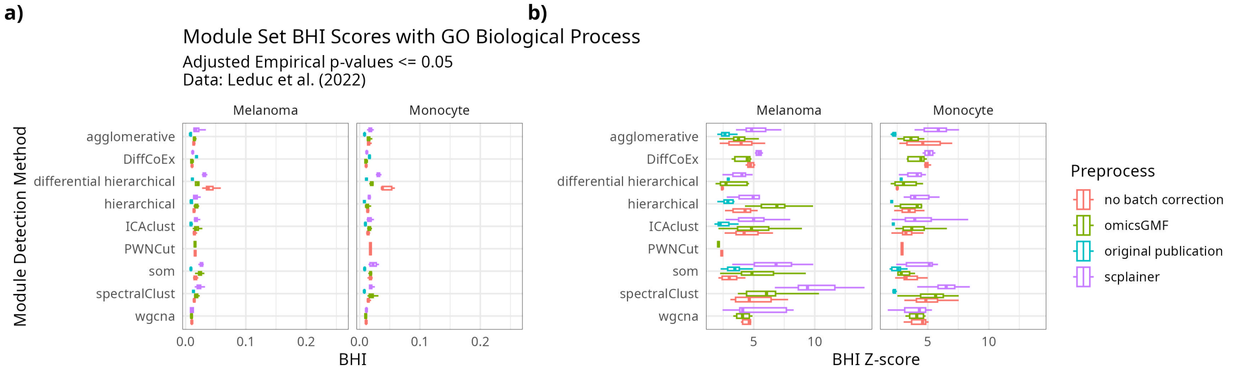

Supplementary Figure 3.19. Comparison of module sets with GO Biological Process for the Leduc et al. (2022) dataset. Performance is displayed for two experimental conditions: melanoma (left) and monocytes (right). (a) Biological Homogeneity Index (BHI) scores across various module detection methods. (b) BHI $Z$-scores standardized against matched randomized distributions. The y-axis lists nine distinct module detection methods. Horizontal lines and points indicate the range of scores achieved across the tested parameter configurations for each method. Colors represent the four pre-processing strategies evaluated: original publication (blue), no batch correction (red), omicsGMF (green) and scplainer (purple). All displayed data points correspond to module sets with an adjusted empirical $p$-value $\leq 0.05$ and Shapiro-Wilk test ($p \geq 0.0001$).

### Supplementary Figure 3.20: GO Biological Process, Khan et al. (2025)

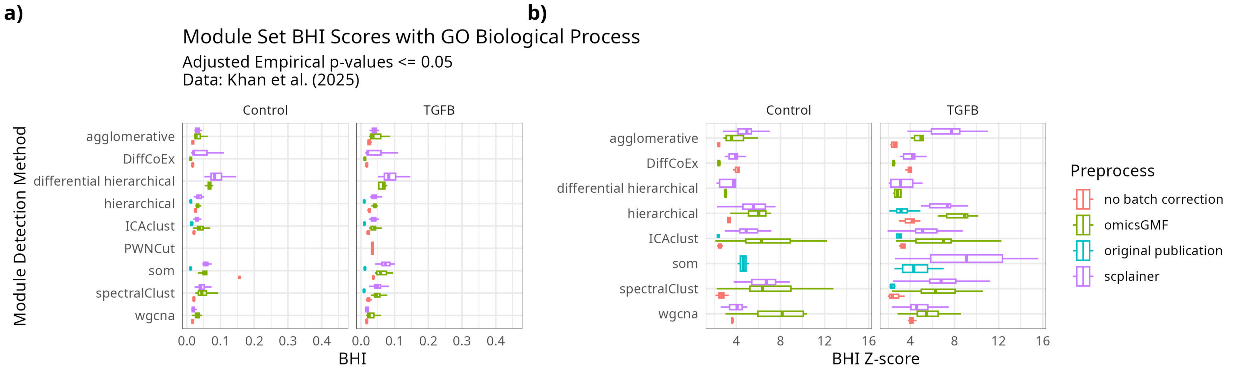

Supplementary Figure 3.20. Comparison of module sets with GO Biological Process for the Khan et al. (2025) dataset. Performance is displayed for two experimental conditions: Day 0 (left) and Day 9 (right). (a) Biological Homogeneity Index (BHI) scores across various module detection methods. (b) BHI $Z$-scores standardized against matched randomized distributions. The y-axis lists nine distinct module detection methods. Horizontal lines and points indicate the range of scores achieved across the tested parameter configurations for each method. Colors represent the four pre-processing strategies evaluated: original publication (blue), no batch correction (red), omicsGMF (green) and scplainer (purple). All displayed data points correspond to module sets with an adjusted empirical $p$-value $\leq 0.05$ and Shapiro-Wilk test ($p \geq 0.0001$).

#### Supplementary Figure 3.21: GO Biological Process, Derks et al. (2023)

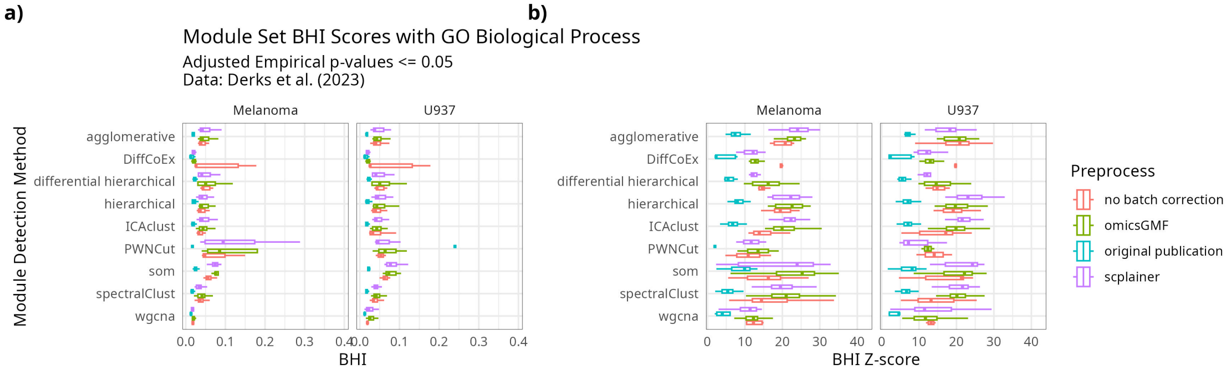

Supplementary Figure 3.21. Comparison of module sets with GO Biological Process for the Derks et al. (2023) dataset. Performance is displayed for two experimental conditions: melanoma (left) and U937 (right). (a) Biological Homogeneity Index (BHI) scores across various module detection methods. (b) BHI $Z$-scores standardized against matched randomized distributions. The y-axis lists nine distinct module detection methods. Horizontal lines and points indicate the range of scores achieved across the tested parameter configurations for each method. Colors represent the four pre-processing strategies evaluated: original publication (blue), no batch correction (red), omicsGMF (green) and scplainer (purple). All displayed data points correspond to module sets with an adjusted empirical $p$-value $\leq 0.05$ and Shapiro-Wilk test ($p \geq 0.0001$).

#### Supplementary Figure 3.22: KEGG, Woo et al. (2022)

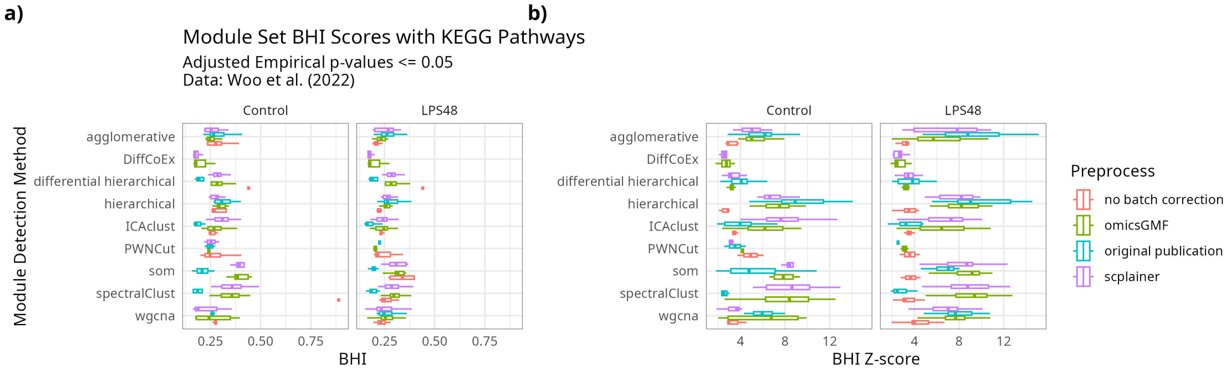

Supplementary Figure 3.22. Comparison of module sets with KEGG for the Woo et al. (2022) dataset. Performance is displayed for two experimental conditions: control (left) and LPS48 (right). (a) Biological Homogeneity Index (BHI) scores across various module detection methods. (b) BHI $Z$-scores standardized against matched randomized distributions. The y-axis lists nine distinct module detection methods. Horizontal lines and points indicate the range of scores achieved across the tested parameter configurations for each method. Colors represent the four pre-processing strategies evaluated: original publication (blue), no batch correction (red), omicsGMF (green) and scplainer (purple). All displayed data points correspond to module sets with an adjusted empirical $p$-value $\leq 0.05$ and Shapiro-Wilk test ($p \geq 0.0001$).

#### Supplementary Figure 3.23: KEGG, Krull et al. (2024)

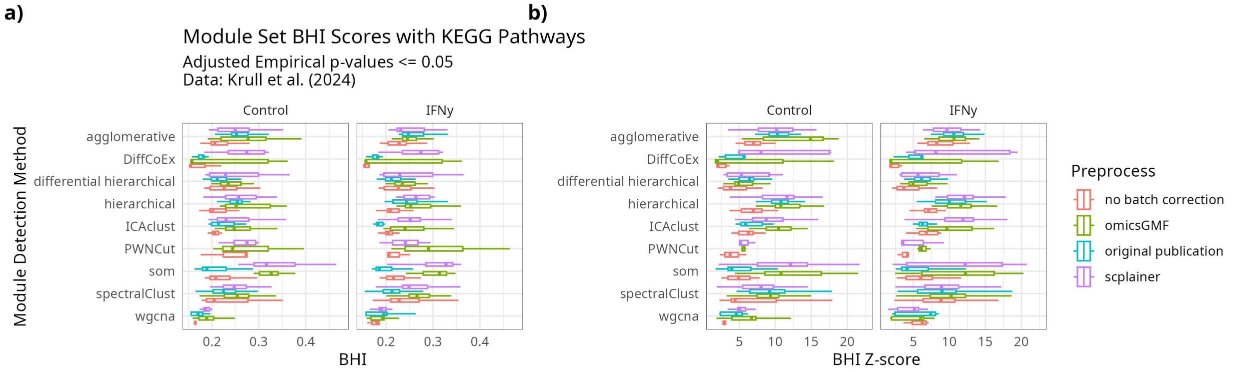

Supplementary Figure 3.23. Comparison of module sets with KEGG for the Krull et al. (2024) dataset. Performance is displayed for two experimental conditions: control (left) and IFN$\gamma$ (right). (a) Biological Homogeneity Index (BHI) scores across various module detection methods. (b) BHI $Z$-scores standardized against matched randomized distributions. The y-axis lists nine distinct module detection methods. Horizontal lines and points indicate the range of scores achieved across the tested parameter configurations for each method. Colors represent the four pre-processing strategies evaluated: original publication (blue), no batch correction (red), omicsGMF (green) and scplainer (purple). All displayed data points correspond to module sets with an adjusted empirical $p$-value $\leq 0.05$ and Shapiro-Wilk test ($p \geq 0.0001$).

#### Supplementary Figure 3.24: KEGG, Specht et al. (2021)

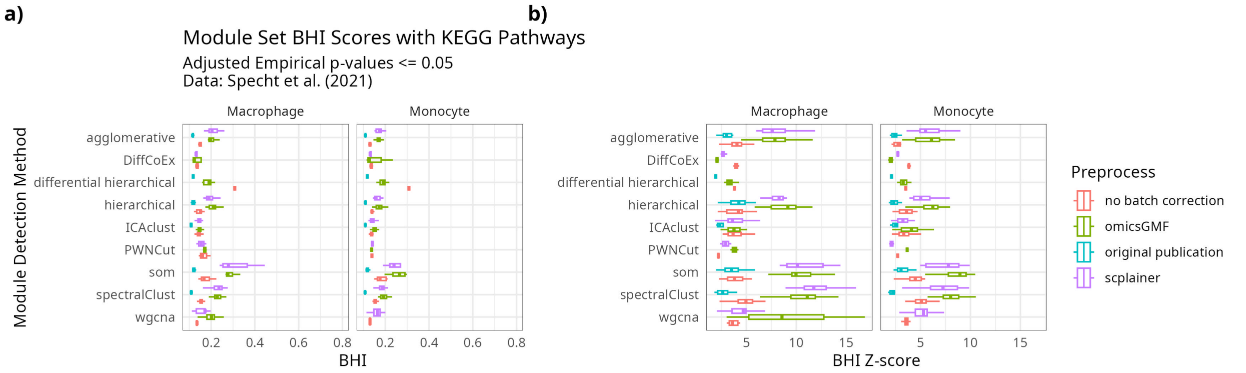

Supplementary Figure 3.24. Comparison of module sets with KEGG for the Specht et al. (2021) dataset. Performance is displayed for two experimental conditions: macrophages (left) and monocytes (right). (a) Biological Homogeneity Index (BHI) scores across various module detection methods. (b) BHI $Z$-scores standardized against matched randomized distributions. The y-axis lists nine distinct module detection methods. Horizontal lines and points indicate the range of scores achieved across the tested parameter configurations for each method. Colors represent the four pre-processing strategies evaluated: original publication (blue), no batch correction (red), omicsGMF (green) and scplainer (purple). All displayed data points correspond to module sets with an adjusted empirical $p$-value $\leq 0.05$ and Shapiro-Wilk test ($p \geq 0.0001$).

#### Supplementary Figure 3.25: KEGG, Schoof et al. (2021)

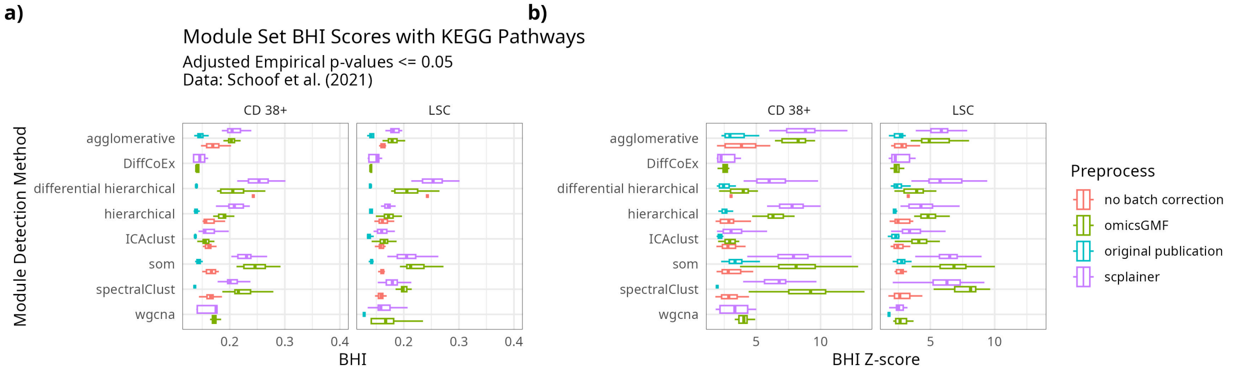

Supplementary Figure 3.25. Comparison of module sets with KEGG for the Schoof et al. (2021) dataset. Performance is displayed for two experimental conditions: CD38+ (left) and LSC (right). (a) Biological Homogeneity Index (BHI) scores across various module detection methods. (b) BHI $Z$-scores standardized against matched randomized distributions. The y-axis lists nine distinct module detection methods. Horizontal lines and points indicate the range of scores achieved across the tested parameter configurations for each method. Colors represent the four pre-processing strategies evaluated: original publication (blue), no batch correction (red), omicsGMF (green) and scplainer (purple). All displayed data points correspond to module sets with an adjusted empirical $p$-value $\leq 0.05$ and Shapiro-Wilk test ($p \geq 0.0001$).

#### Supplementary Figure 3.26: KEGG, Leduc et al. (2022)

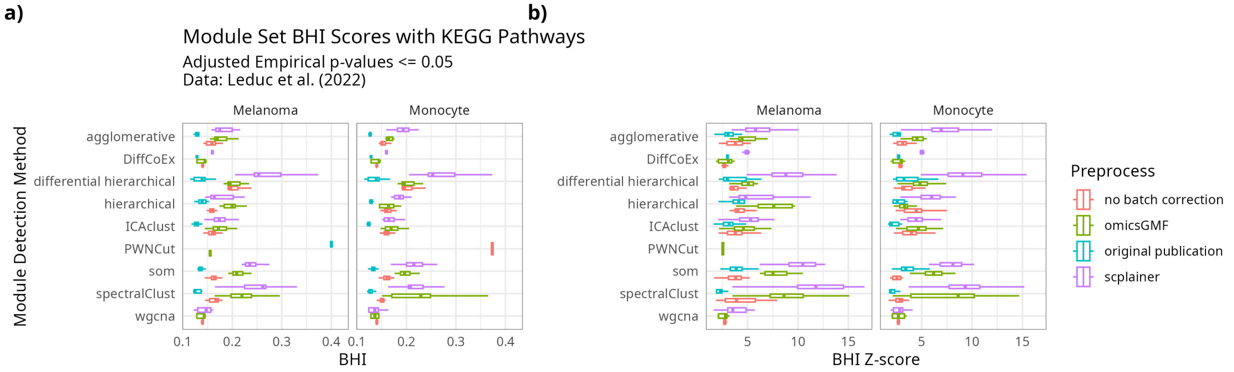

Supplementary Figure 3.26. Comparison of module sets with KEGG for the Leduc et al. (2022) dataset. Performance is displayed for two experimental conditions: melanoma (left) and monocytes (right). (a) Biological Homogeneity Index (BHI) scores across various module detection methods. (b) BHI $Z$-scores standardized against matched randomized distributions. The y-axis lists nine distinct module detection methods. Horizontal lines and points indicate the range of scores achieved across the tested parameter configurations for each method. Colors represent the four pre-processing strategies evaluated: original publication (blue), no batch correction (red), omicsGMF (green) and scplainer (purple). All displayed data points correspond to module sets with an adjusted empirical $p$-value $\leq 0.05$ and Shapiro-Wilk test ($p \geq 0.0001$).

### Supplementary Figure 3.27: KEGG, Khan et al. (2025)

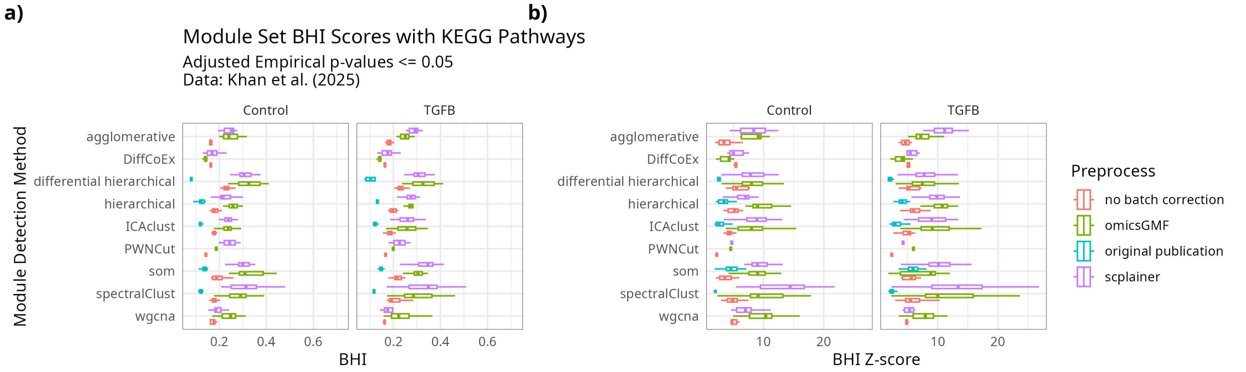

Supplementary Figure 3.27. Comparison of module sets with KEGG for the Khan et al. (2025) dataset. Performance is displayed for two experimental conditions: Day 0 (left) and Day 9 (right). (a) Biological Homogeneity Index (BHI) scores across various module detection methods. (b) BHI $Z$-scores standardized against matched randomized distributions. The y-axis lists nine distinct module detection methods. Horizontal lines and points indicate the range of scores achieved across the tested parameter configurations for each method. Colors represent the four pre-processing strategies evaluated: original publication (blue), no batch correction (red), omicsGMF (green) and scplainer (purple). All displayed data points correspond to module sets with an adjusted empirical $p$-value $\leq 0.05$ and Shapiro-Wilk test ($p \geq 0.0001$).

### Supplementary Figure 3.28: KEGG, Derks et al. (2023)

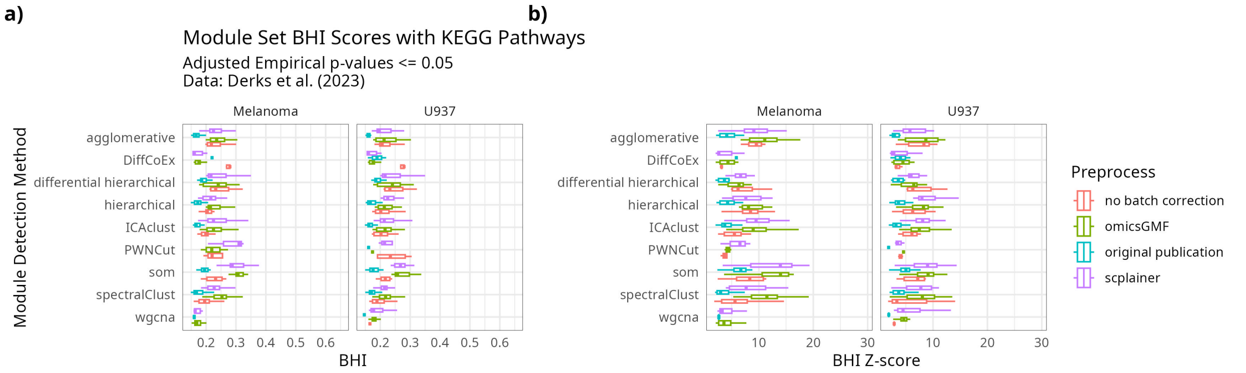

Supplementary Figure 3.28. Comparison of module sets with KEGG for the Derks et al. (2023) dataset. Performance is displayed for two experimental conditions: melanoma (left) and U937 (right). (a) Biological Homogeneity Index (BHI) scores across various module detection methods. (b) BHI $Z$-scores standardized against matched randomized distributions. The y-axis lists nine distinct module detection methods. Horizontal lines and points indicate the range of scores achieved across the tested parameter configurations for each method. Colors represent the four pre-processing strategies evaluated: original publication (blue), no batch correction (red), omicsGMF (green) and scplainer (purple). All displayed data points correspond to module sets with an adjusted empirical $p$-value $\leq 0.05$ and Shapiro-Wilk test ($p \geq 0.0001$).

### Enrichment of best-ranked module sets

#### Supplementary Figure 4.1: KEGG, Derks et al. (2023), melanoma

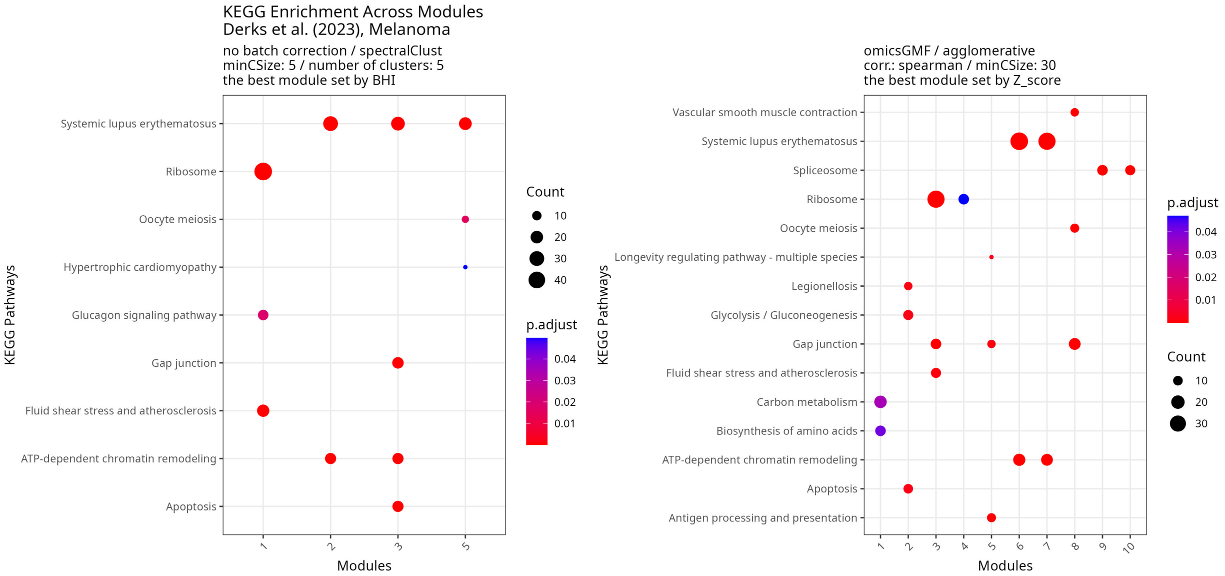

Supplementary Figure 4.1. KEGG pathway enrichment of the best-ranked module sets for the Derks et al. (2023) dataset with melanoma cell type. Dot plots illustrate KEGG over-representation results for the best-performing module sets; ranked by BHI (left) or BHI Z-score (right). The y-axis lists enriched KEGG pathways, and the x-axis represents the individual modules within the set. Dot size corresponds to the number of proteins from the module associated with the pathway (Count), while the color gradient represents the Benjamini-Hochberg adjusted p-value (p.adjust). The title of each panel specifies the pre-processing strategy, the module detection method and parameter settings.

#### Supplementary Figure 4.2: KEGG, Derks et al. (2023), U937

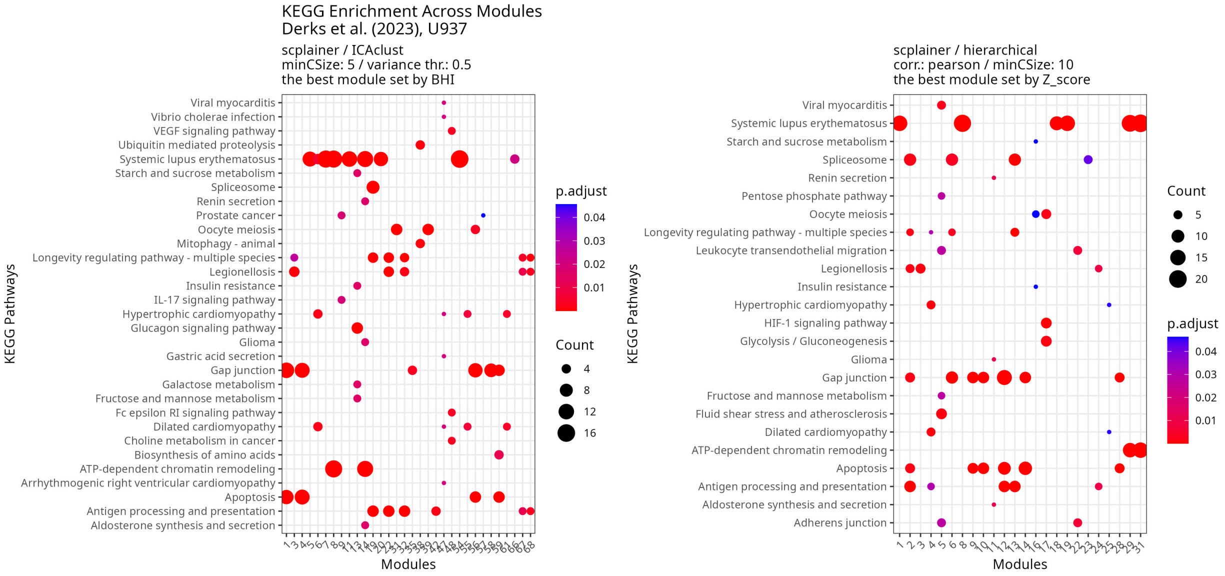

Supplementary Figure 4.2. KEGG pathway enrichment of the best-ranked module sets for the Derks et al. (2023) dataset with U937 cell type. Dot plots illustrate KEGG over-representation results for the best-performing module sets; ranked by BHI (left) or BHI Z-score (right). The y-axis lists enriched KEGG pathways, and the x-axis represents the individual modules within the set. Dot size corresponds to the number of proteins from the module associated with the pathway (Count), while the color gradient represents the Benjamini-Hochberg adjusted p-value (p.adjust). The title of each panel specifies the pre-processing strategy, the module detection method and parameter settings.

#### Supplementary Figure 4.3: KEGG, Khan et al. (2025), day 0

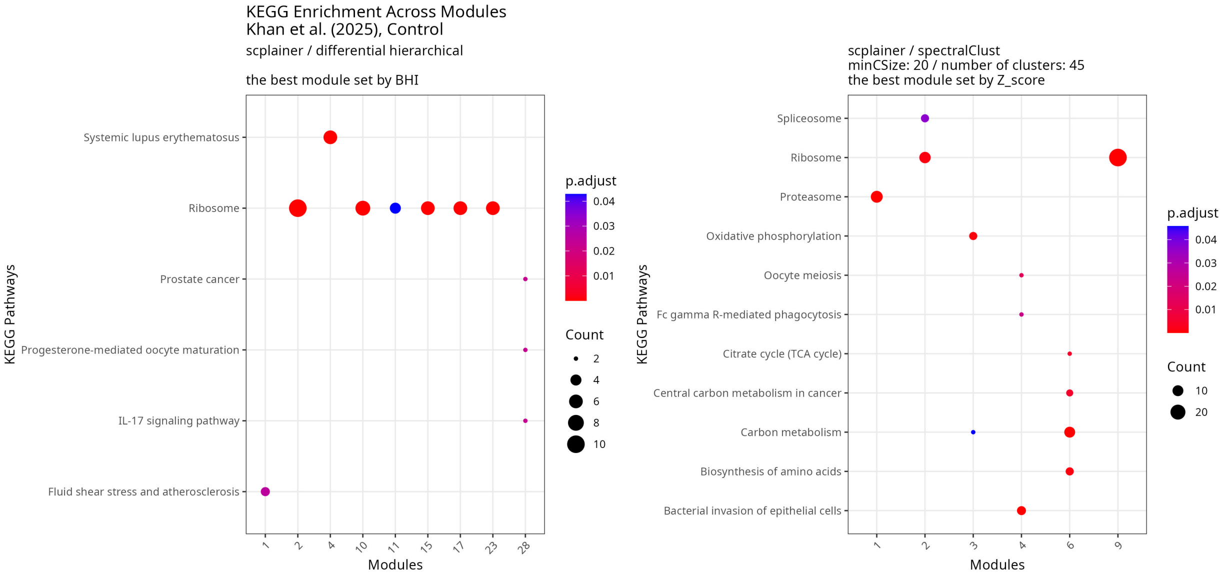

Supplementary Figure 4.3. KEGG pathway enrichment of the best-ranked module sets for the Khan et al. (2025) dataset with control non-treated cells. Dot plots illustrate KEGG over-representation results for the best-performing module sets; ranked by BHI (left) or BHI Z-score (right). The y-axis lists enriched KEGG pathways, and the x-axis represents the individual modules within the set. Dot size corresponds to the number of proteins from the module associated with the pathway (Count), while the color gradient represents the Benjamini-Hochberg adjusted p-value (p.adjust). The title of each panel specifies the pre-processing strategy, the module detection method and parameter settings.

### Supplementary Figure 4.4: KEGG, Khan et al. (2025), day 9

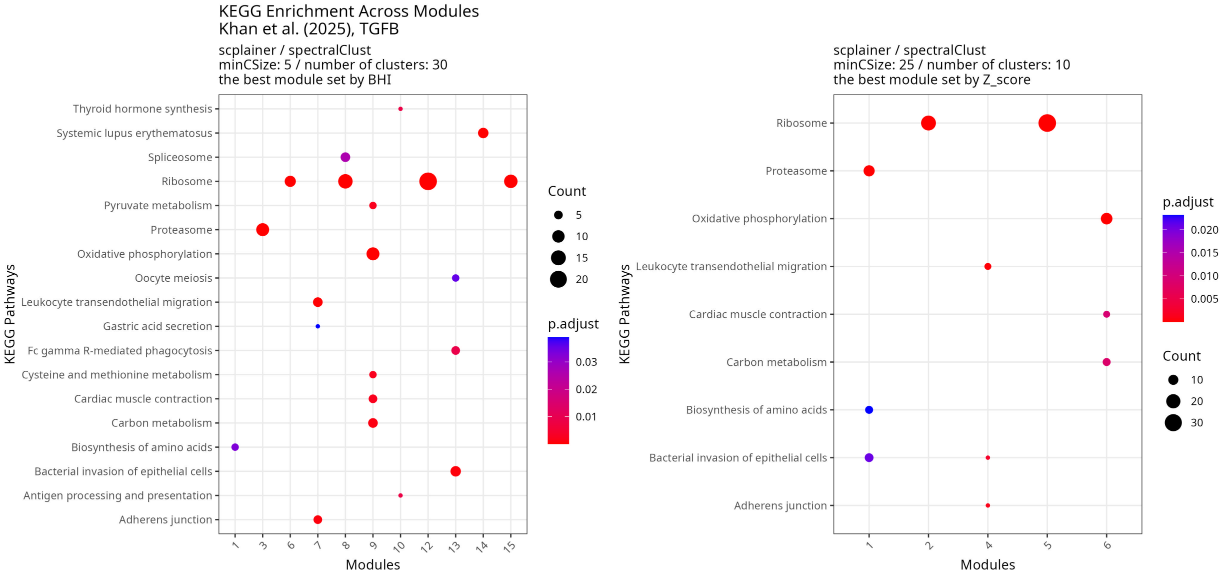

Supplementary Figure 4.4. KEGG pathway enrichment of the best-ranked module sets for the Khan et al. (2025) dataset with 9 days treated cells. Dot plots illustrate KEGG over-representation results for the best-performing module sets; ranked by BHI (left) or BHI Z-score (right). The y-axis lists enriched KEGG pathways, and the x-axis represents the individual modules within the set. Dot size corresponds to the number of proteins from the module associated with the pathway (Count), while the color gradient represents the Benjamini-Hochberg adjusted p-value (p.adjust). The title of each panel specifies the pre-processing strategy, the module detection method and parameter settings.

### Supplementary Figure 4.5: KEGG, Krull et al. (2024), control

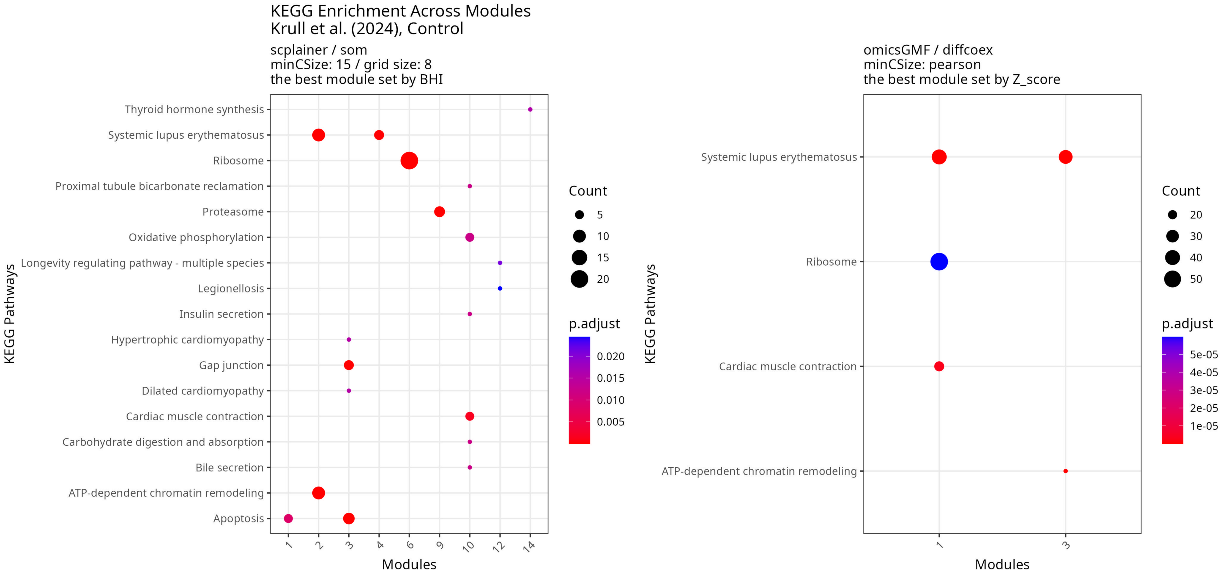

Supplementary Figure 4.5. KEGG pathway enrichment of the best-ranked module sets for the Krull et al. (2024) dataset with control non-treated cells. Dot plots display KEGG over-representation results for the best-performing module sets; ranked by BHI (left) or BHI Z-score (right). The y-axis lists enriched

KEGG pathways, and the x-axis represents the individual modules within the set. Dot size corresponds to the number of proteins from the module associated with the pathway (Count), while the color gradient represents the Benjamini-Hochberg adjusted p-value (p.adjust). The title of each panel specifies the pre-processing strategy, the module detection method and parameter settings.

#### Supplementary Figure 4.6: KEGG, Krull et al. (2024), IFN$\gamma$

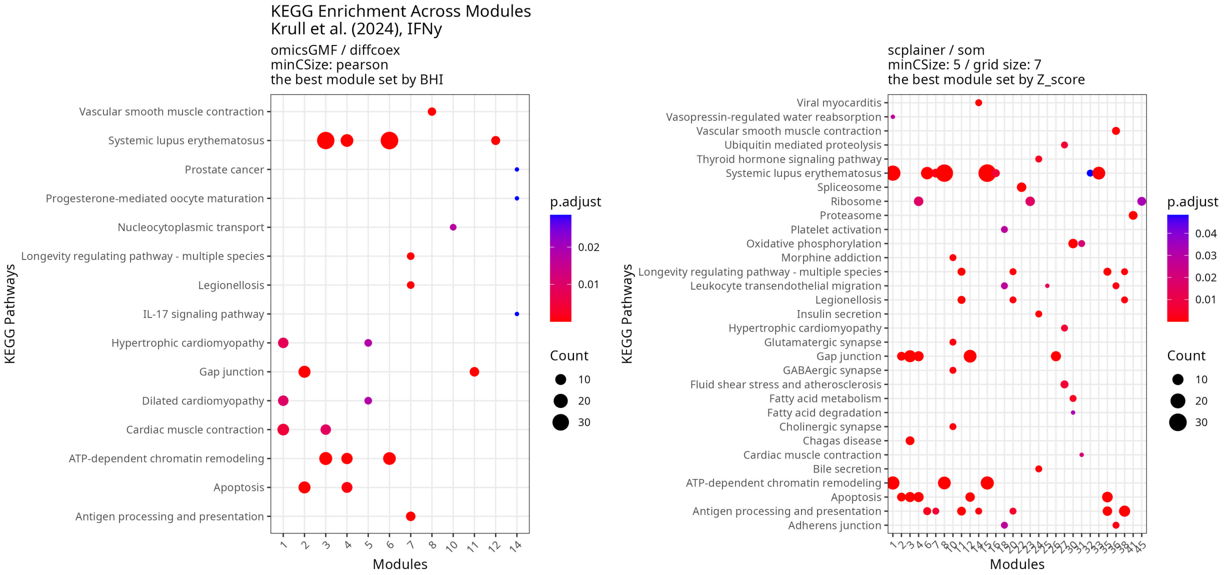

Supplementary Figure 4.6. KEGG pathway enrichment of the best-ranked module sets for the Krull et al. (2024) dataset with IFN$\gamma$ treated cells. Dot plots illustrate KEGG over-representation results for the best-performing module sets; ranked by BHI (left) or BHI Z-score (right). The y-axis lists enriched KEGG pathways, and the x-axis represents the individual modules within the set. Dot size corresponds to the number of proteins from the module associated with the pathway (Count), while the color gradient represents the Benjamini-Hochberg adjusted p-value (p.adjust). The title of each panel specifies the pre-processing strategy, the module detection method and parameter settings.

#### Supplementary Figure 4.7: KEGG, Leduc et al. (2022), melanoma

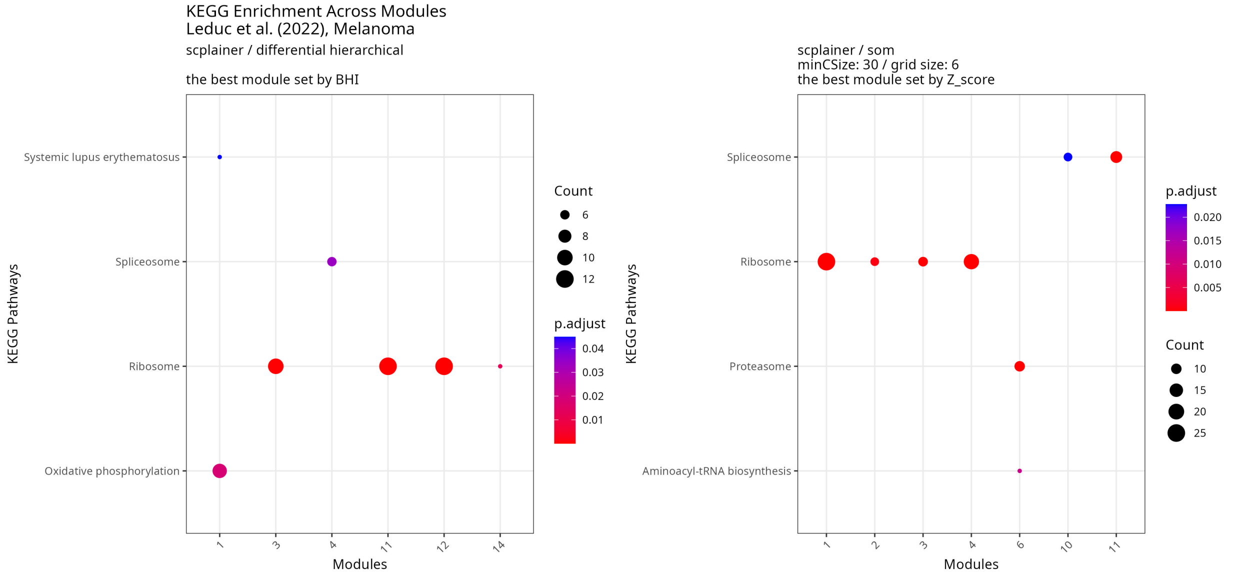

Supplementary Figure 4.7. KEGG pathway enrichment of the best-ranked module sets for the Leduc et al. (2022) dataset with melanoma cells. Dot plots illustrate KEGG over-representation results for the best-performing module sets; ranked by BHI (left) or BHI Z-score (right). The y-axis lists enriched KEGG pathways, and the x-axis represents the individual modules within the set. Dot size corresponds to the number of proteins from the module associated with the pathway (Count), while the color gradient represents the Benjamini-Hochberg adjusted p-value (p.adjust). The title of each panel specifies the pre-processing strategy, the module detection method and parameter settings.

#### Supplementary Figure 4.8: KEGG, Leduc et al. (2022), monocyte

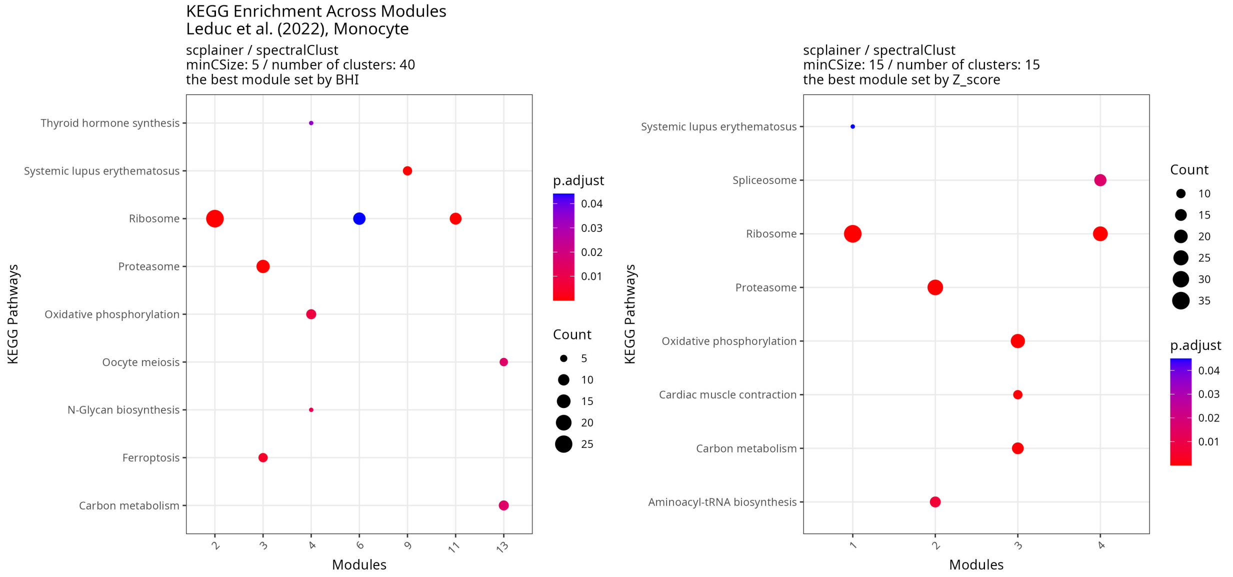

Supplementary Figure 4.8. KEGG pathway enrichment of the best-ranked module sets for the Leduc et al. (2022) dataset with monocyte cells. Dot plots illustrate KEGG over-representation results for the best-performing module sets; ranked by BHI (left) or BHI Z-score (right). The y-axis lists enriched KEGG pathways, and the x-axis represents the individual modules within the set. Dot size corresponds to the number of proteins from the module associated with the pathway (Count), while the color gradient represents the Benjamini-Hochberg adjusted p-value (p.adjust). The title of each panel specifies the pre-processing strategy, the module detection method and parameter settings.

#### Supplementary Figure 4.9: KEGG, Schoof et al. (2021), CD38+

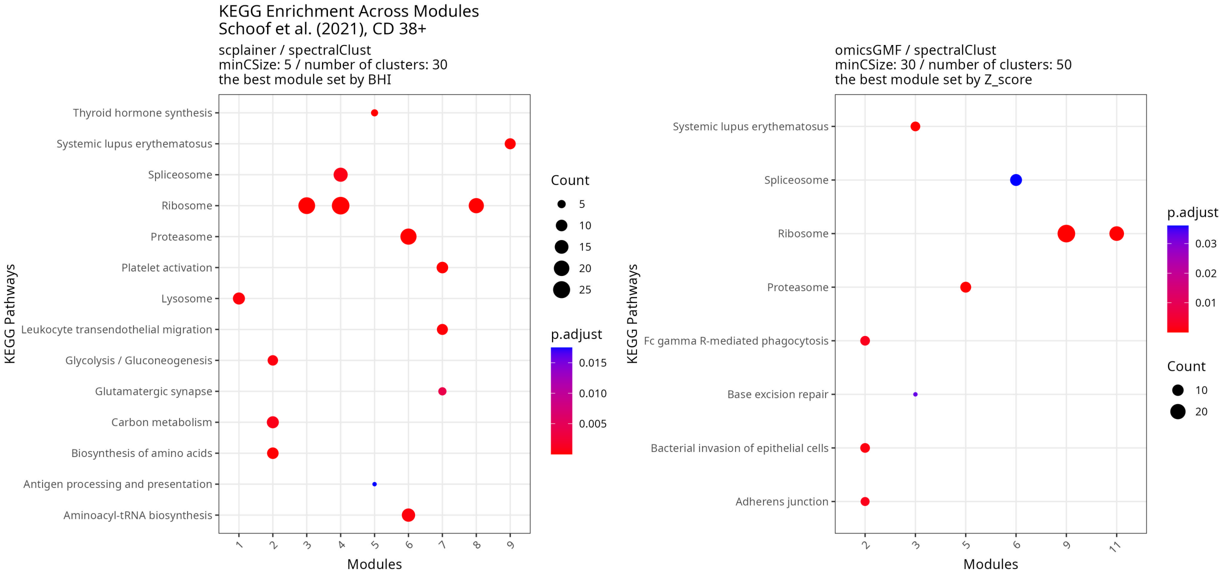

Supplementary Figure 4.9. KEGG pathway enrichment of the best-ranked module sets for the Schoof et al. (2021) dataset with CD38+ cells. Dot plots illustrate KEGG over-representation results for the best-performing module sets; ranked by BHI (left) or BHI Z-score (right). The y-axis lists enriched KEGG pathways, and the x-axis represents the individual modules within the set. Dot size corresponds to the number of proteins from the module associated with the pathway (Count), while the color gradient represents the Benjamini-Hochberg adjusted p-value (p.adjust). The title of each panel specifies the pre-processing strategy, the module detection method and parameter settings.

#### Supplementary Figure 4.10: KEGG, Schoof et al. (2021), LSC

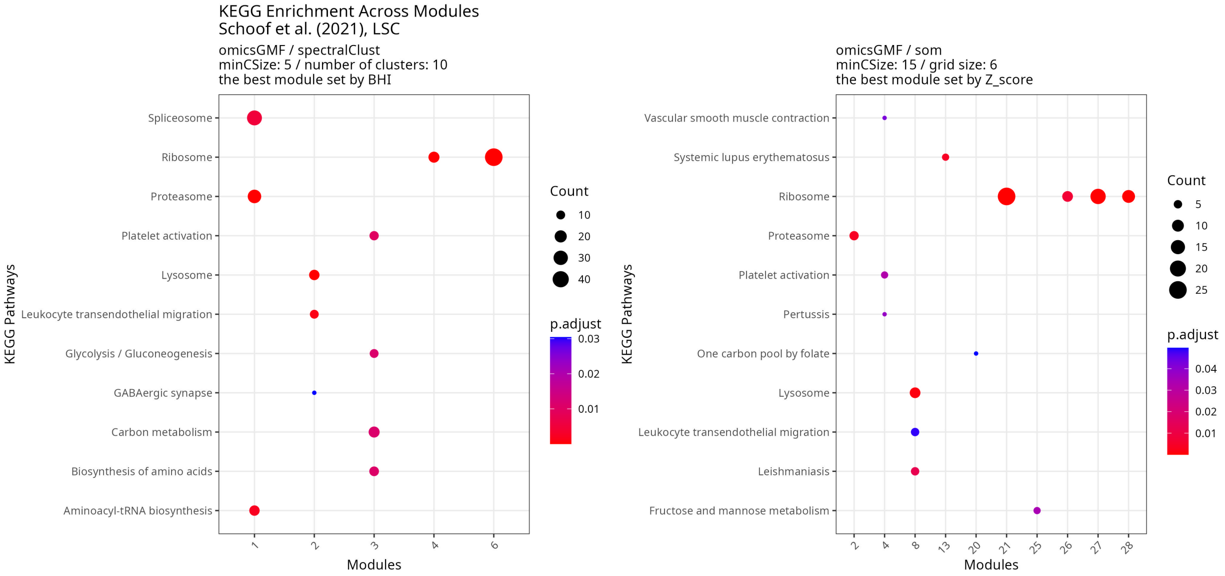

Supplementary Figure 4.10. KEGG pathway enrichment of the best-ranked module sets for the Schoof et al. (2021) dataset with leukemic stem cells. Dot plots illustrate KEGG over-representation results for the best-performing module sets; ranked by BHI (left) or BHI Z-score (right). The y-axis lists enriched KEGG pathways, and the x-axis represents the individual modules within the set. Dot size corresponds to the number of proteins from the module associated with the pathway (Count), while the color gradient represents the Benjamini-Hochberg adjusted p-value (p.adjust). The title of each panel specifies the pre-processing strategy, the module detection method and parameter settings.

#### Supplementary Figure 4.11: KEGG, Specht et al. (2021), macrophage

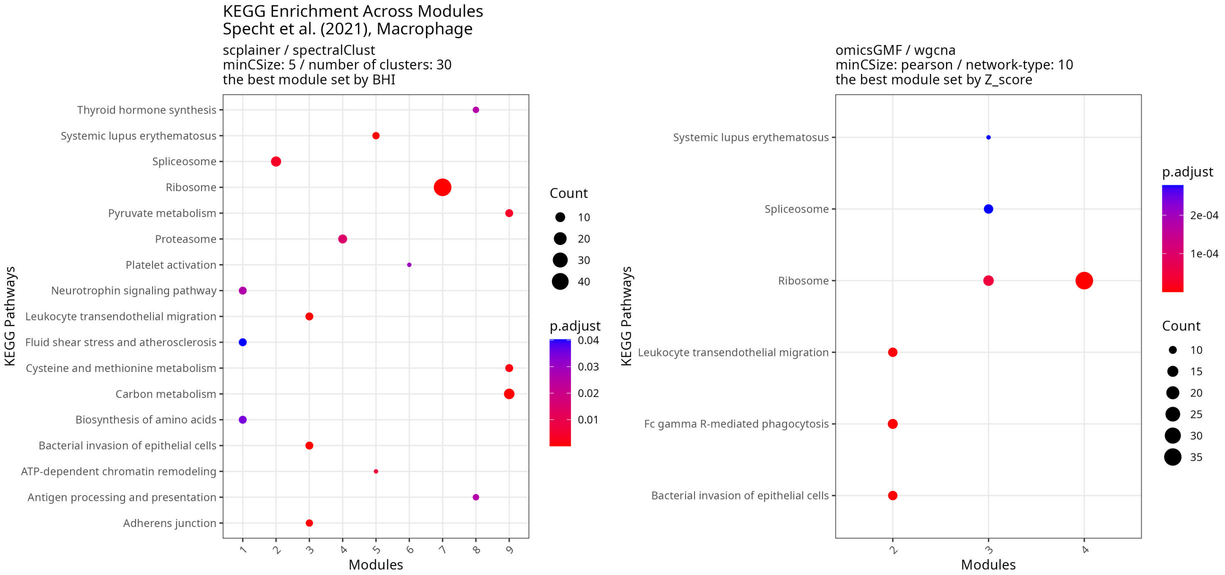

Supplementary Figure 4.11. KEGG pathway enrichment of the best-ranked module sets for the Specht et al. (2021) dataset with macrophage cells. Dot plots illustrate KEGG over-representation results for the best-performing module sets; ranked by BHI (left) or BHI Z-score (right). The y-axis lists enriched

KEGG pathways, and the x-axis represents the individual modules within the set. Dot size corresponds to the number of proteins from the module associated with the pathway (Count), while the color gradient represents the Benjamini-Hochberg adjusted p-value (p.adjust). The title of each panel specifies the pre-processing strategy, the module detection method and parameter settings.

#### Supplementary Figure 4.12: KEGG, Specht et al. (2021), monocyte

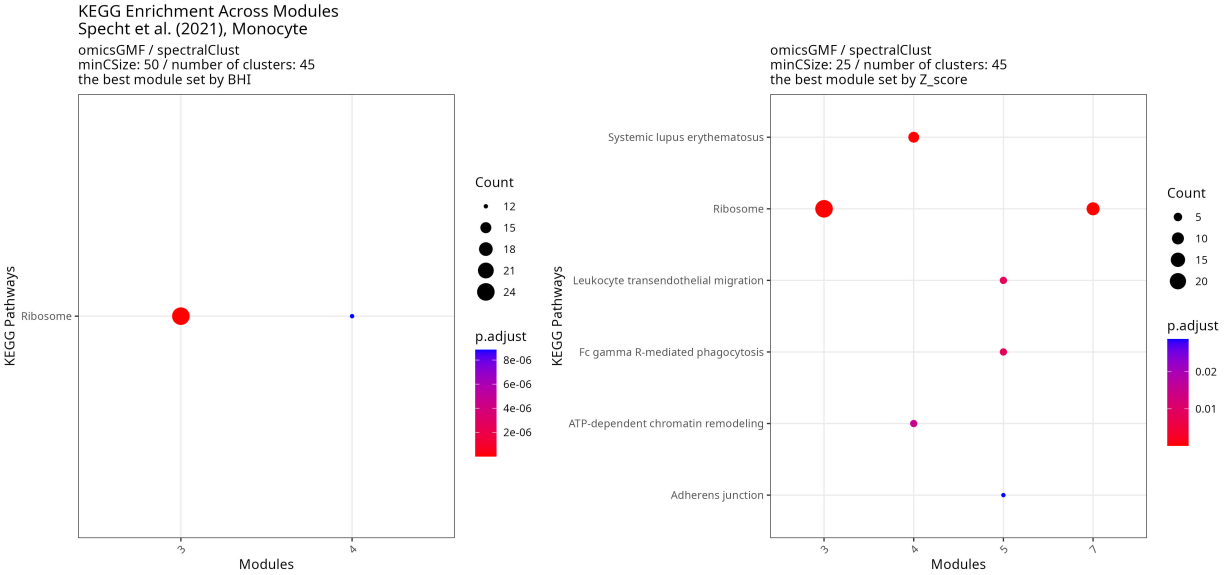

Supplementary Figure 4.12. KEGG pathway enrichment of the best-ranked module sets for the Specht et al. (2021) dataset with monocyte cells. Dot plots illustrate KEGG over-representation results for the best-performing module sets; ranked by BHI (left) or BHI Z-score (right). The y-axis lists enriched KEGG pathways, and the x-axis represents the individual modules within the set. Dot size corresponds to the number of proteins from the module associated with the pathway (Count), while the color gradient represents the Benjamini-Hochberg adjusted p-value (p.adjust). The title of each panel specifies the pre-processing strategy, the module detection method and parameter settings.

#### Supplementary Figure 4.13: KEGG, Woo et al. (2022), control

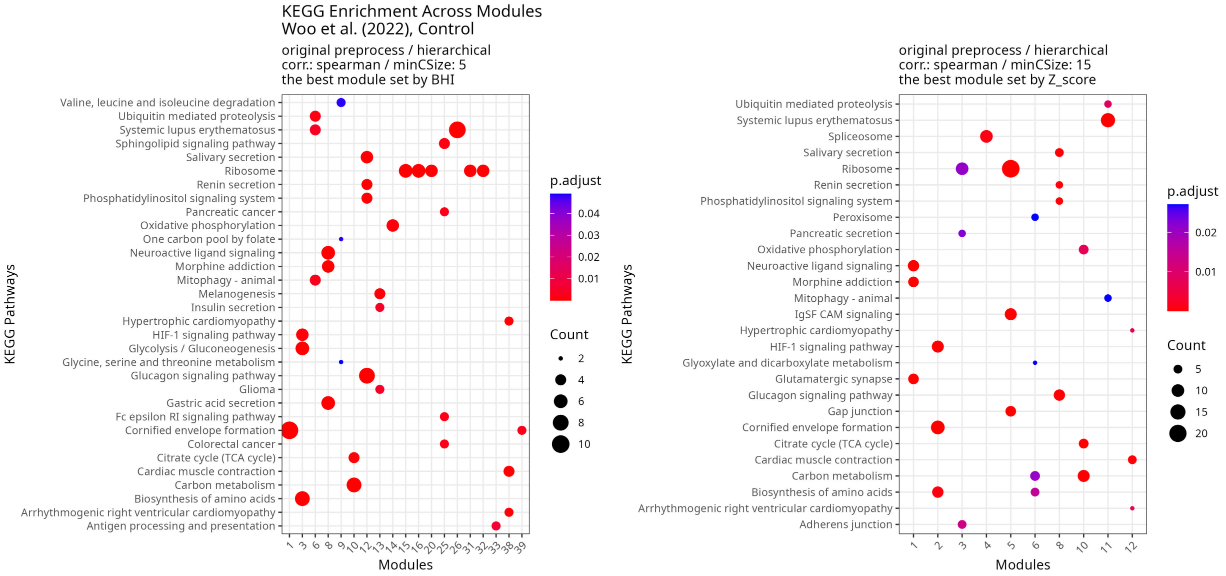

Supplementary Figure 4.13. KEGG pathway enrichment of the best-ranked module sets for the Woo et al. (2022) dataset with control non-treated cells. Dot plots illustrate KEGG over-representation results for the best-performing module sets; ranked by BHI (left) or BHI Z-score (right). The y-axis lists enriched KEGG pathways, and the x-axis represents the individual modules within the set. Dot size corresponds to the number of proteins from the module associated with the pathway (Count), while the color gradient represents the Benjamini-Hochberg adjusted p-value (p.adjust). The title of each panel specifies the preprocessing strategy, the module detection method and parameter settings.

#### Supplementary Figure 4.14: KEGG, Woo et al. (2022), LPS48

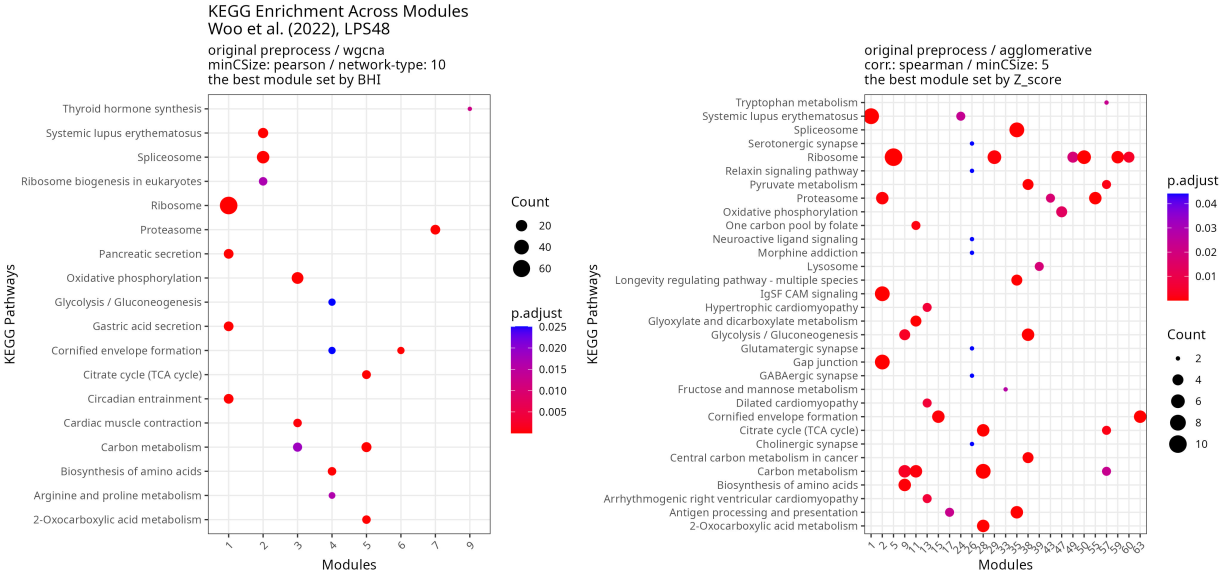

Supplementary Figure 4.14. KEGG pathway enrichment of the best-ranked module sets for the Woo et al. (2022) dataset with 48 hours LPS treated cells. Dot plots illustrate KEGG over-representation results for the best-performing module sets; ranked by BHI (left) or BHI Z-score (right). The y-axis lists enriched

KEGG pathways, and the x-axis represents the individual modules within the set. Dot size corresponds to the number of proteins from the module associated with the pathway (Count), while the color gradient represents the Benjamini-Hochberg adjusted p-value (p.adjust). The title of each panel specifies the pre-processing strategy, the module detection method and parameter settings.

#### Supplementary Figure 4.15: GO Cellular Compartment, Derks et al. (2023), melanoma

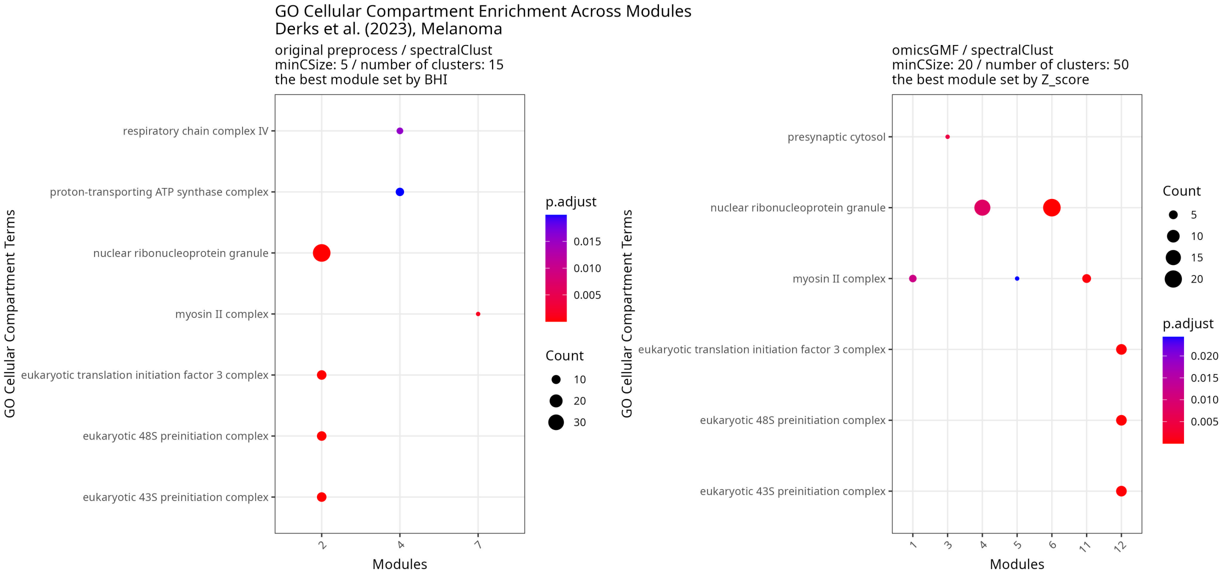

Supplementary Figure 4.15. GO Cellular Compartment enrichment of the best-ranked module sets for the Derks et al. (2023) dataset with melanoma cell type. Dot plots illustrate GO over-representation results for the best-performing module sets; ranked by BHI (left) or BHI Z-score (right). The y-axis lists enriched GO terms, and the x-axis represents the individual modules within the set. Dot size corresponds to the number of proteins from the module associated with the term (Count), while the color gradient represents the Benjamini-Hochberg adjusted p-value (p.adjust). The title of each panel specifies the pre-processing strategy, the module detection method and parameter settings.

#### Supplementary Figure 4.16: GO Cellular Compartment, Derks et al. (2023), U937

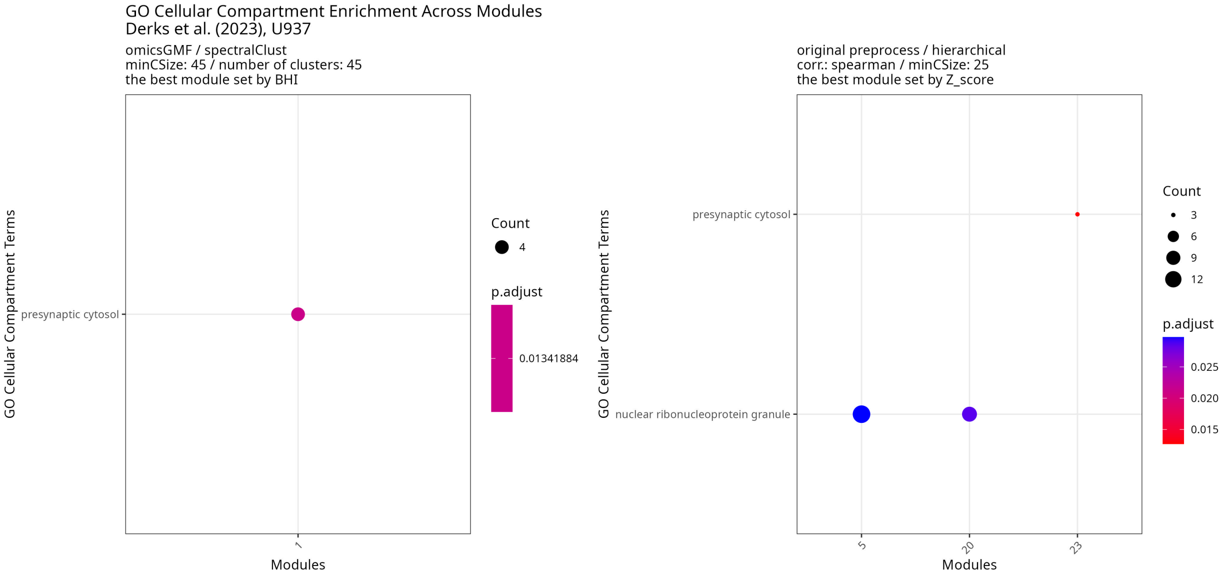

Supplementary Figure 4.16. GO Cellular Compartment enrichment of the best-ranked module sets for the Derks et al. (2023) dataset with U937 cell type. Dot plots illustrate GO over-representation results for the best-performing module sets; ranked by BHI (left) or BHI Z-score (right). The y-axis lists enriched GO terms, and the x-axis represents the individual modules within the set. Dot size corresponds to the number of proteins from the module associated with the term (Count), while the color gradient represents the Benjamini-Hochberg adjusted p-value (p.adjust). The title of each panel specifies the pre-processing strategy, the module detection method and parameter settings.

#### Supplementary Figure 4.17: GO Cellular Compartment, Khan et al. (2025), day 0

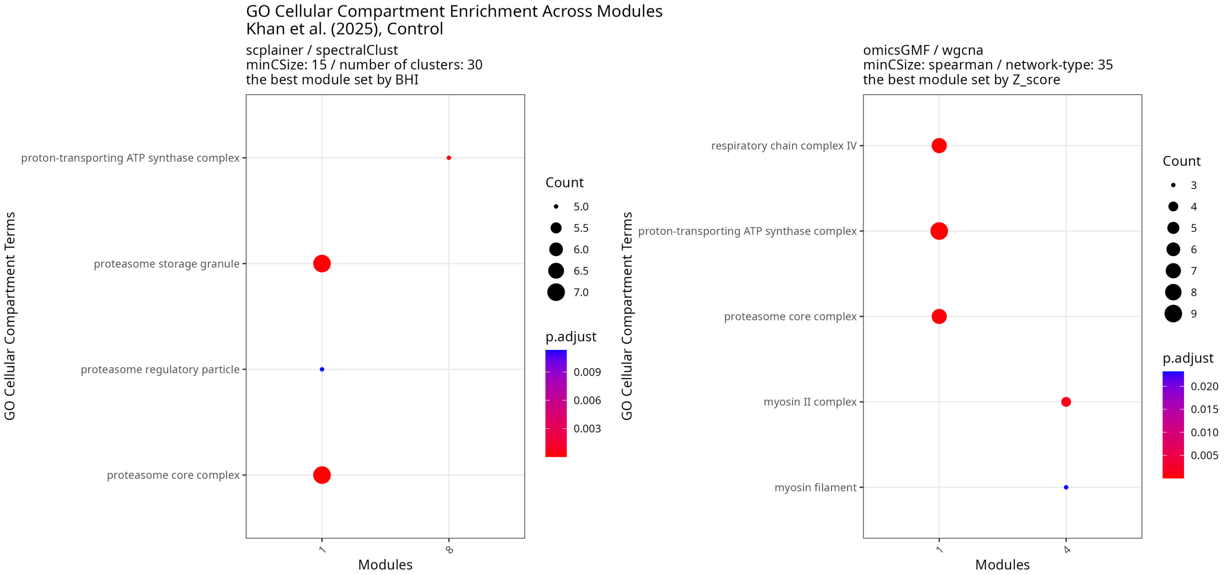

Supplementary Figure 4.17. GO Cellular Compartment enrichment of the best-ranked module sets for the Khan et al. (2025) dataset with control non-treated cells. Dot plots illustrate GO over-representation results for the best-performing module sets; ranked by BHI (left) or BHI Z-score (right). The y-axis lists enriched

GO terms, and the x-axis represents the individual modules within the set. Dot size corresponds to the number of proteins from the module associated with the term (Count), while the color gradient represents the Benjamini-Hochberg adjusted p-value (p.adjust). The title of each panel specifies the pre-processing strategy, the module detection method and parameter settings.

#### Supplementary Figure 4.18: GO Cellular Compartment, Khan et al. (2025), day 9

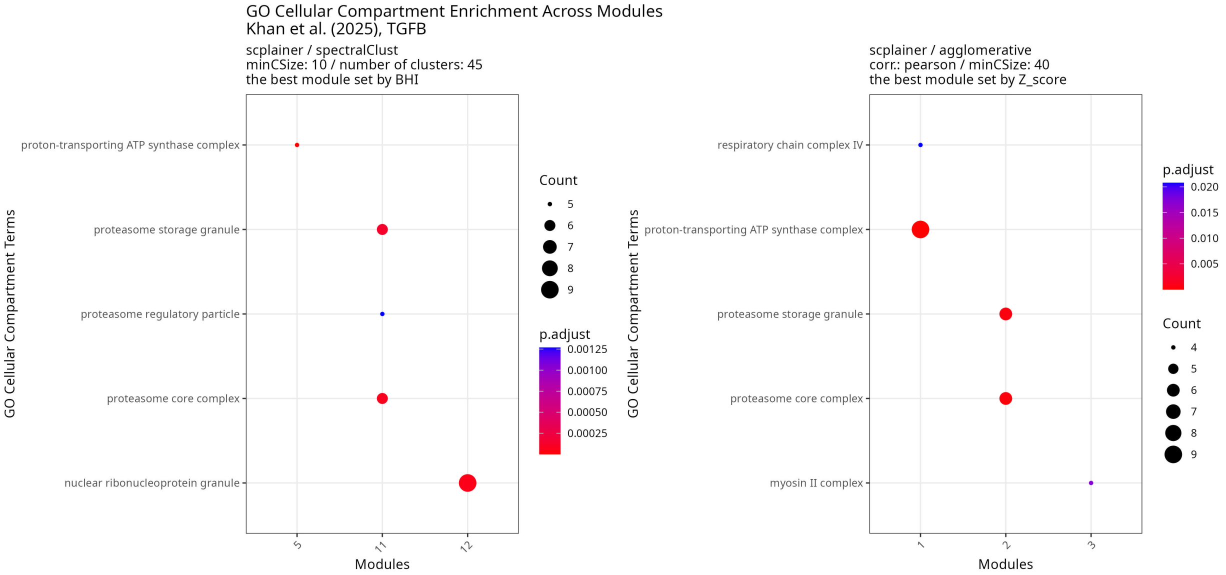

Supplementary Figure 4.18. GO Cellular Compartment enrichment of the best-ranked module sets for the Khan et al. (2025) dataset with 9 days treated cells. Dot plots illustrate GO over-representation results for the best-performing module sets; ranked by BHI (left) or BHI Z-score (right). The y-axis lists enriched GO terms, and the x-axis represents the individual modules within the set. Dot size corresponds to the number of proteins from the module associated with the term (Count), while the color gradient represents the Benjamini-Hochberg adjusted p-value (p.adjust). The title of each panel specifies the pre-processing strategy, the module detection method and parameter settings.

#### Supplementary Figure 4.19: GO Cellular Compartment, Krull et al. (2024), control

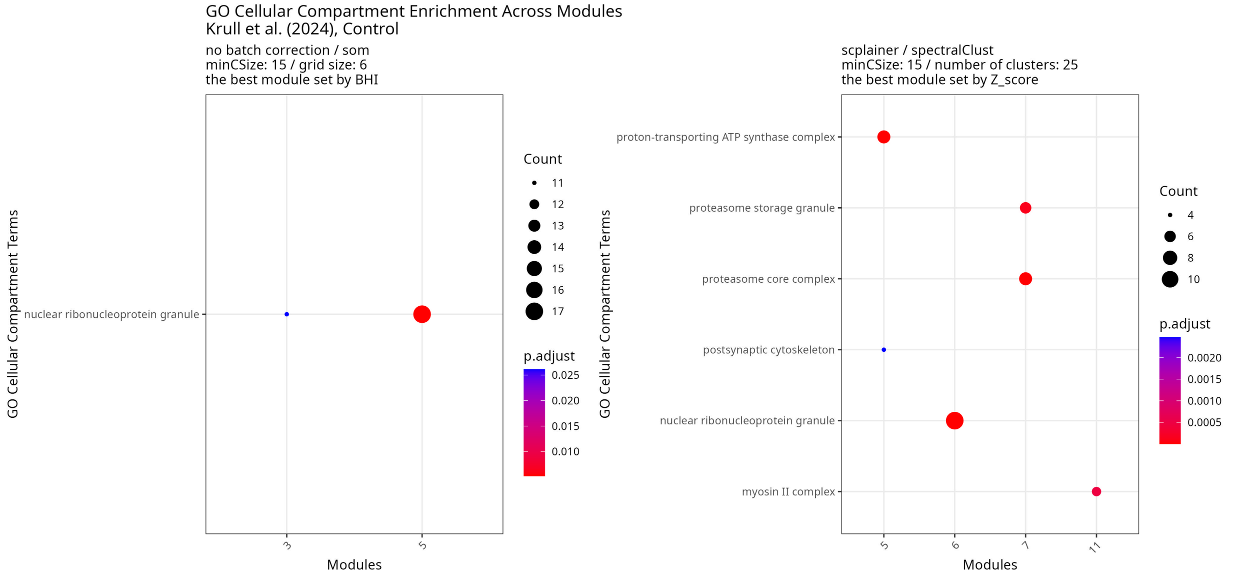

Supplementary Figure 4.19. GO Cellular Compartment enrichment of the best-ranked module sets for the Krull et al. (2024) dataset with control non-treated cells. Dot plots display GO over-representation results for the best-performing module sets; ranked by BHI (left) or BHI Z-score (right). The y-axis lists enriched GO terms, and the x-axis represents the individual modules within the set. Dot size corresponds to the number of proteins from the module associated with the term (Count), while the color gradient represents the Benjamini-Hochberg adjusted p-value (p.adjust). The title of each panel specifies the pre-processing strategy, the module detection method and parameter settings.

#### Supplementary Figure 4.20: GO Cellular Compartment, Krull et al. (2024), IFN$\gamma$

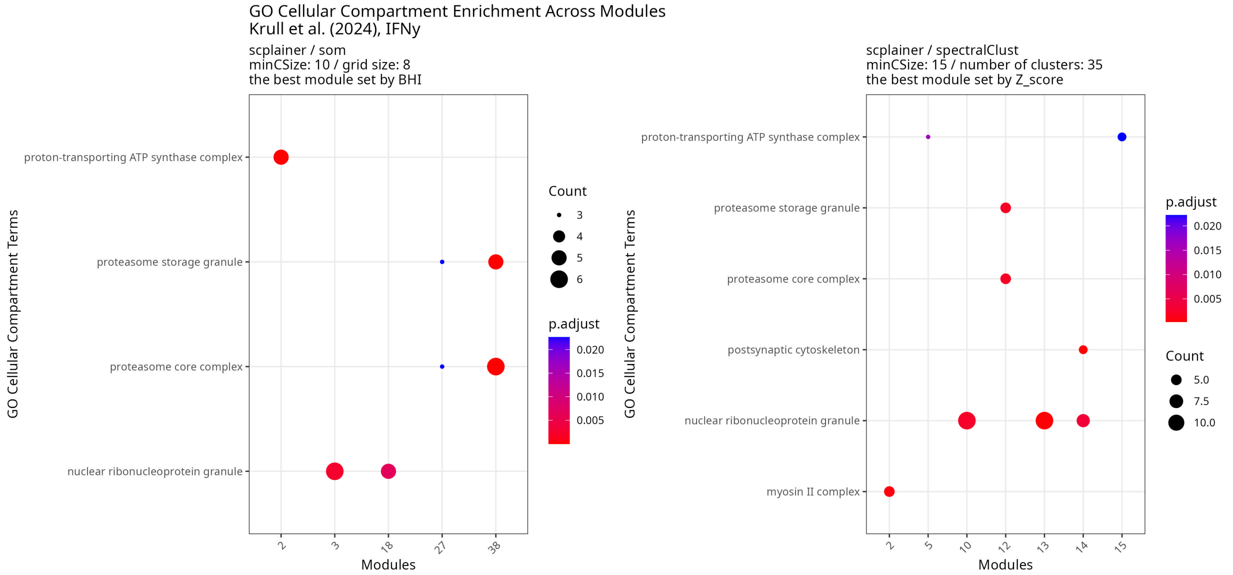

Supplementary Figure 4.20. GO Cellular Compartment enrichment of the best-ranked module sets for the Krull et al. (2024) dataset with IFN$\gamma$ treated cells. Dot plots illustrate GO over-representation results for the best-performing module sets; ranked by BHI (left) or BHI Z-score (right). The y-axis lists enriched

GO terms, and the x-axis represents the individual modules within the set. Dot size corresponds to the number of proteins from the module associated with the term (Count), while the color gradient represents the Benjamini-Hochberg adjusted p-value (p.adjust). The title of each panel specifies the pre-processing strategy, the module detection method and parameter settings.

#### Supplementary Figure 4.21: GO Cellular Compartment, Leduc et al. (2022), melanoma

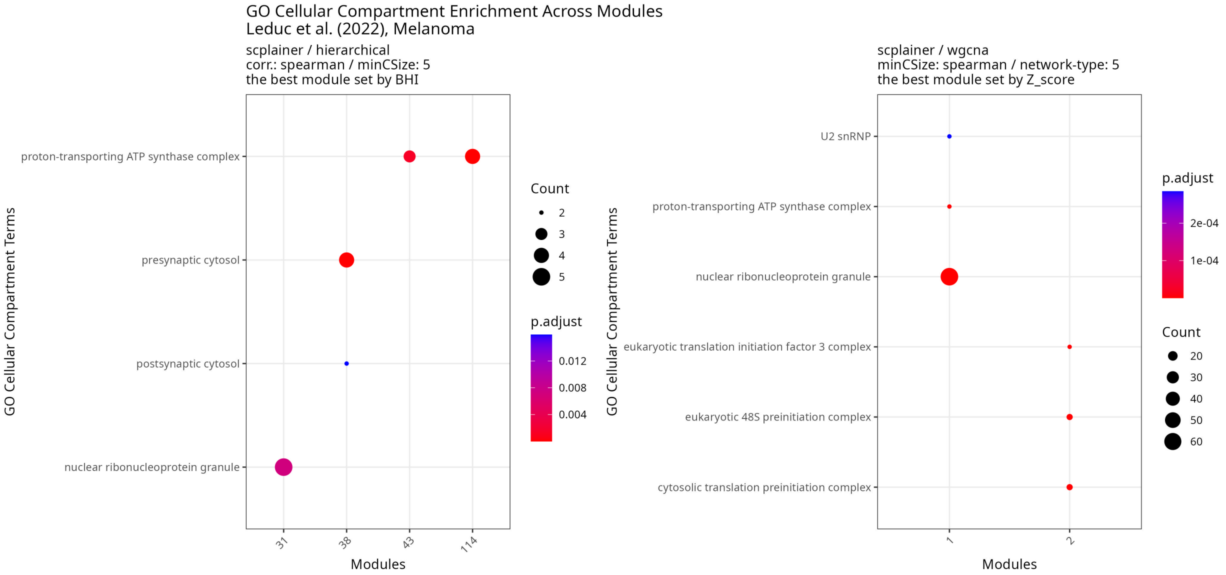

Supplementary Figure 4.21. GO Cellular Compartment enrichment of the best-ranked module sets for the Leduc et al. (2022) dataset with melanoma cells. Dot plots illustrate GO over-representation results for the best-performing module sets; ranked by BHI (left) or BHI Z-score (right). The y-axis lists enriched GO terms, and the x-axis represents the individual modules within the set. Dot size corresponds to the number of proteins from the module associated with the term (Count), while the color gradient represents the Benjamini-Hochberg adjusted p-value (p.adjust). The title of each panel specifies the pre-processing strategy, the module detection method and parameter settings.

#### Supplementary Figure 4.22: GO Cellular Compartment, Leduc et al. (2022), monocyte

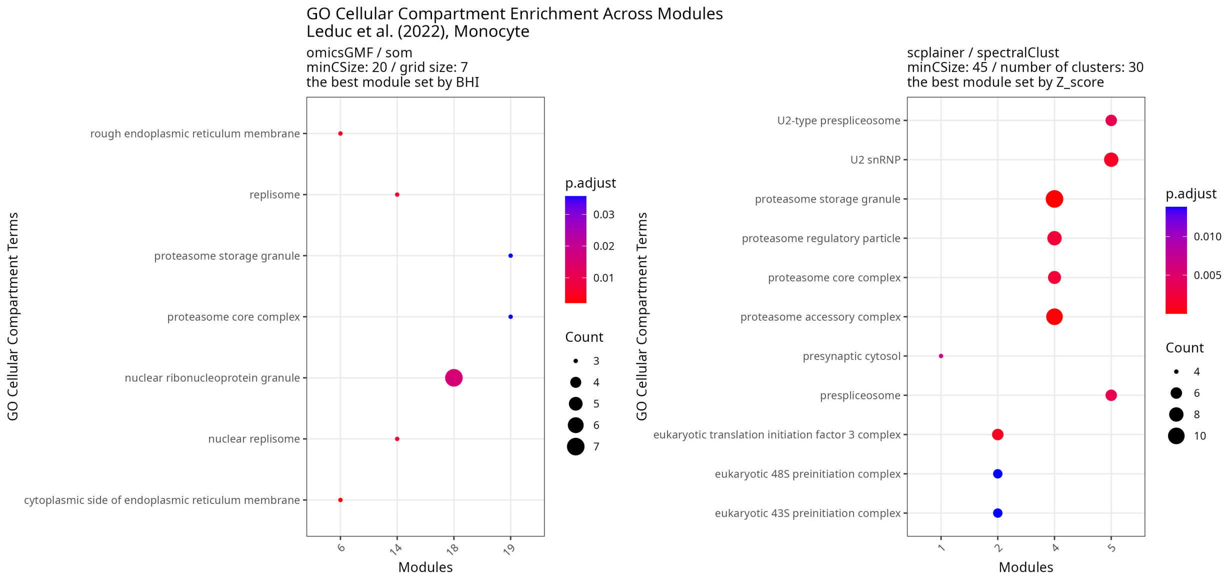

Supplementary Figure 4.22. GO Cellular Compartment enrichment of the best-ranked module sets for the Leduc et al. (2022) dataset with monocyte cells. Dot plots illustrate GO over-representation results for the best-performing module sets; ranked by BHI (left) or BHI Z-score (right). The y-axis lists enriched GO terms, and the x-axis represents the individual modules within the set. Dot size corresponds to the number of proteins from the module associated with the term (Count), while the color gradient represents the Benjamini-Hochberg adjusted p-value (p.adjust). The title of each panel specifies the pre-processing strategy, the module detection method and parameter settings.

#### Supplementary Figure 4.23: GO Cellular Compartment, Schoof et al. (2021), CD38+

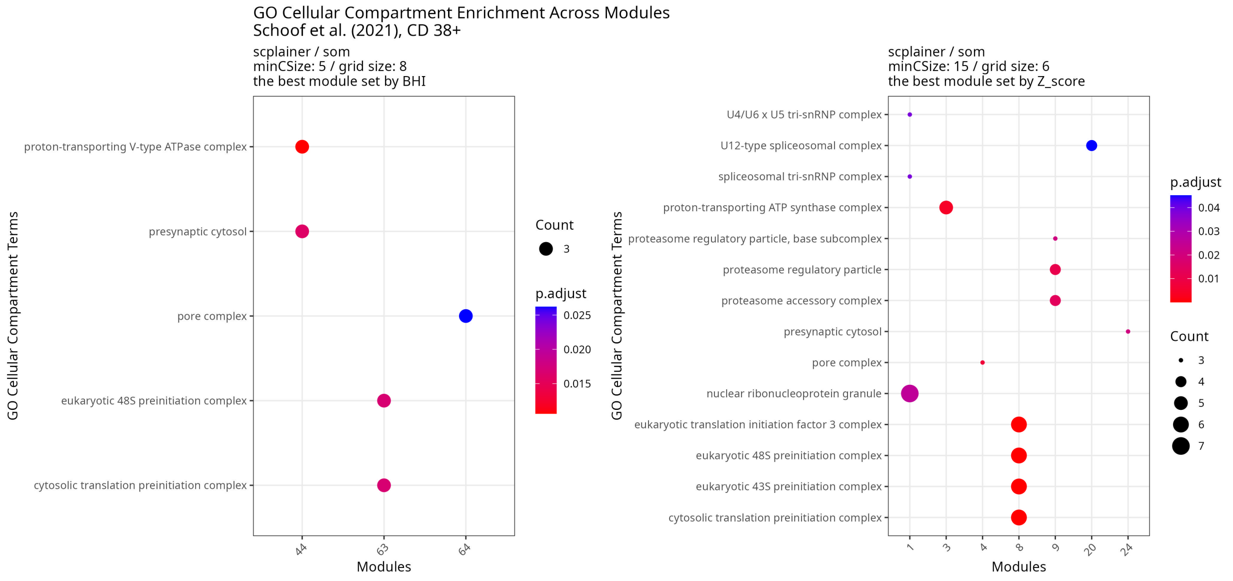

Supplementary Figure 4.23. GO Cellular Compartment enrichment of the best-ranked module sets for the Schoof et al. (2021) dataset with CD38+ cells. Dot plots illustrate GO over-representation results for the best-performing module sets; ranked by BHI (left) or BHI Z-score (right). The y-axis lists enriched

GO terms, and the x-axis represents the individual modules within the set. Dot size corresponds to the number of proteins from the module associated with the term (Count), while the color gradient represents the Benjamini-Hochberg adjusted p-value (p.adjust). The title of each panel specifies the pre-processing strategy, the module detection method and parameter settings.

#### Supplementary Figure 4.24: GO Cellular Compartment, Schoof et al. (2021), LSC

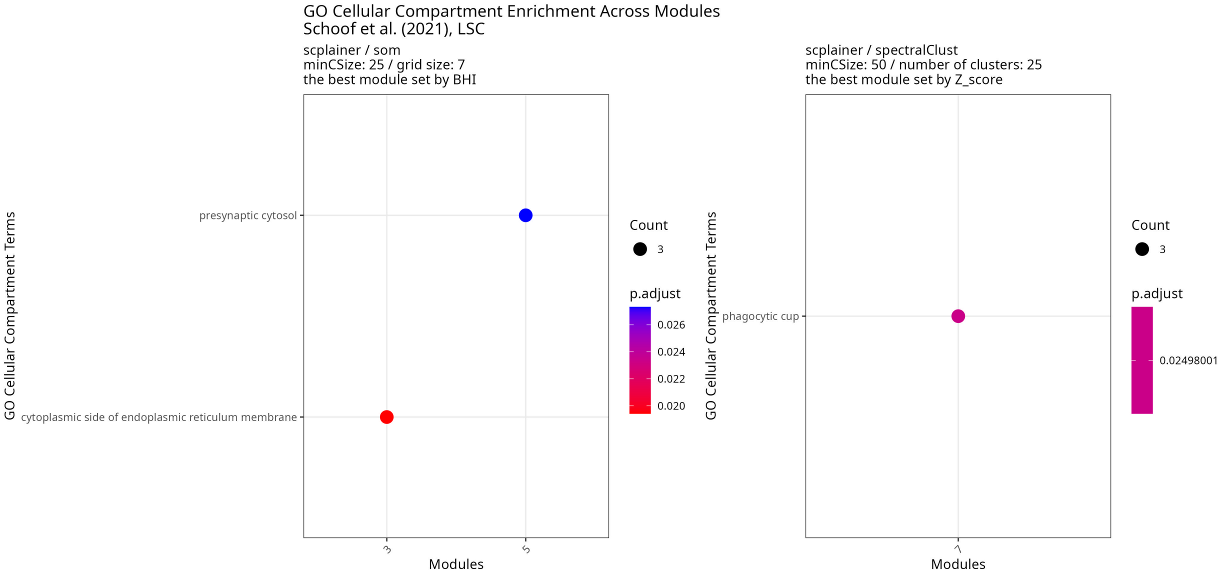

Supplementary Figure 4.24. GO Cellular Compartment enrichment of the best-ranked module sets for the Schoof et al. (2021) dataset with leukemic stem cells. Dot plots illustrate GO over-representation results for the best-performing module sets; ranked by BHI (left) or BHI Z-score (right). The y-axis lists enriched GO terms, and the x-axis represents the individual modules within the set. Dot size corresponds to the number of proteins from the module associated with the term (Count), while the color gradient represents the Benjamini-Hochberg adjusted p-value (p.adjust). The title of each panel specifies the pre-processing strategy, the module detection method and parameter settings.

#### Supplementary Figure 4.25: GO Cellular Compartment, Specht et al. (2021), macrophage

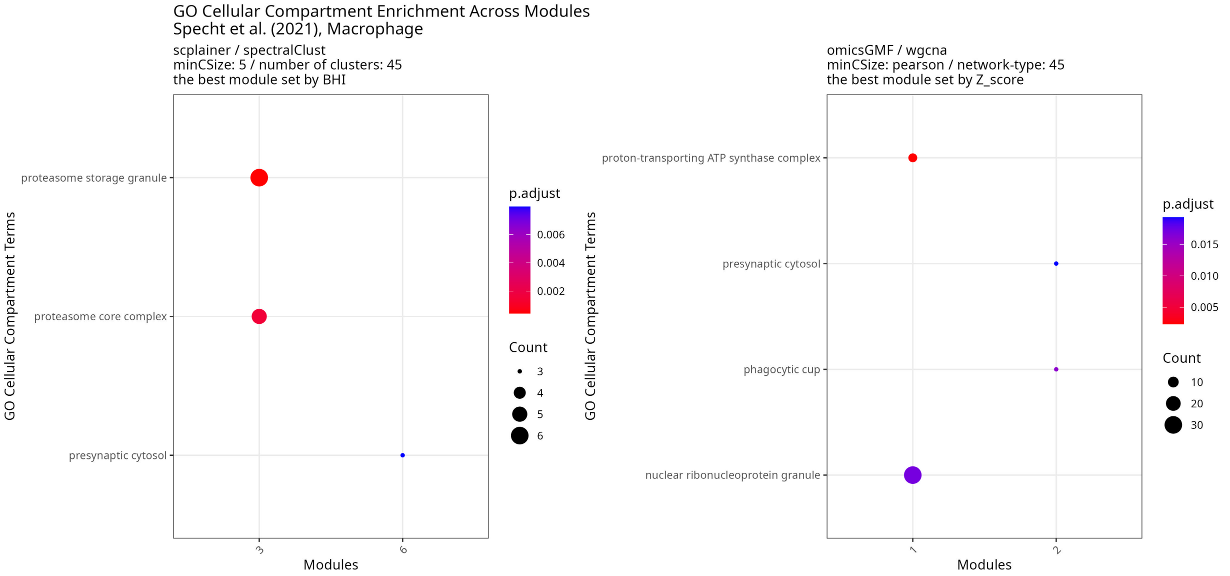

Supplementary Figure 4.25. GO Cellular Compartment enrichment of the best-ranked module sets for the Specht et al. (2021) dataset with macrophage cells. Dot plots illustrate GO over-representation results for the best-performing module sets; ranked by BHI (left) or BHI Z-score (right). The y-axis lists enriched GO terms, and the x-axis represents the individual modules within the set. Dot size corresponds to the number of proteins from the module associated with the term (Count), while the color gradient represents the Benjamini-Hochberg adjusted p-value (p.adjust). The title of each panel specifies the pre-processing strategy, the module detection method and parameter settings.

#### Supplementary Figure 4.26: GO Cellular Compartment, Specht et al. (2021), monocyte

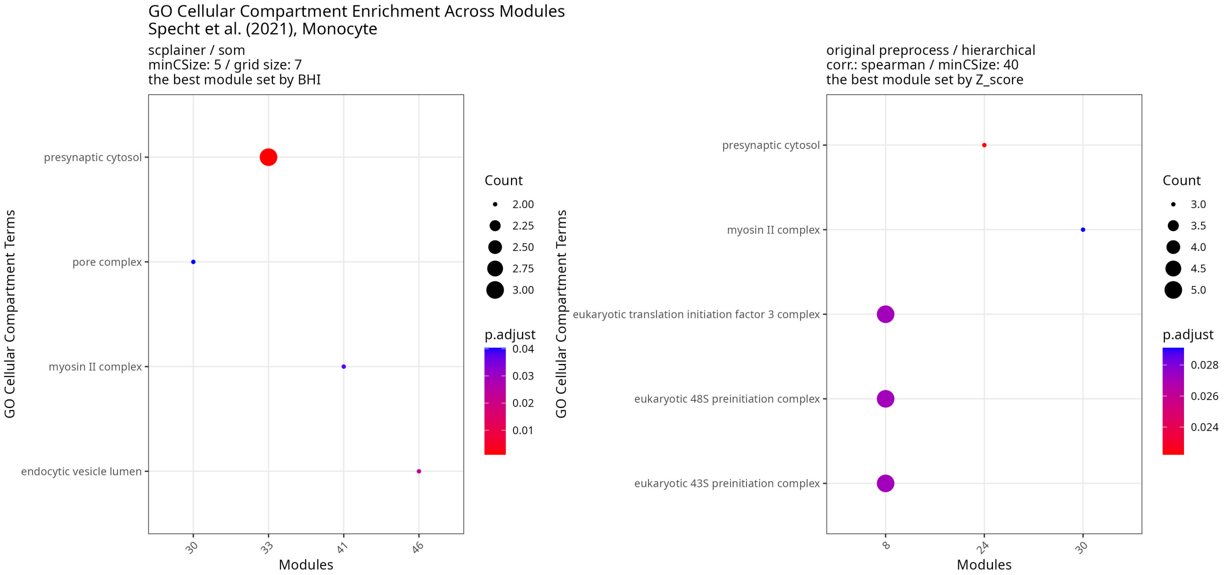

Supplementary Figure 4.26. GO Cellular Compartment enrichment of the best-ranked module sets for the Specht et al. (2021) dataset with monocyte cells. Dot plots illustrate GO over-representation results for the best-performing module sets; ranked by BHI (left) or BHI Z-score (right). The y-axis lists enriched

GO terms, and the x-axis represents the individual modules within the set. Dot size corresponds to the number of proteins from the module associated with the term (Count), while the color gradient represents the Benjamini-Hochberg adjusted p-value (p.adjust). The title of each panel specifies the pre-processing strategy, the module detection method and parameter settings.

#### Supplementary Figure 4.27: GO Cellular Compartment, Woo et al. (2022), control

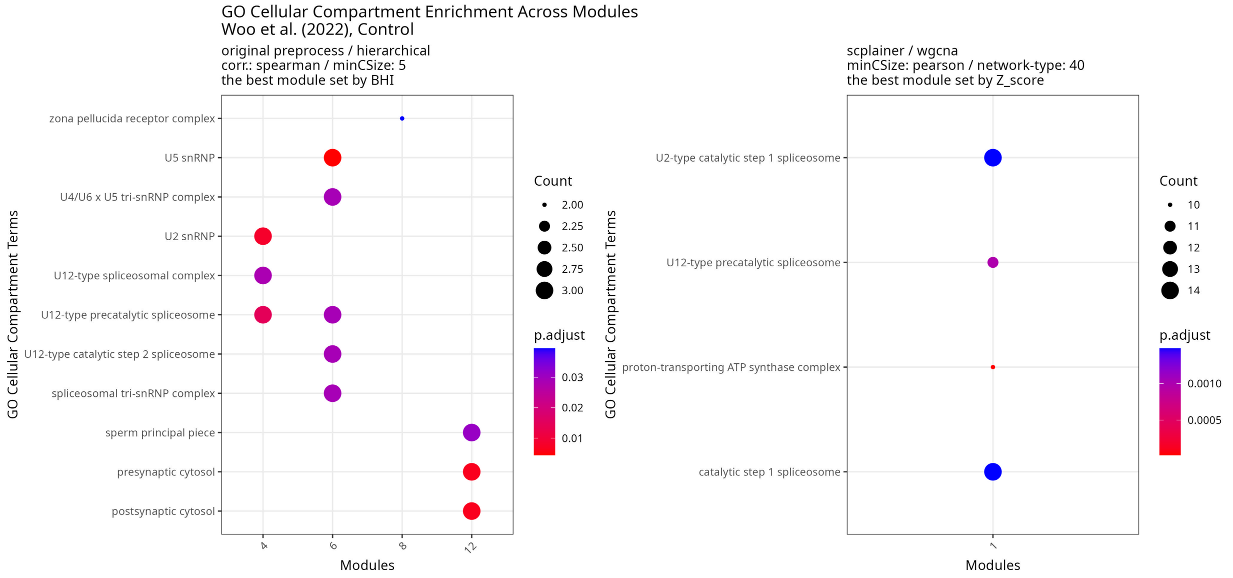

Supplementary Figure 4.27. GO Cellular Compartment enrichment of the best-ranked module sets for the Woo et al. (2022) dataset with control non-treated cells. Dot plots illustrate GO over-representation results for the best-performing module sets; ranked by BHI (left) or BHI Z-score (right). The y-axis lists enriched GO terms, and the x-axis represents the individual modules within the set. Dot size corresponds to the number of proteins from the module associated with the term (Count), while the color gradient represents the Benjamini-Hochberg adjusted p-value (p.adjust). The title of each panel specifies the pre-processing strategy, the module detection method and parameter settings.

#### Supplementary Figure 4.28: GO Cellular Compartment, Woo et al. (2022), LPS48

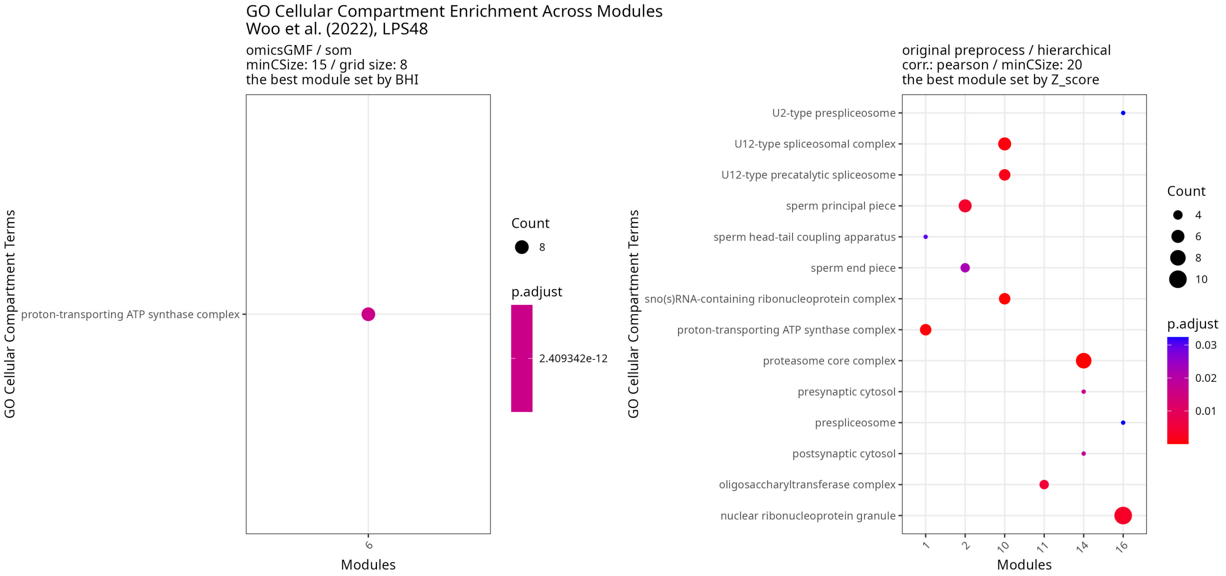

Supplementary Figure 4.28. GO Cellular Compartment enrichment of the best-ranked module sets for the Woo et al. (2022) dataset with 48 hours LPS treated cells. Dot plots illustrate GO over-representation results for the best-performing module sets; ranked by BHI (left) or BHI Z-score (right). The y-axis lists enriched GO terms, and the x-axis represents the individual modules within the set. Dot size corresponds to the number of proteins from the module associated with the term (Count), while the color gradient represents the Benjamini-Hochberg adjusted p-value (p.adjust). The title of each panel specifies the pre-processing strategy, the module detection method and parameter settings.

#### Supplementary Figure 4.29: GO Molecular Function, Derks et al. (2023), melanoma

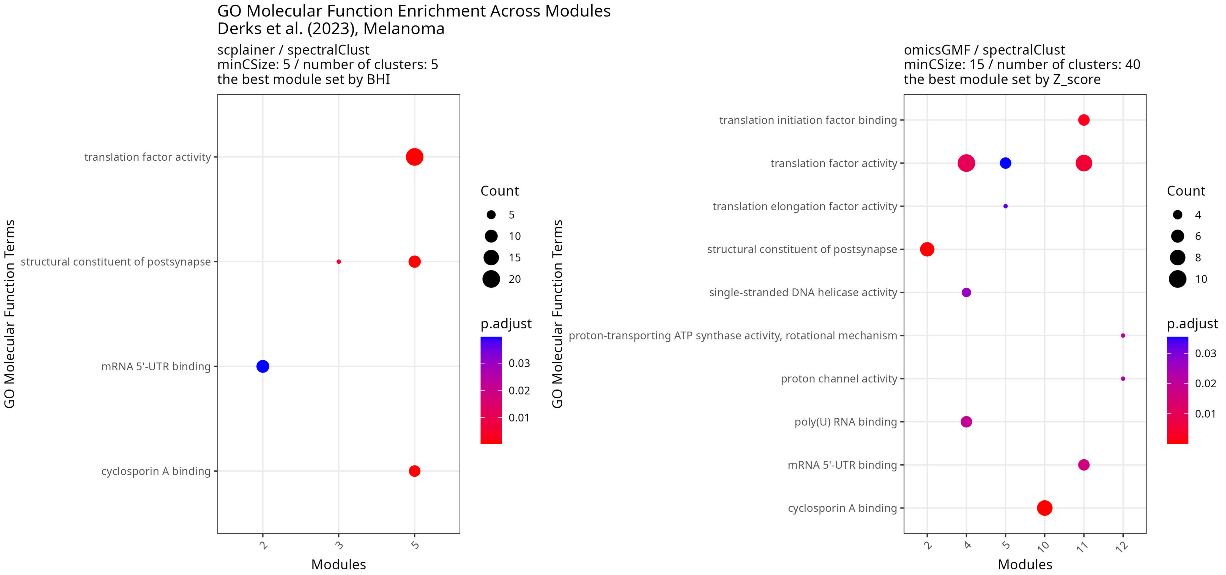

Supplementary Figure 4.29. GO Molecular Function enrichment of the best-ranked module sets for the Derks et al. (2023) dataset with melanoma cell type. Dot plots illustrate GO over-representation results for the best-performing module sets; ranked by BHI (left) or BHI Z-score (right). The y-axis lists enriched

GO terms, and the x-axis represents the individual modules within the set. Dot size corresponds to the number of proteins from the module associated with the term (Count), while the color gradient represents the Benjamini-Hochberg adjusted p-value (p.adjust). The title of each panel specifies the pre-processing strategy, the module detection method and parameter settings.

#### Supplementary Figure 4.30: GO Molecular Function, Derks et al. (2023), U937

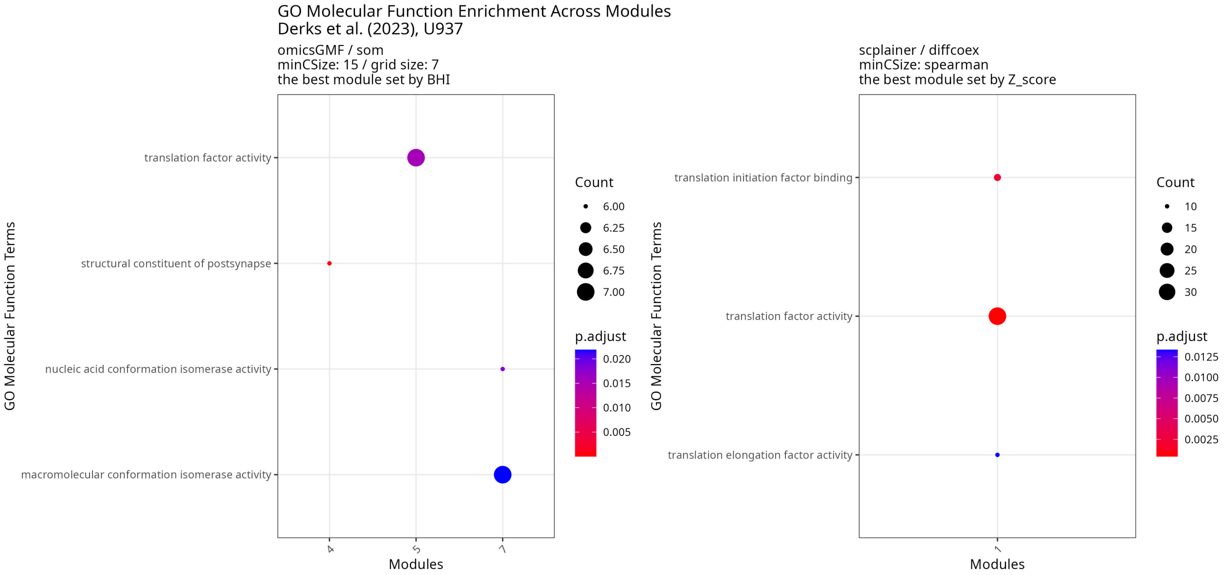

Supplementary Figure 4.30. GO Molecular Function enrichment of the best-ranked module sets for the Derks et al. (2023) dataset with U937 cell type. Dot plots illustrate GO over-representation results for the best-performing module sets; ranked by BHI (left) or BHI Z-score (right). The y-axis lists enriched GO terms, and the x-axis represents the individual modules within the set. Dot size corresponds to the number of proteins from the module associated with the term (Count), while the color gradient represents the Benjamini-Hochberg adjusted p-value (p.adjust). The title of each panel specifies the pre-processing strategy, the module detection method and parameter settings.

### Supplementary Figure 4.31: GO Molecular Function, Khan et al. (2025), day 0

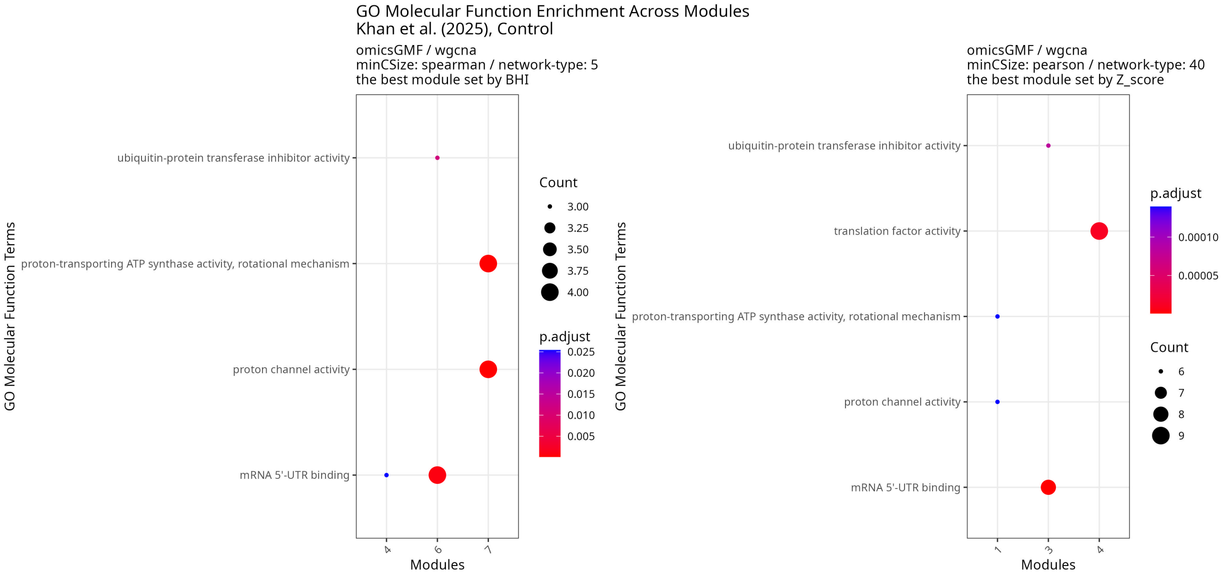

Supplementary Figure 4.31. GO Molecular Function enrichment of the best-ranked module sets for the Khan et al. (2025) dataset with control non-treated cells. Dot plots illustrate GO over-representation results for the best-performing module sets; ranked by BHI (left) or BHI Z-score (right). The y-axis lists enriched GO terms, and the x-axis represents the individual modules within the set. Dot size corresponds to the number of proteins from the module associated with the term (Count), while the color gradient represents the Benjamini-Hochberg adjusted p-value (p.adjust). The title of each panel specifies the pre-processing strategy, the module detection method and parameter settings.

### Supplementary Figure 4.32: GO Molecular Function, Khan et al. (2025), day 9

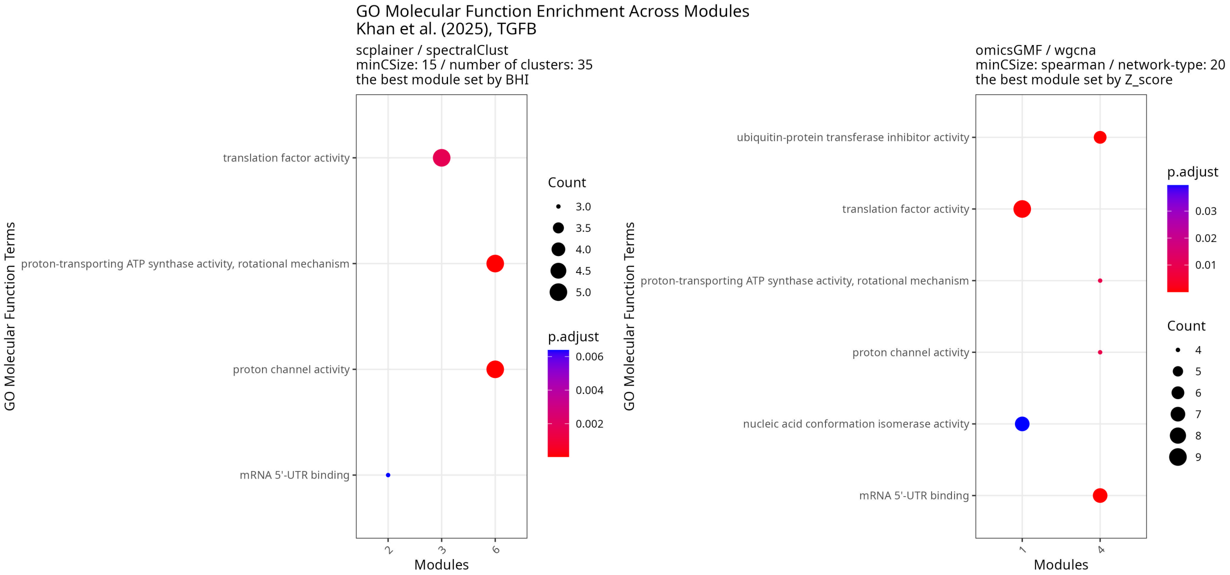

Supplementary Figure 4.32. GO Molecular Function enrichment of the best-ranked module sets for the Khan et al. (2025) dataset with 9 days treated cells. Dot plots illustrate GO over-representation results for the best-performing module sets; ranked by BHI (left) or BHI Z-score (right). The y-axis lists enriched

GO terms, and the x-axis represents the individual modules within the set. Dot size corresponds to the number of proteins from the module associated with the term (Count), while the color gradient represents the Benjamini-Hochberg adjusted p-value (p.adjust). The title of each panel specifies the pre-processing strategy, the module detection method and parameter settings.

#### Supplementary Figure 4.33: GO Molecular Function, Krull et al. (2024), control

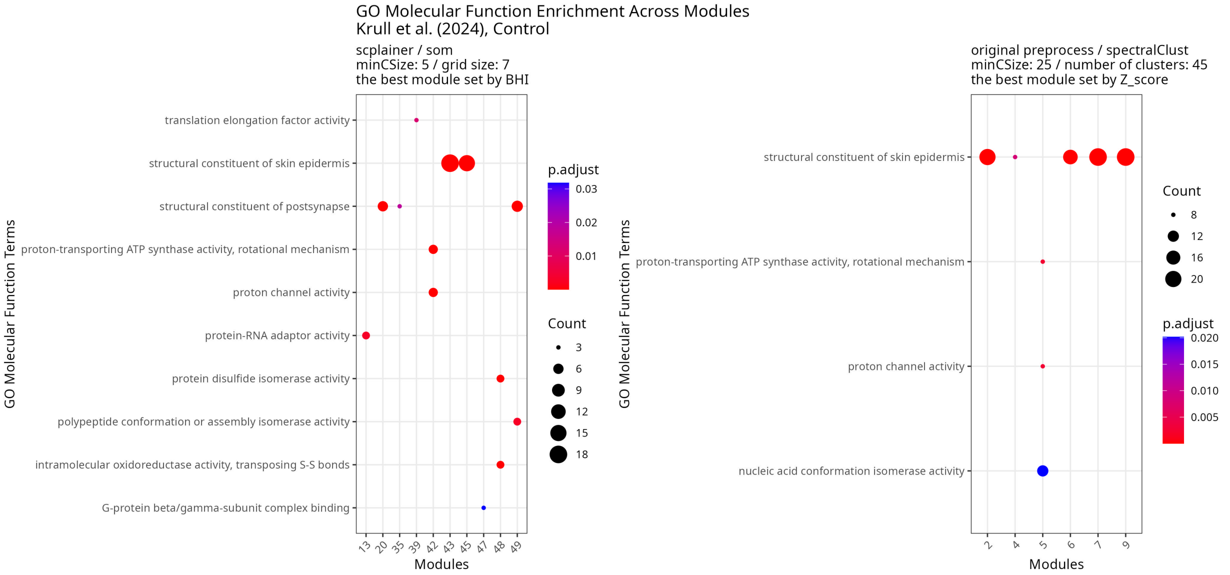

Supplementary Figure 4.33. GO Molecular Function enrichment of the best-ranked module sets for the Krull et al. (2024) dataset with control non-treated cells. Dot plots display GO over-representation results for the best-performing module sets; ranked by BHI (left) or BHI Z-score (right). The y-axis lists enriched GO terms, and the x-axis represents the individual modules within the set. Dot size corresponds to the number of proteins from the module associated with the term (Count), while the color gradient represents the Benjamini-Hochberg adjusted p-value (p.adjust). The title of each panel specifies the pre-processing strategy, the module detection method and parameter settings.

#### Supplementary Figure 4.34: GO Molecular Function, Krull et al. (2024), IFN$\gamma$

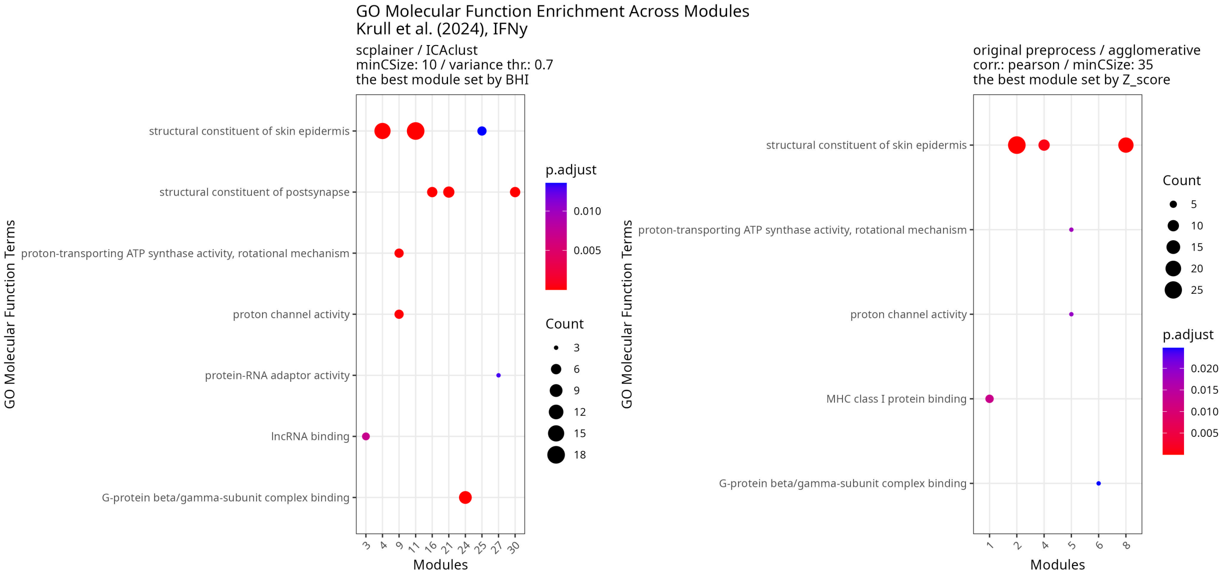

Supplementary Figure 4.34. GO Molecular Function enrichment of the best-ranked module sets for the Krull et al. (2024) dataset with IFN$\gamma$ treated cells. Dot plots illustrate GO over-representation results for the best-performing module sets; ranked by BHI (left) or BHI Z-score (right). The y-axis lists enriched GO terms, and the x-axis represents the individual modules within the set. Dot size corresponds to the number of proteins from the module associated with the term (Count), while the color gradient represents the Benjamini-Hochberg adjusted p-value (p.adjust). The title of each panel specifies the pre-processing strategy, the module detection method and parameter settings.

#### Supplementary Figure 4.35: GO Molecular Function, Leduc et al. (2022), melanoma

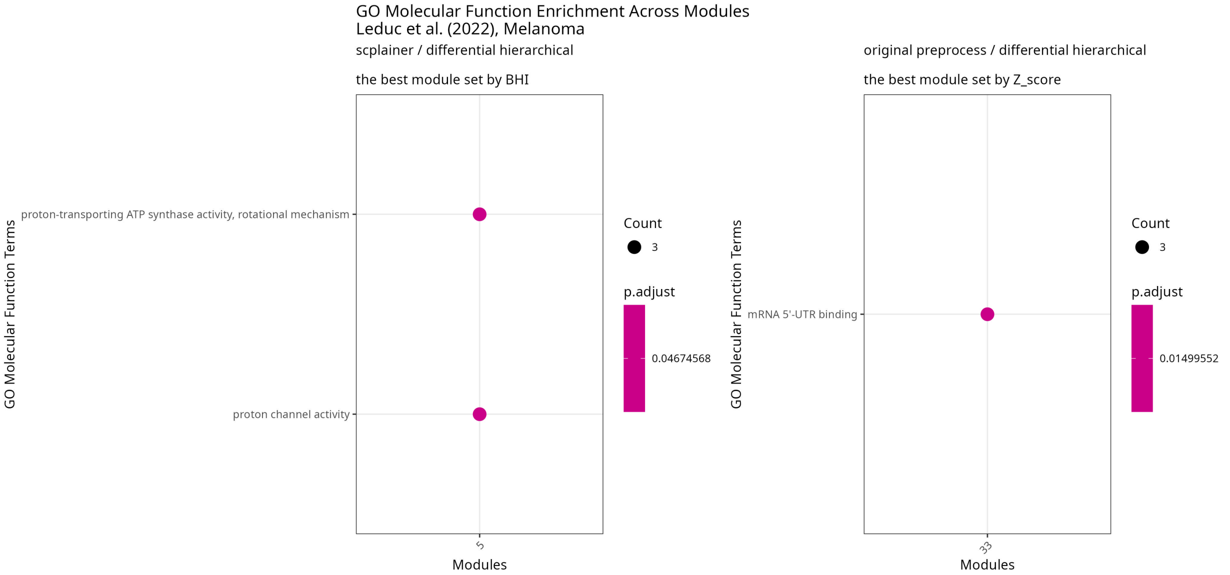

Supplementary Figure 4.35. GO Molecular Function enrichment of the best-ranked module sets for the Leduc et al. (2022) dataset with melanoma cells. Dot plots illustrate GO over-representation results for the best-performing module sets; ranked by BHI (left) or BHI Z-score (right). The y-axis lists enriched

GO terms, and the x-axis represents the individual modules within the set. Dot size corresponds to the number of proteins from the module associated with the term (Count), while the color gradient represents the Benjamini-Hochberg adjusted p-value (p.adjust). The title of each panel specifies the pre-processing strategy, the module detection method and parameter settings.

#### Supplementary Figure 4.36: GO Molecular Function, Leduc et al. (2022), monocyte

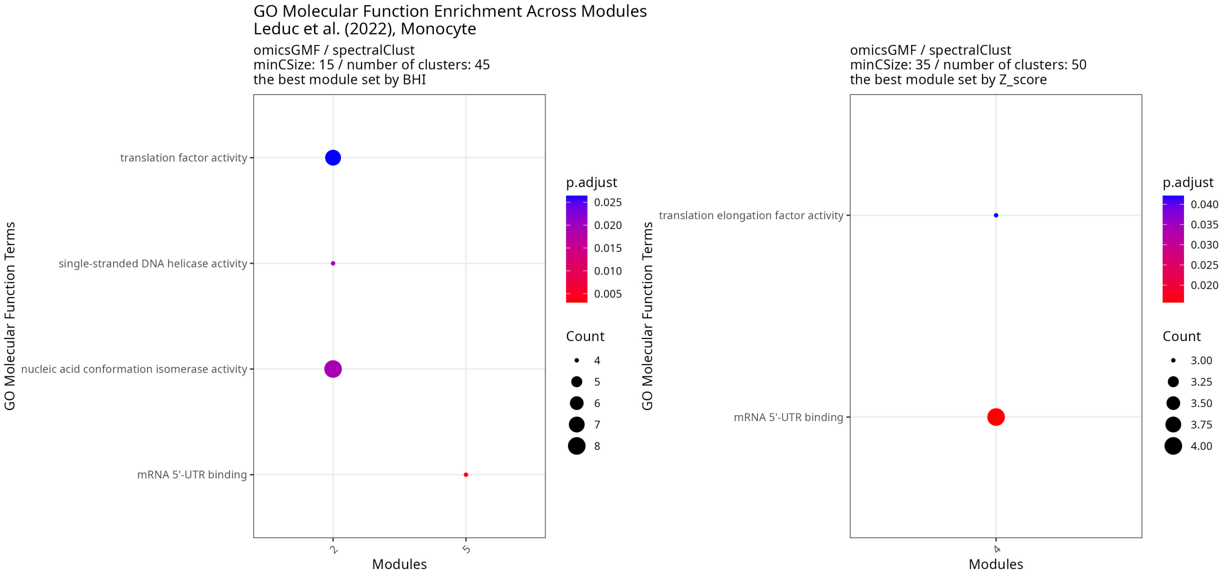

Supplementary Figure 4.36. GO Molecular Function enrichment of the best-ranked module sets for the Leduc et al. (2022) dataset with monocyte cells. Dot plots illustrate GO over-representation results for the best-performing module sets; ranked by BHI (left) or BHI Z-score (right). The y-axis lists enriched GO terms, and the x-axis represents the individual modules within the set. Dot size corresponds to the number of proteins from the module associated with the term (Count), while the color gradient represents the Benjamini-Hochberg adjusted p-value (p.adjust). The title of each panel specifies the pre-processing strategy, the module detection method and parameter settings.

#### Supplementary Figure 4.37: GO Molecular Function, Schoof et al. (2021), CD38+

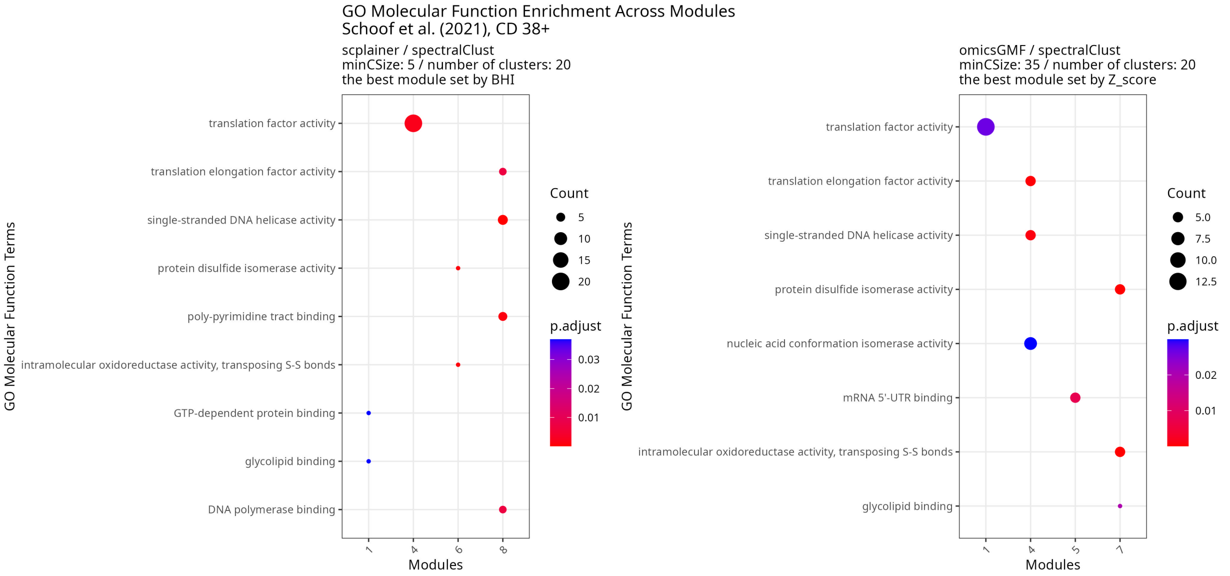

Supplementary Figure 4.37. GO Molecular Function enrichment of the best-ranked module sets for the Schoof et al. (2021) dataset with CD38+ cells. Dot plots illustrate GO over-representation results for the best-performing module sets; ranked by BHI (left) or BHI Z-score (right). The y-axis lists enriched GO terms, and the x-axis represents the individual modules within the set. Dot size corresponds to the number of proteins from the module associated with the term (Count), while the color gradient represents the Benjamini-Hochberg adjusted p-value (p.adjust). The title of each panel specifies the pre-processing strategy, the module detection method and parameter settings.

#### Supplementary Figure 4.38: GO Molecular Function, Schoof et al. (2021), LSC

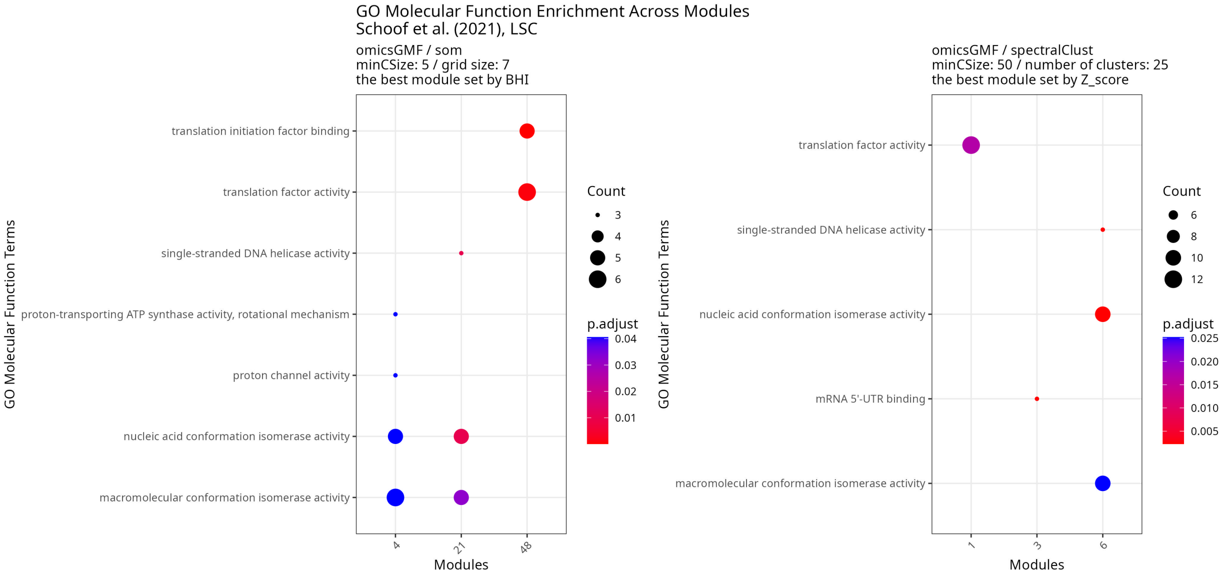

Supplementary Figure 4.38. GO Molecular Function enrichment of the best-ranked module sets for the Schoof et al. (2021) dataset with leukemic stem cells. Dot plots illustrate GO over-representation results for the best-performing module sets; ranked by BHI (left) or BHI Z-score (right). The y-axis lists enriched

GO terms, and the x-axis represents the individual modules within the set. Dot size corresponds to the number of proteins from the module associated with the term (Count), while the color gradient represents the Benjamini-Hochberg adjusted p-value (p.adjust). The title of each panel specifies the pre-processing strategy, the module detection method and parameter settings.

#### Supplementary Figure 4.39: GO Molecular Function, Specht et al. (2021), macrophage

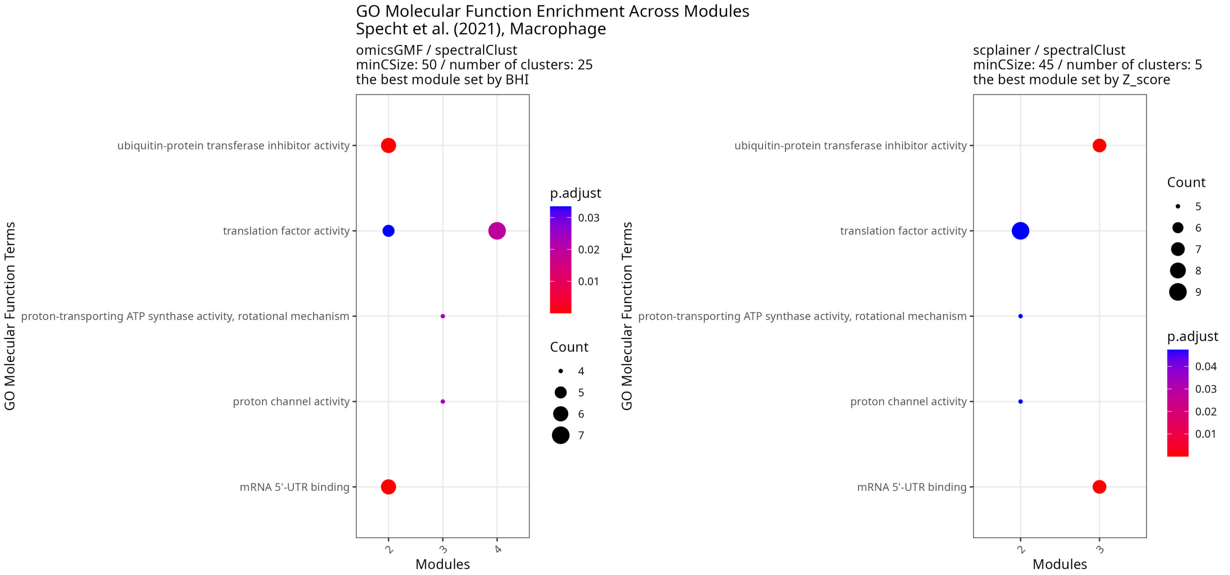

Supplementary Figure 4.39. GO Molecular Function enrichment of the best-ranked module sets for the Specht et al. (2021) dataset with macrophage cells. Dot plots illustrate GO over-representation results for the best-performing module sets; ranked by BHI (left) or BHI Z-score (right). The y-axis lists enriched GO terms, and the x-axis represents the individual modules within the set. Dot size corresponds to the number of proteins from the module associated with the term (Count), while the color gradient represents the Benjamini-Hochberg adjusted p-value (p.adjust). The title of each panel specifies the pre-processing strategy, the module detection method and parameter settings.

#### Supplementary Figure 4.40: GO Molecular Function, Specht et al. (2021), monocyte

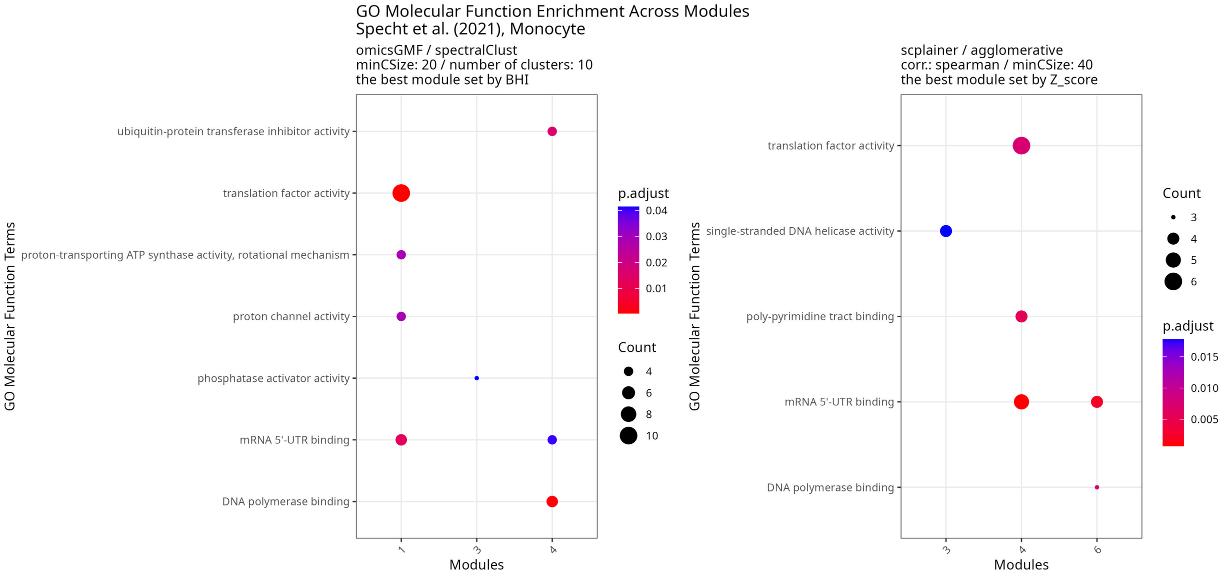

Supplementary Figure 4.40. GO Molecular Function enrichment of the best-ranked module sets for the Specht et al. (2021) dataset with monocyte cells. Dot plots illustrate GO over-representation results for the best-performing module sets; ranked by BHI (left) or BHI Z-score (right). The y-axis lists enriched GO terms, and the x-axis represents the individual modules within the set. Dot size corresponds to the number of proteins from the module associated with the term (Count), while the color gradient represents the Benjamini-Hochberg adjusted p-value (p.adjust). The title of each panel specifies the pre-processing strategy, the module detection method and parameter settings.

#### Supplementary Figure 4.41: GO Molecular Function, Woo et al. (2022), control

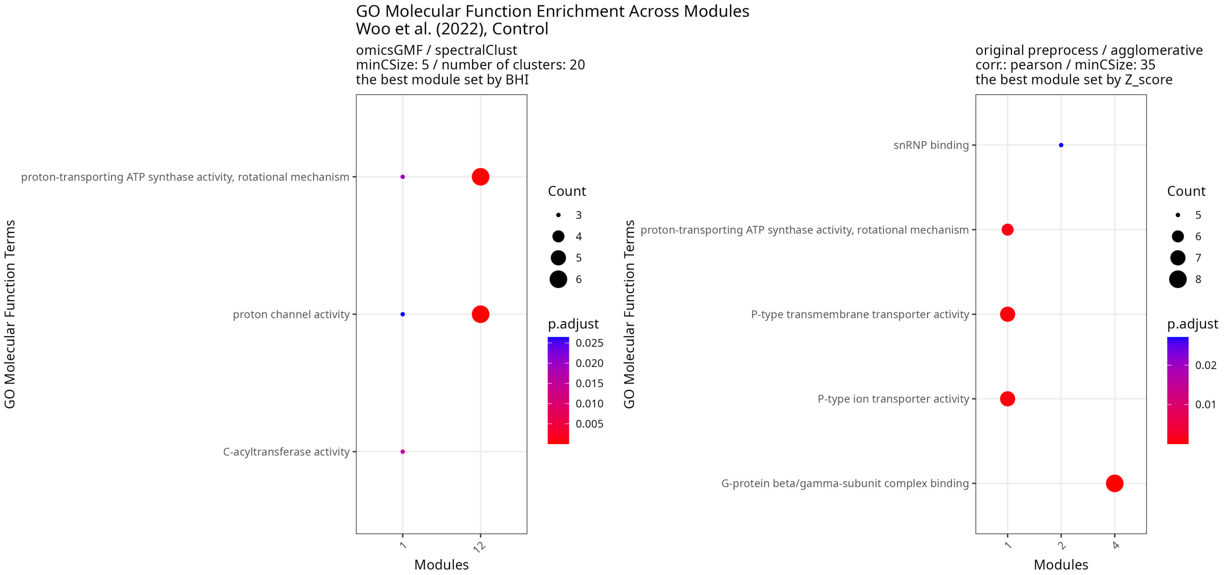

Supplementary Figure 4.41. GO Molecular Function enrichment of the best-ranked module sets for the Woo et al. (2022) dataset with control non-treated cells. Dot plots illustrate GO over-representation results for the best-performing module sets; ranked by BHI (left) or BHI Z-score (right). The y-axis lists enriched

GO terms, and the x-axis represents the individual modules within the set. Dot size corresponds to the number of proteins from the module associated with the term (Count), while the color gradient represents the Benjamini-Hochberg adjusted p-value (p.adjust). The title of each panel specifies the pre-processing strategy, the module detection method and parameter settings.

#### Supplementary Figure 4.42: GO Molecular Function, Woo et al. (2022), LPS48

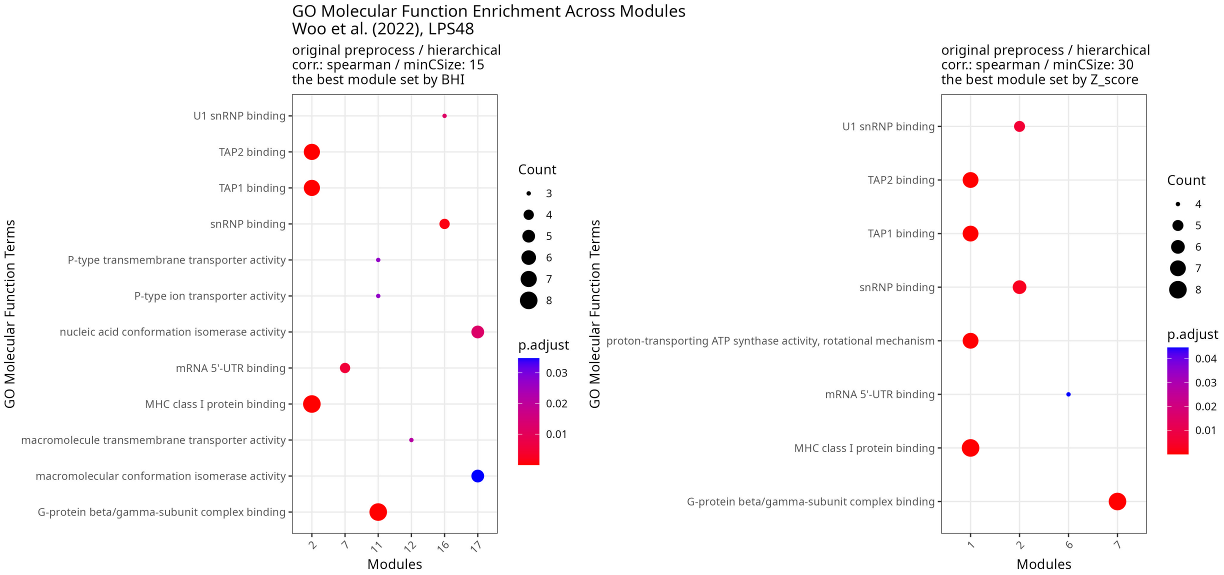

Supplementary Figure 4.42. GO Molecular Function enrichment of the best-ranked module sets for the Woo et al. (2022) dataset with 48 hours LPS treated cells. Dot plots illustrate GO over-representation results for the best-performing module sets; ranked by BHI (left) or BHI Z-score (right). The y-axis lists enriched GO terms, and the x-axis represents the individual modules within the set. Dot size corresponds to the number of proteins from the module associated with the term (Count), while the color gradient represents the Benjamini-Hochberg adjusted p-value (p.adjust). The title of each panel specifies the pre-processing strategy, the module detection method and parameter settings.

#### Supplementary Figure 4.43: GO Biological Process, Derks et al. (2023), melanoma

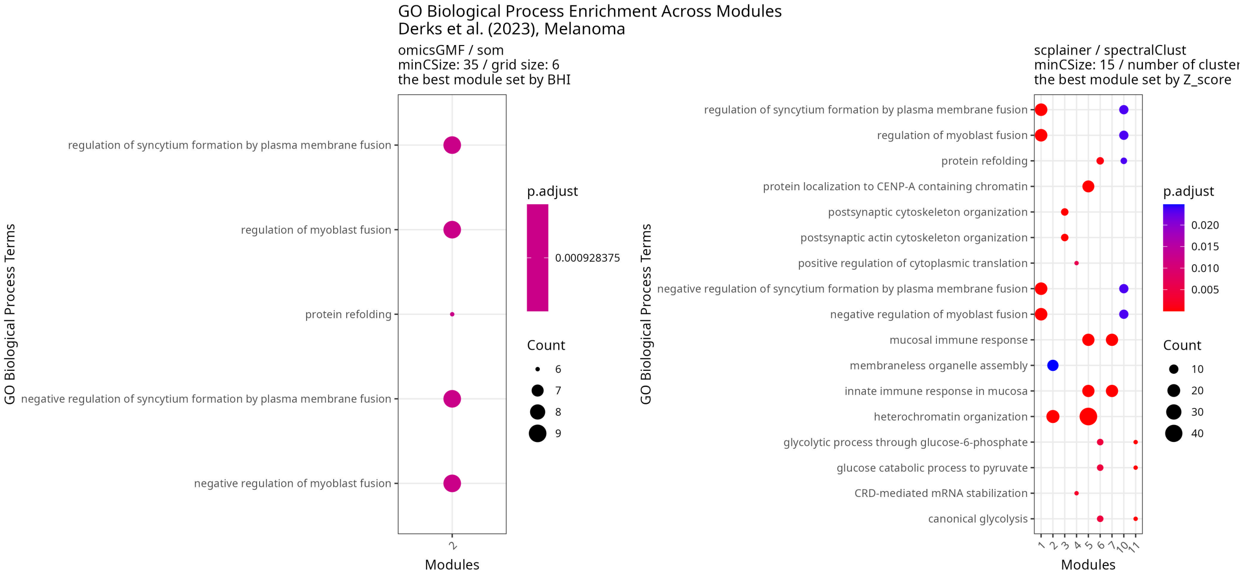

Supplementary Figure 4.43. GO Biological Process enrichment of the best-ranked module sets for the Derks et al. (2023) dataset with melanoma cell type. Dot plots illustrate GO over-representation results for the best-performing module sets; ranked by BHI (left) or BHI Z-score (right). The y-axis lists enriched GO terms, and the x-axis represents the individual modules within the set. Dot size corresponds to the number of proteins from the module associated with the term (Count), while the color gradient represents the Benjamini-Hochberg adjusted p-value (p.adjust). The title of each panel specifies the pre-processing strategy, the module detection method and parameter settings.

#### Supplementary Figure 4.44: GO Biological Process, Derks et al. (2023), U937

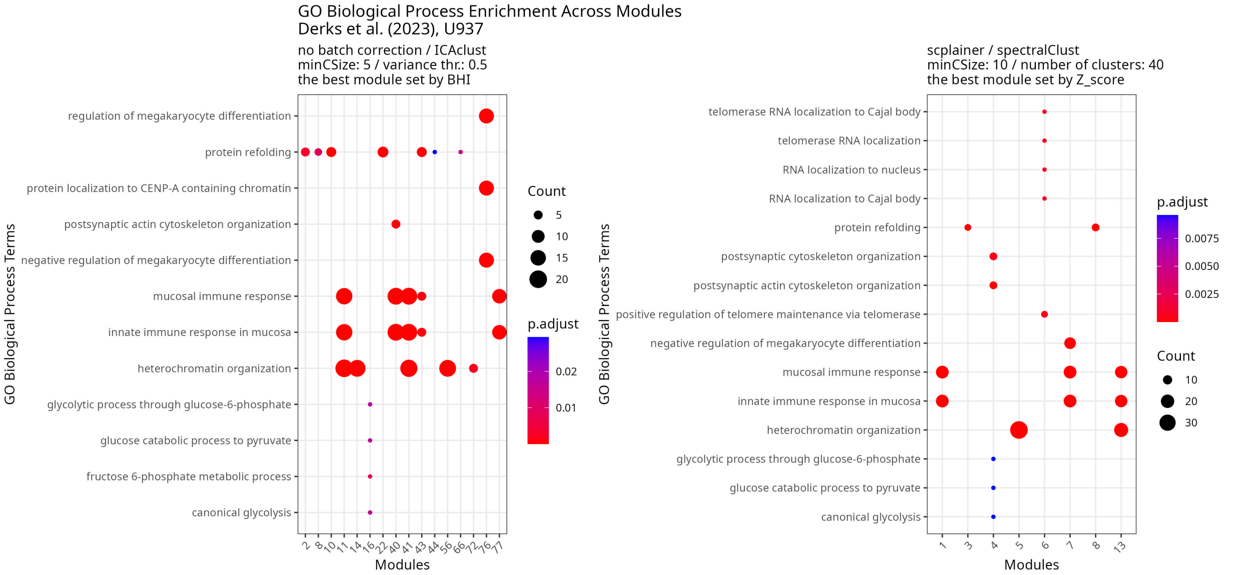

Supplementary Figure 4.44. GO Biological Process enrichment of the best-ranked module sets for the Derks et al. (2023) dataset with U937 cell type. Dot plots illustrate GO over-representation results for the best-performing module sets; ranked by BHI (left) or BHI Z-score (right). The y-axis lists enriched

GO terms, and the x-axis represents the individual modules within the set. Dot size corresponds to the number of proteins from the module associated with the term (Count), while the color gradient represents the Benjamini-Hochberg adjusted p-value (p.adjust). The title of each panel specifies the pre-processing strategy, the module detection method and parameter settings.

#### Supplementary Figure 4.45: GO Biological Process, Khan et al. (2025), day 0

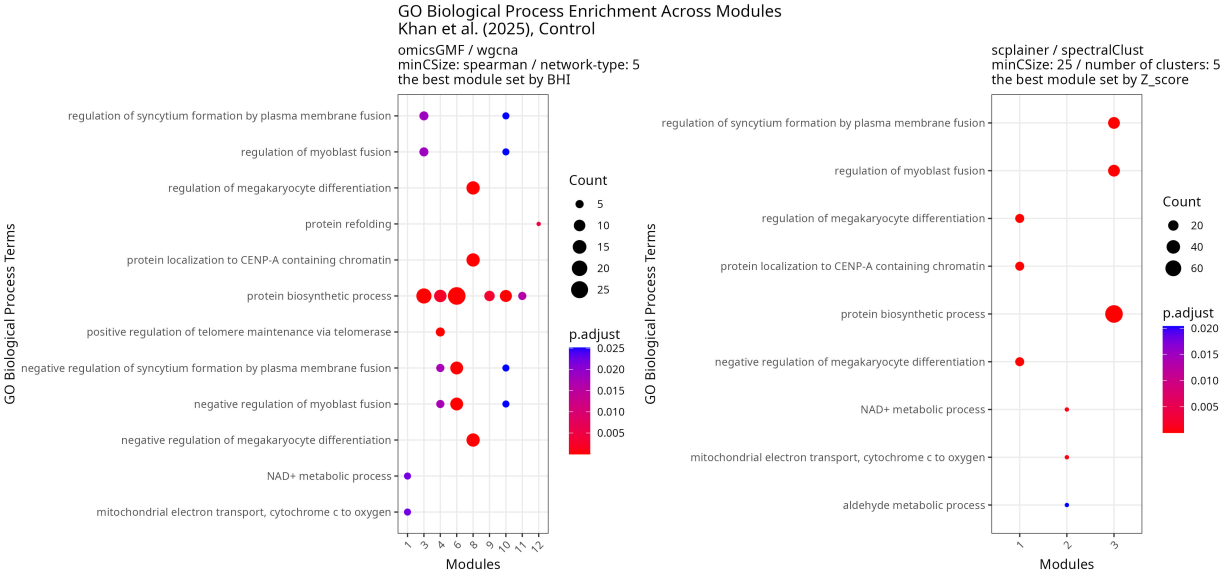

Supplementary Figure 4.45. GO Biological Process enrichment of the best-ranked module sets for the Khan et al. (2025) dataset with control non-treated cells. Dot plots illustrate GO over-representation results for the best-performing module sets; ranked by BHI (left) or BHI Z-score (right). The y-axis lists enriched GO terms, and the x-axis represents the individual modules within the set. Dot size corresponds to the number of proteins from the module associated with the term (Count), while the color gradient represents the Benjamini-Hochberg adjusted p-value (p.adjust). The title of each panel specifies the pre-processing strategy, the module detection method and parameter settings.

#### Supplementary Figure 4.46: GO Biological Process, Khan et al. (2025), day 9

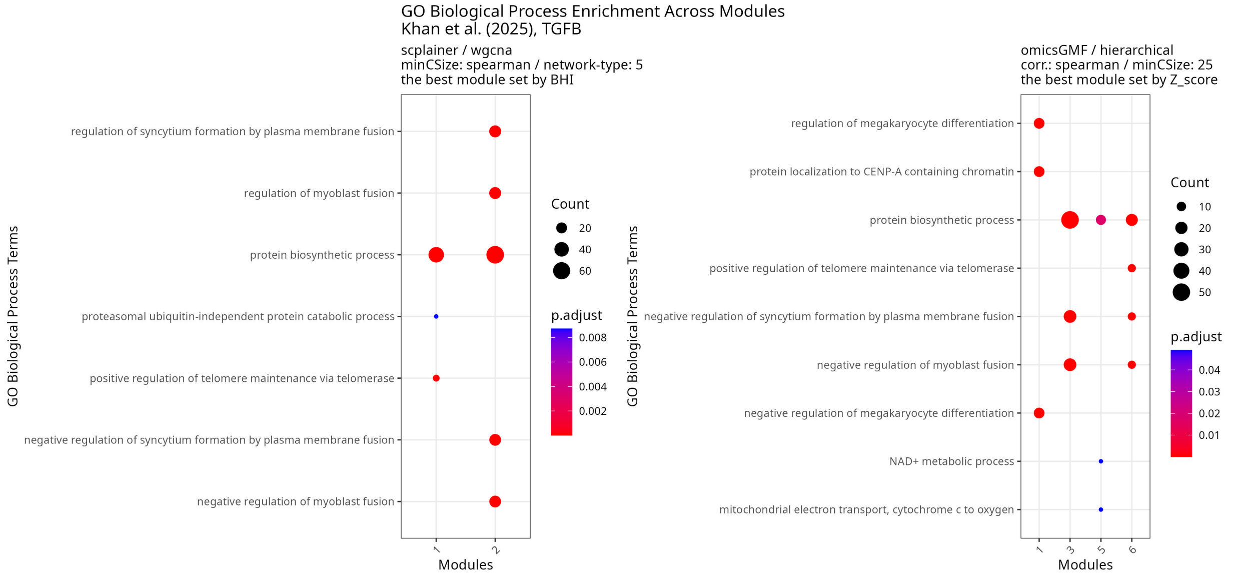

Supplementary Figure 4.46. GO Biological Process enrichment of the best-ranked module sets for the Khan et al. (2025) dataset with 9 days treated cells. Dot plots illustrate GO over-representation results for the best-performing module sets; ranked by BHI (left) or BHI Z-score (right). The y-axis lists enriched GO terms, and the x-axis represents the individual modules within the set. Dot size corresponds to the number of proteins from the module associated with the term (Count), while the color gradient represents the Benjamini-Hochberg adjusted p-value (p.adjust). The title of each panel specifies the pre-processing strategy, the module detection method and parameter settings.

#### Supplementary Figure 4.47: GO Biological Process, Krull et al. (2024), control

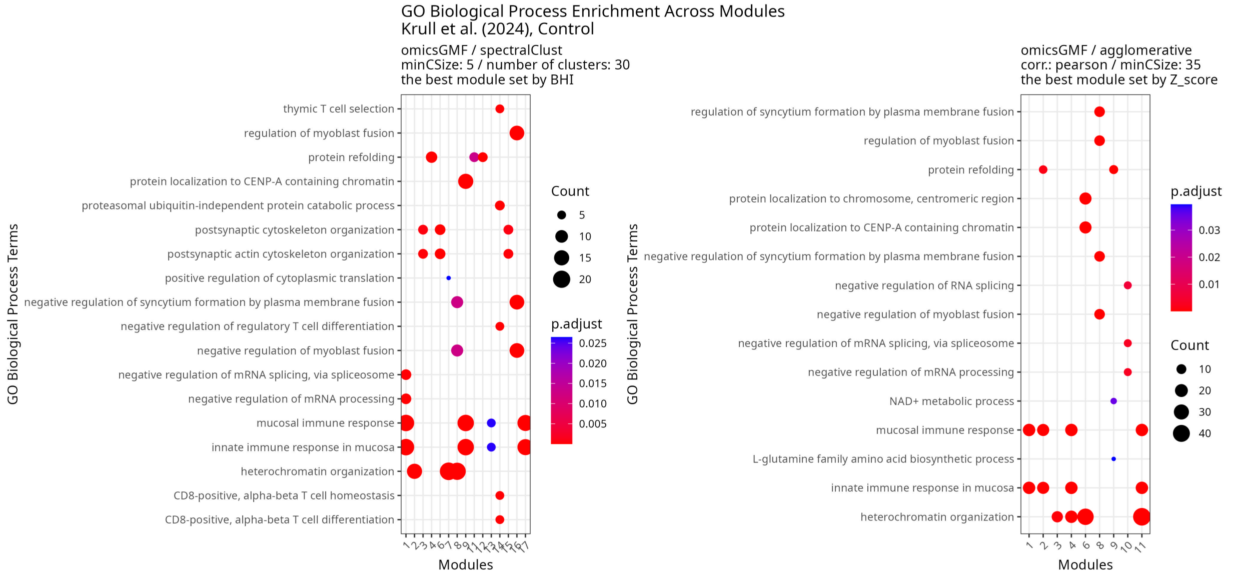

Supplementary Figure 4.47. GO Biological Process enrichment of the best-ranked module sets for the Krull et al. (2024) dataset with control non-treated cells. Dot plots display GO over-representation results for the best-performing module sets; ranked by BHI (left) or BHI Z-score (right). The y-axis lists enriched

GO terms, and the x-axis represents the individual modules within the set. Dot size corresponds to the number of proteins from the module associated with the term (Count), while the color gradient represents the Benjamini-Hochberg adjusted p-value (p.adjust). The title of each panel specifies the pre-processing strategy, the module detection method and parameter settings.

#### Supplementary Figure 4.48: GO Biological Process, Krull et al. (2024), IFN$\gamma$

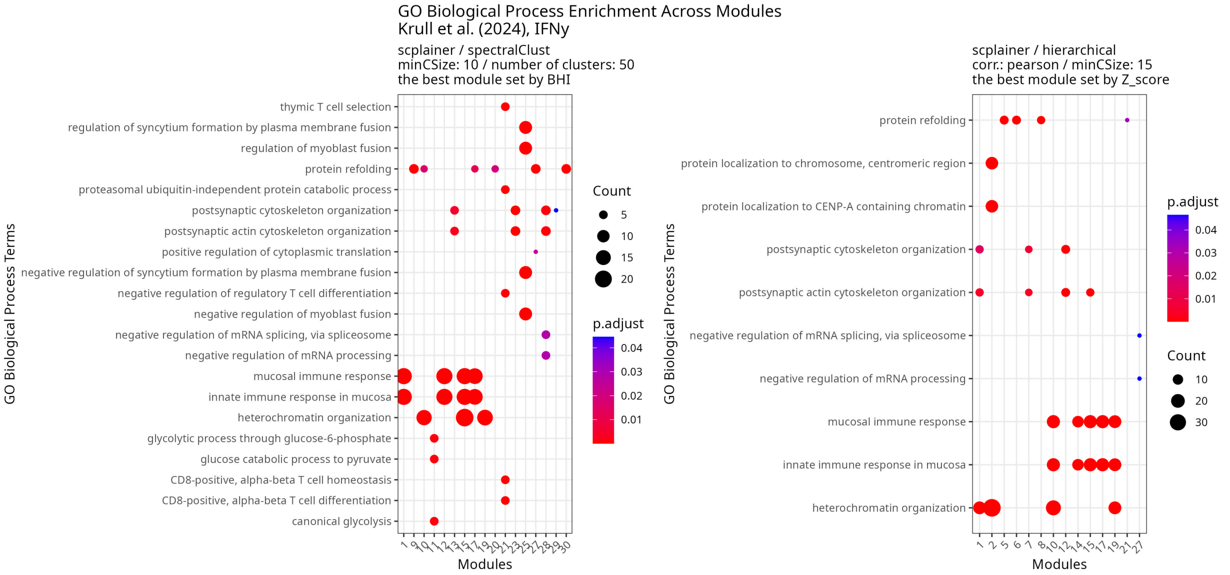

Supplementary Figure 4.48. GO Biological Process enrichment of the best-ranked module sets for the Krull et al. (2024) dataset with IFN$\gamma$ treated cells. Dot plots illustrate GO over-representation results for the best-performing module sets; ranked by BHI (left) or BHI Z-score (right). The y-axis lists enriched GO terms, and the x-axis represents the individual modules within the set. Dot size corresponds to the number of proteins from the module associated with the term (Count), while the color gradient represents the Benjamini-Hochberg adjusted p-value (p.adjust). The title of each panel specifies the pre-processing strategy, the module detection method and parameter settings.

### Supplementary Figure 4.49: GO Biological Process, Leduc et al. (2022), melanoma

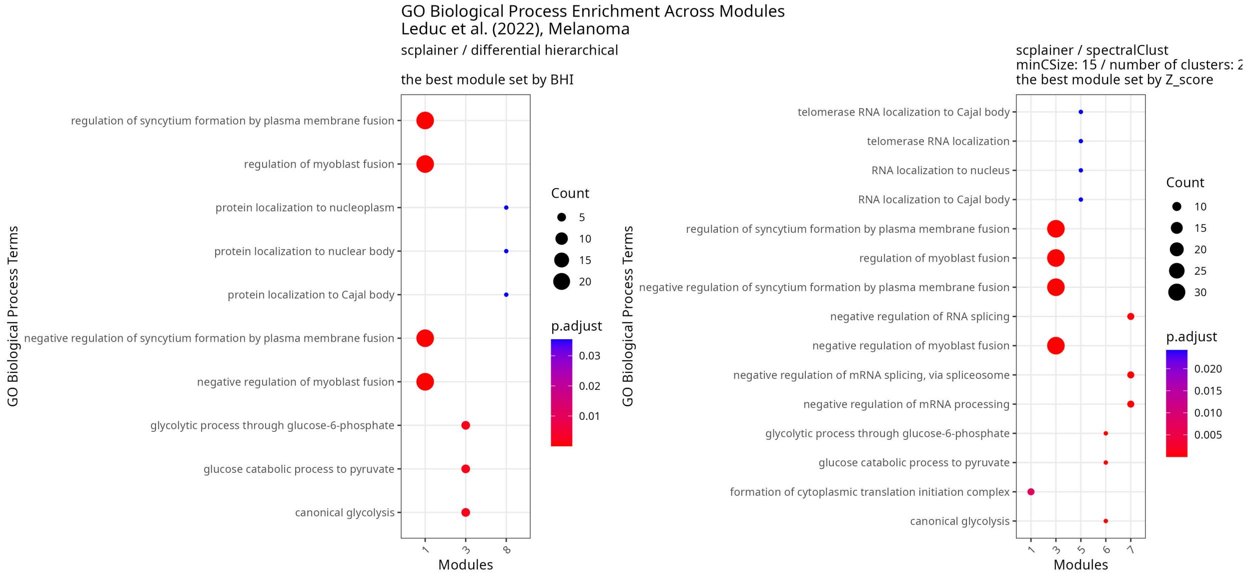

Supplementary Figure 4.49. GO Biological Process enrichment of the best-ranked module sets for the Leduc et al. (2022) dataset with melanoma cells. Dot plots illustrate GO over-representation results for the best-performing module sets; ranked by BHI (left) or BHI Z-score (right). The y-axis lists enriched GO terms, and the x-axis represents the individual modules within the set. Dot size corresponds to the number of proteins from the module associated with the term (Count), while the color gradient represents the Benjamini-Hochberg adjusted p-value (p.adjust). The title of each panel specifies the pre-processing strategy, the module detection method and parameter settings.

### Supplementary Figure 4.50: GO Biological Process, Leduc et al. (2022), monocyte

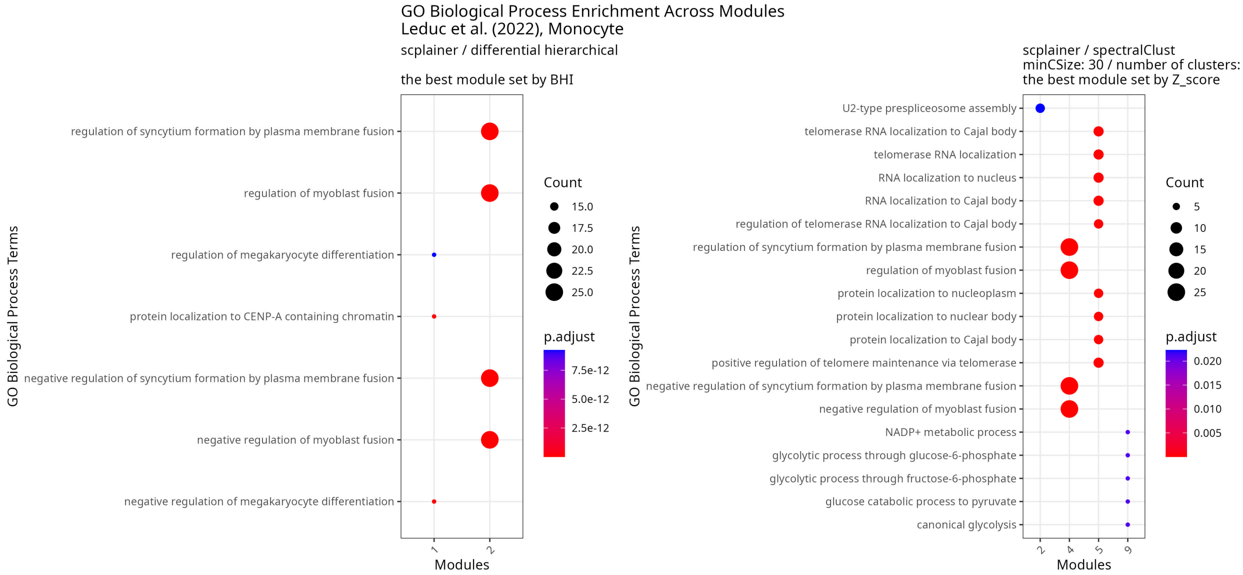

Supplementary Figure 4.50. GO Biological Process enrichment of the best-ranked module sets for the Leduc et al. (2022) dataset with monocyte cells. Dot plots illustrate GO over-representation results for the best-performing module sets; ranked by BHI (left) or BHI Z-score (right). The y-axis lists enriched

GO terms, and the x-axis represents the individual modules within the set. Dot size corresponds to the number of proteins from the module associated with the term (Count), while the color gradient represents the Benjamini-Hochberg adjusted p-value (p.adjust). The title of each panel specifies the pre-processing strategy, the module detection method and parameter settings.

#### Supplementary Figure 4.51: GO Biological Process, Schoof et al. (2021), CD38+

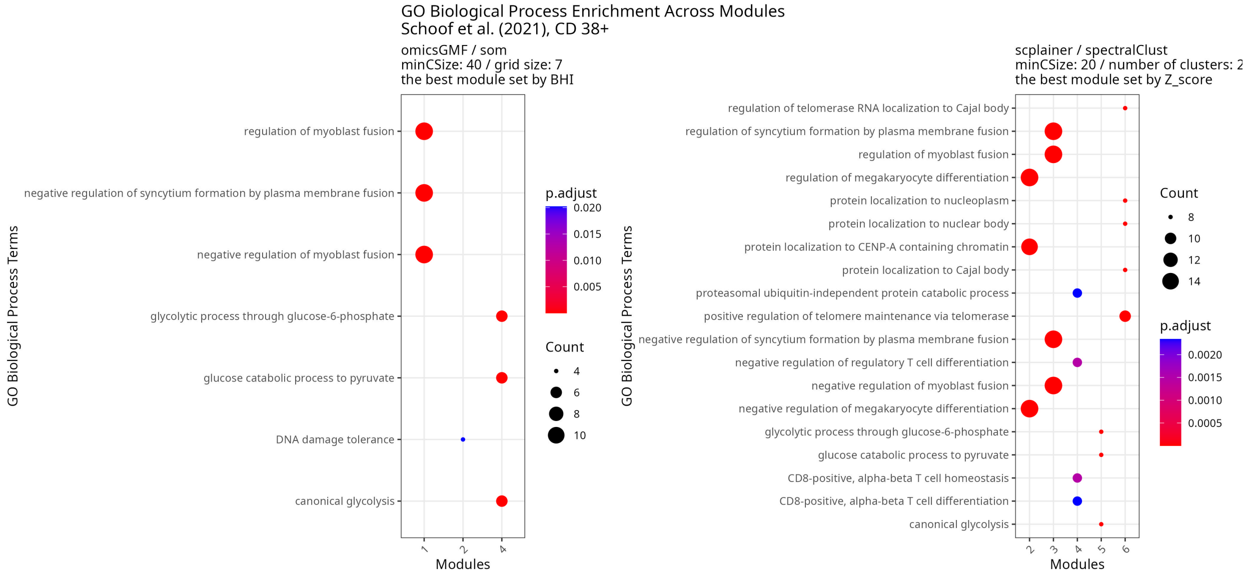

Supplementary Figure 4.51. GO Biological Process enrichment of the best-ranked module sets for the Schoof et al. (2021) dataset with CD38+ cells. Dot plots illustrate GO over-representation results for the best-performing module sets; ranked by BHI (left) or BHI Z-score (right). The y-axis lists enriched GO terms, and the x-axis represents the individual modules within the set. Dot size corresponds to the number of proteins from the module associated with the term (Count), while the color gradient represents the Benjamini-Hochberg adjusted p-value (p.adjust). The title of each panel specifies the pre-processing strategy, the module detection method and parameter settings.

#### Supplementary Figure 4.52: GO Biological Process, Schoof et al. (2021), LSC

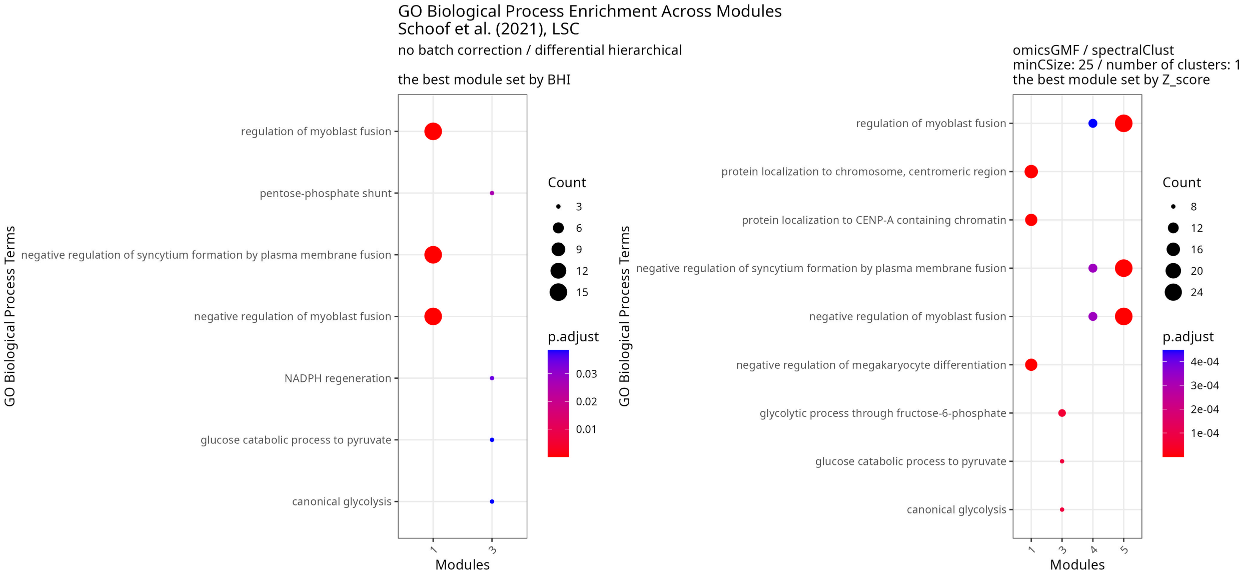

Supplementary Figure 4.52. GO Biological Process enrichment of the best-ranked module sets for the Schoof et al. (2021) dataset with leukemic stem cells. Dot plots illustrate GO over-representation results for the best-performing module sets; ranked by BHI (left) or BHI Z-score (right). The y-axis lists enriched GO terms, and the x-axis represents the individual modules within the set. Dot size corresponds to the number of proteins from the module associated with the term (Count), while the color gradient represents the Benjamini-Hochberg adjusted p-value (p.adjust). The title of each panel specifies the pre-processing strategy, the module detection method and parameter settings.

#### Supplementary Figure 4.53: GO Biological Process, Specht et al. (2021), macrophage

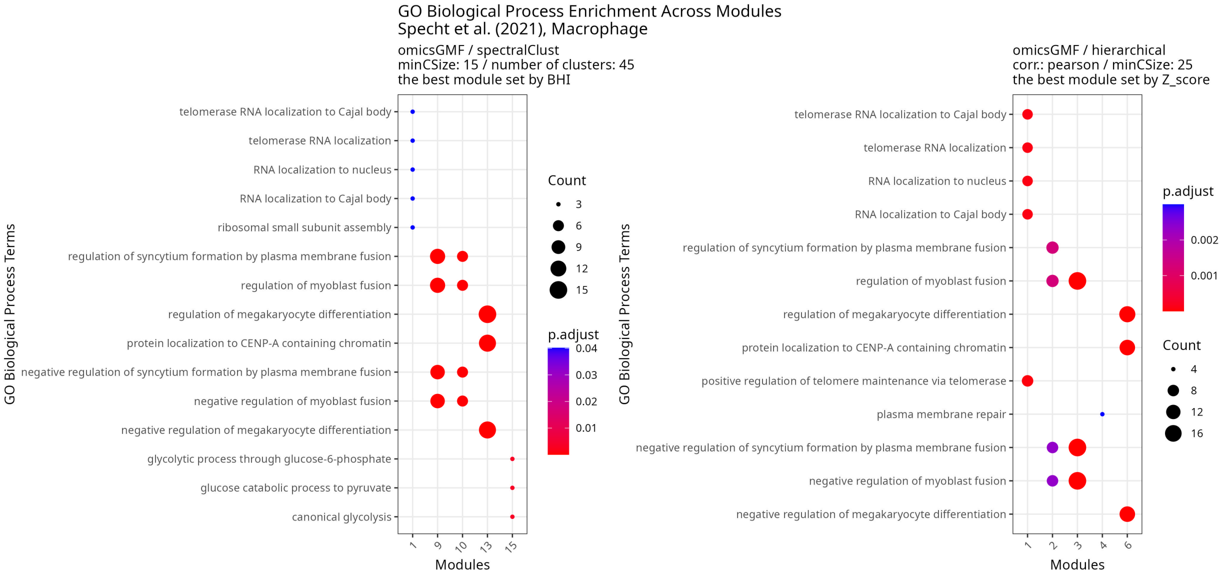

Supplementary Figure 4.53. GO Biological Process enrichment of the best-ranked module sets for the Specht et al. (2021) dataset with macrophage cells. Dot plots illustrate GO over-representation results for the best-performing module sets; ranked by BHI (left) or BHI Z-score (right). The y-axis lists enriched

GO terms, and the x-axis represents the individual modules within the set. Dot size corresponds to the number of proteins from the module associated with the term (Count), while the color gradient represents the Benjamini-Hochberg adjusted p-value (p.adjust). The title of each panel specifies the pre-processing strategy, the module detection method and parameter settings.

#### Supplementary Figure 4.54: GO Biological Process, Specht et al. (2021), monocyte

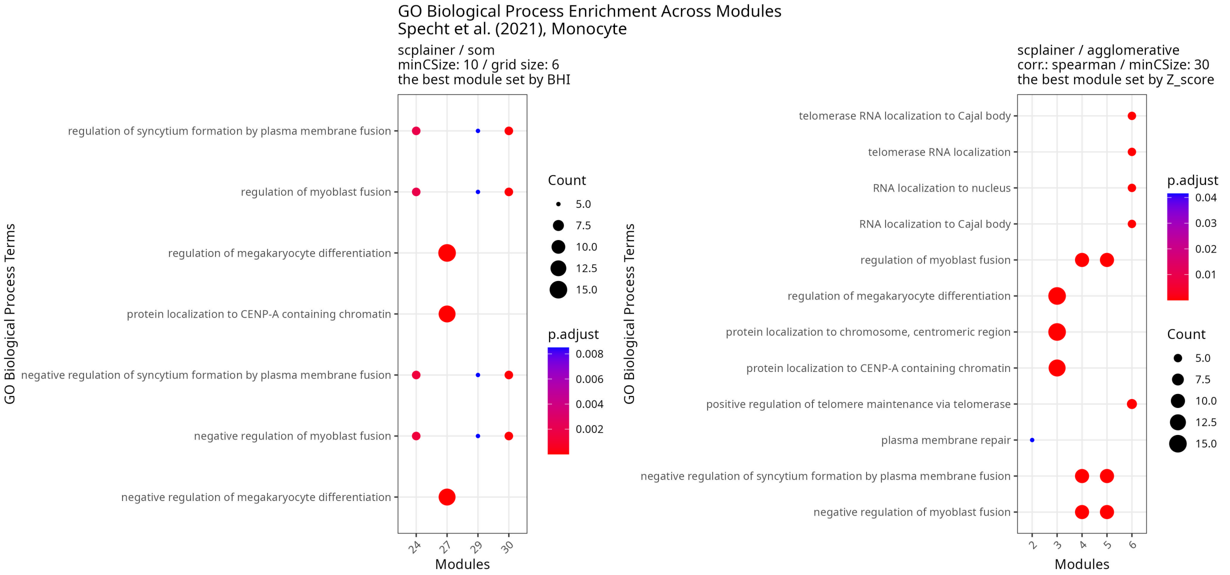

Supplementary Figure 4.54. GO Biological Process enrichment of the best-ranked module sets for the Specht et al. (2021) dataset with monocyte cells. Dot plots illustrate GO over-representation results for the best-performing module sets; ranked by BHI (left) or BHI Z-score (right). The y-axis lists enriched GO terms, and the x-axis represents the individual modules within the set. Dot size corresponds to the number of proteins from the module associated with the term (Count), while the color gradient represents the Benjamini-Hochberg adjusted p-value (p.adjust). The title of each panel specifies the pre-processing strategy, the module detection method and parameter settings.

#### Supplementary Figure 4.55: GO Biological Process, Woo et al. (2022), control

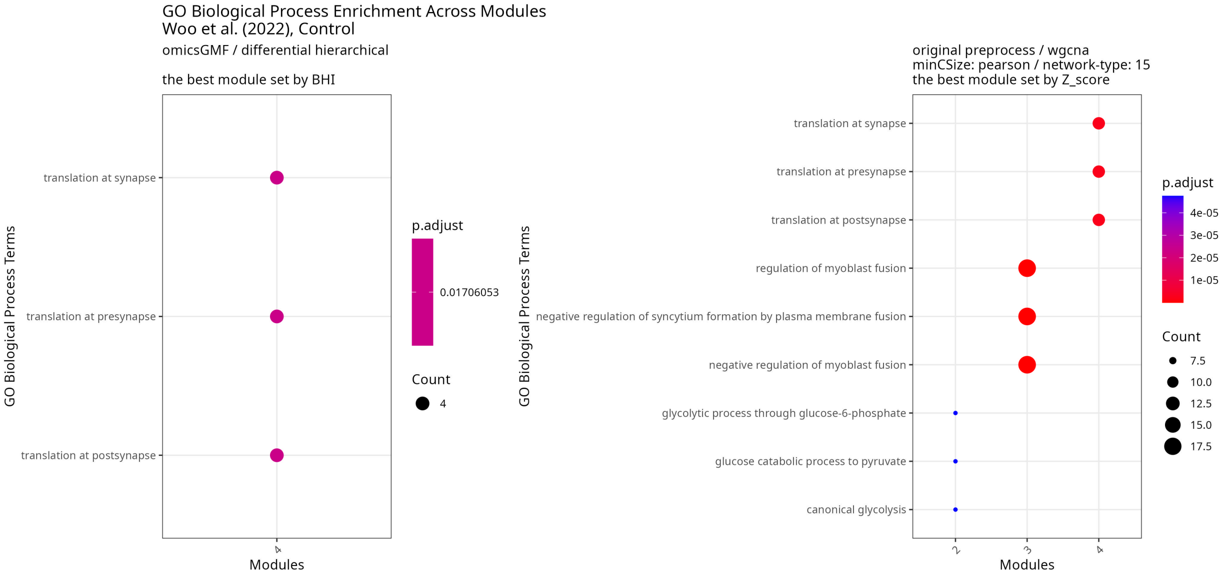

Supplementary Figure 4.55. GO Biological Process enrichment of the best-ranked module sets for the Woo et al. (2022) dataset with control non-treated cells. Dot plots illustrate GO over-representation results for the best-performing module sets; ranked by BHI (left) or BHI Z-score (right). The y-axis lists enriched GO terms, and the x-axis represents the individual modules within the set. Dot size corresponds to the number of proteins from the module associated with the term (Count), while the color gradient represents the Benjamini-Hochberg adjusted p-value (p.adjust). The title of each panel specifies the pre-processing strategy, the module detection method and parameter settings.

#### Supplementary Figure 4.56: GO Biological Process, Woo et al. (2022), LPS48

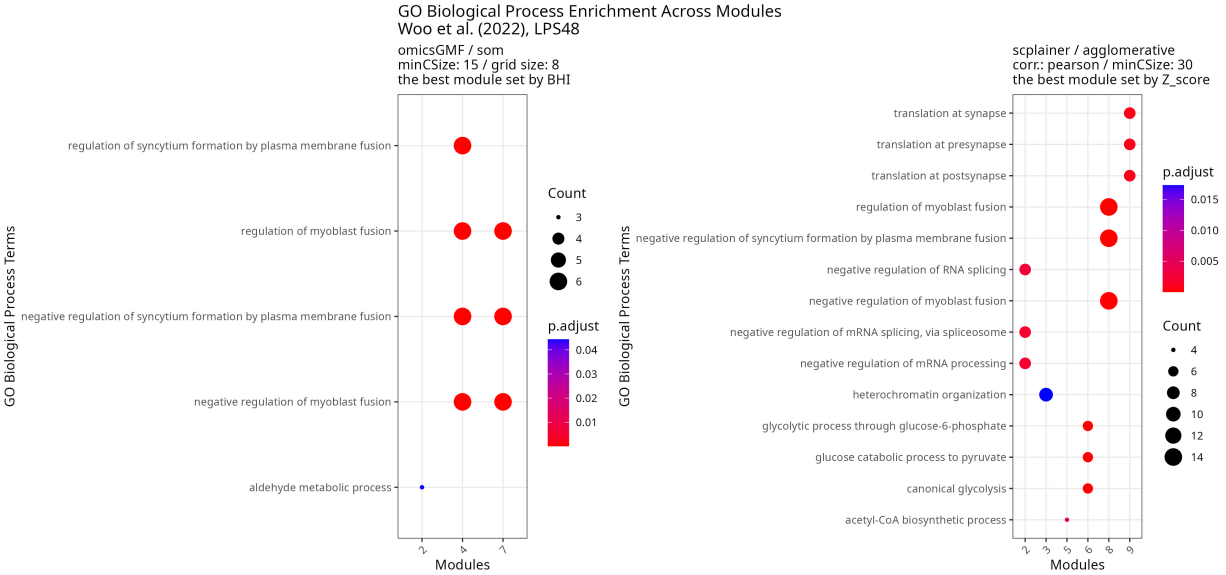

Supplementary Figure 4.56. GO Biological Process enrichment of the best-ranked module sets for the Woo et al. (2022) dataset with 48 hours LPS treated cells. Dot plots illustrate GO over-representation results for the best-performing module sets; ranked by BHI (left) or BHI Z-score (right). The y-axis lists enriched

GO terms, and the x-axis represents the individual modules within the set. Dot size corresponds to the number of proteins from the module associated with the term (Count), while the color gradient represents the Benjamini-Hochberg adjusted p-value (p.adjust). The title of each panel specifies the pre-processing strategy, the module detection method and parameter settings.

### Supplementary Notes

#### Supplementary Note 1: Data retrieval and pre-processing

We retrieved the data from the scpdata package. To provide a baseline for comparison, a negative control was established using partially processed data specifically excluding batch-effect correction. We utilized the protein-level data as processed and provided by the authors of the original publication. For the scplainer workflow, we followed the workflow of Vanderaa & Gatto (2025). Pre-processing was performed starting from the Peptide Spectrum Match (PSM) level, batch-effects were corrected at the peptide level and peptides aggregated to protein groups. For omicsGMF, we followed the workflow of Segers et al. (2025): batch correction and dimensionality reduction were performed on the peptide-level quantitative data, and aggregated to protein groups.

##### Leduc et al. (2022)

**No batch correction** Uncorrected data were directly retrieved at the peptide level and aggregated to protein groups based on leading protein identifiers. Protein-level intensities were summarized as the median of their peptides. The initial dataset comprised 3438 protein groups across 1556 cells (773 melanoma and 783 monocytes). Data was split by cell type, and proteins were filtered based on missingness thresholds of 64% for melanoma and 66% for monocytes; these specific cut-offs were empirically determined to maximize proteome coverage while ensuring pairwise observations for the generation of complete correlation matrices. For the remaining proteins (1101 in melanoma and 1026 in monocytes), we computed both Spearman and Pearson correlation matrices. To generate complete quantitative profiles, missing values in the filtered matrices were imputed using a sample-wise k-nearest neighbors (k-NN) approach ($k = 15$). This pipeline yielded six final matrices: two quantitative matrices (1101 proteins $\times$ 773 melanoma; 1026 proteins $\times$ 783 monocytes) and four correlation matrices (Pearson and Spearman for both conditions).

**Original** Quantified data were retrieved at the protein level. The initial dataset comprised 2844 protein groups across 1543 cells (768 melanoma and 775 monocytes). In the original study, the data were normalized by the sample and feature median at the peptide and protein levels. Missing values were imputed by k-NN (k = 3). Batch effects were corrected at the PSM level using reference channel and at the protein level using limma.

Data was split by cell type. We then computed both Spearman and Pearson correlation matrices. This pipeline yielded six final matrices: two quantitative matrices (2844 proteins $\times$ 768 melanoma; 2844 proteins $\times$ 775 monocytes) and four correlation matrices (Pearson and Spearman for both cell types).

**scplainer** PSM-level data were pre-processed by treating zeros as NAs. PSMs were filtered to remove decoys, contaminants, and entries with a sample-to-carrier ratio $<5\%$, spectral purity $<60\%$, or FDR $>1\%$. Cells were excluded if they had $<750$ peptides, median log intensities outside (6, 8), or a CV $>60\%$. PSMs were then aggregated to peptides using median intensities. The resulting dataset, 16670 peptides, was log-transformed. Modeling incorporated median cell intensity, TMT-18 label, MS run, and cell type. After removing peptides with $n/p < 3$, 6055 peptides were retained for the analysis. The peptide level data were aggregated to protein groups based on leading protein identifiers. Protein-level intensities were summarized as the median of their peptides. The initial dataset comprised 1936 protein groups across 1656 cells (832 melanoma and 824 monocytes). Data was split by cell type, and we computed both Spearman and Pearson correlation matrices. This pipeline yielded six final matrices: two quantitative matrices (1936 proteins × 832 melanoma; 1936 proteins × 824 monocytes) and four correlation matrices (Pearson and Spearman for both conditions).

For the module detection methods that cannot tolerate missingness, proteins were filtered based on missingness thresholds of 67% for both cell types. For the remaining proteins (1060 in melanoma and 994 in monocytes), we computed both Spearman and Pearson correlation matrices. To generate complete quantitative profiles, missing values in the filtered matrices were imputed using a sample-wise k-nearest neighbors (k-NN) approach ($k = 15$). This pipeline yielded six final matrices: two quantitative matrices (1060 proteins × 832 melanoma; 994 proteins × 824 monocytes) and four correlation matrices (Pearson and Spearman for both conditions).

**omicsGMF** Peptide-level data were obtained following the same pre-processing and quality control steps applied to the PSM data in the scplainer workflow. Log-transformed peptide intensities were filtered to allow a maximum of 90% missingness. We applied generalized matrix factorization (GMF) using a Gaussian family model to account for technical covariates, including median cell intensity, TMT-18 label, MS run. The optimal number of latent components was determined through deviance residual analysis (using runRankGMF with 20 components) and set to 4. Batch correction was achieved by subtracting the technical components ($X\beta$) from the observed intensities. The resulting batch-corrected peptide matrix was aggregated to protein groups using median intensity summarization. After splitting by cell type, we computed Spearman and Pearson correlation matrices. This pipeline yielded six final matrices: two quantitative matrices and four correlation matrices for both melanoma and monocyte populations.

##### Derks et al. (2023)

**No batch correction** No uncorrected peptide-level data were available, so we applied the minimal processing described for the scplainer workflow but excluded batch-effect removal. PSM-level data were pre-processed by treating zeros as NAs. PSMs were filtered to remove decoys and contaminants. Cells were excluded if they had <750 peptides or median log intensities >9.4. PSMs were then aggregated to peptides using median intensities. The resulting dataset, 6781 peptides, was log-transformed. The peptide level data were aggregated to protein groups based on leading protein identifiers. Protein-level intensities were summarized as the median of their peptides. The initial dataset comprised 1619 protein groups across 80 cells. Data was split by cell type, and we computed both Spearman and Pearson correlation matrices. This pipeline yielded six final matrices: two quantitative matrices (1619 proteins × 43 melanoma; 1619 proteins × 37 U937 cells) and four correlation matrices (Pearson and Spearman for both conditions).

**Original** Quantified data were retrieved at the protein level. The initial dataset comprised 1475 protein groups across 80 cells (43 melanoma and 37 U937 cells). In the original study, the data were normalized by the sample median and feature mean at the PSM and protein levels. Missing values were imputed by k-NN. Batch effects were corrected at the PSM level using median normalization and at the protein level using ComBat.

Data was split by cell type. We then computed both Spearman and Pearson correlation matrices. This pipeline yielded six final matrices: two quantitative matrices (1475 proteins × 43 melanoma; 1475 proteins × 37 U937 cells) and four correlation matrices (Pearson and Spearman for both conditions).

**scplainer** PSM-level data were pre-processed by treating zeros as NAs. PSMs were filtered to remove decoys and contaminants. Cells were excluded if they had <750 peptides or median log intensities >9.4. PSMs were then aggregated to peptides using median intensities. The resulting dataset, 6781 peptides, was log-transformed. Modeling incorporated median cell intensity, MS run, and cell type. After removing peptides with $n/p < 1$, 4099 peptides were retained for the analysis. The peptide level data were aggregated to protein groups based on leading protein identifiers. Protein-level intensities were summarized as the median of their peptides. The initial dataset comprised 1619 protein groups across 80 cells. Data was split by cell type, and we computed both Spearman and Pearson correlation matrices. This pipeline yielded six final matrices: two quantitative matrices (1619 proteins × 43 melanoma; 1619 proteins × 37 U937 cells) and four correlation matrices (Pearson and Spearman for both cell types).

For the module detection methods that cannot tolerate missingness, proteins were filtered based on missingness thresholds of 61.8% for melanoma and 56.8% for U937 cells. For the remaining proteins (756 in melanoma and 674 in U937), we computed both Spearman and Pearson correlation matrices. To generate complete quantitative profiles, missing values in the filtered matrices were imputed using a sample-wise k-nearest neighbors (k-NN) approach ($k = 15$). This pipeline yielded six final matrices: two quantitative matrices (756 proteins × 43 melanoma; 674 proteins × 37 U937) and four correlation matrices (Pearson and Spearman for both conditions).

**omicsGMF** Peptide-level data were obtained following the same pre-processing and quality control steps applied to the PSM data in the scplainer workflow. Log-transformed peptide intensities were filtered to allow a maximum of 95% missingness. We applied generalized matrix factorization (GMF) using a Gaussian family model to account for technical covariates, including median cell intensity, Label, and Instrument. The optimal number of latent components was determined through deviance residual analysis (using runRankGMF with 20 components) and set to 5. Batch correction was achieved by subtracting the technical components ($X\beta$) from the observed intensities. The resulting batch-corrected peptide matrix was aggregated to protein groups based on ‘Protein.Ids’ using median intensity summarization. After splitting by cell type, we computed Spearman and Pearson correlation matrices. This pipeline yielded six final matrices: two quantitative matrices and four correlation matrices for both melanoma and U937 cell populations.

##### Khan et al. (2025)

**No batch correction** There was no batch corrected peptide level data, so we applied minimal processing described for the scplainer workflow but excluded batch effect removal. PSM-level data were pre-processed by treating zeros as NAs. PSMs were filtered to remove decoys, contaminants, and entries with a sample-to-carrier ratio <5%, spectral purity <60%, or FDR >1%. Cells were excluded if they had <2000 peptides, median log intensities >7, or a CV >32%. PSMs were then aggregated to peptides using median intensities. The resulting dataset, 8317 peptides, was log-transformed. The peptide level data were aggregated to protein groups based on leading protein identifiers. Protein-level intensities were summarized as the median of their peptides. The initial dataset comprised 1348 protein groups across 269 cells (137 “day0” and 132 “day9”). Data was split by treatment condition, and we computed both Spearman and Pearson correlation matrices. This pipeline yielded six final matrices: two quantitative matrices (1348 proteins × 137 “day0”; 1348 proteins × 132 “day9”) and four correlation matrices (Pearson and Spearman for both conditions).

**Original** Quantified data were retrieved at the protein level. The initial dataset comprised 4571 protein groups across 274 cells (139 “day0” and 135 “day9”). In the original study, reporter ion intensities were normalized at the PSM level to the reference channel. The data was normalized by the sample median and feature mean at the peptide and protein levels. They imputed the data but we used the unimputed version of the dataset at the protein level. No batch correction method was applied; between-run variation was only accounted for by the reference channel normalization.

Data was split by treatment conditions. We then computed both Spearman and Pearson correlation matrices. This pipeline yielded six final matrices: two quantitative matrices (4571 proteins × 139 “day0”; 4571 proteins × 135 “day9”) and four correlation matrices (Pearson and Spearman for both conditions).

**scplainer** PSM-level data were pre-processed by treating zeros as NAs. PSMs were filtered to remove decoys, contaminants, and entries with a sample-to-carrier ratio <5%, spectral purity <60%, or FDR >1%. Cells were excluded if they had <2000 peptides, median log intensities >7, or a CV >32%. PSMs were then aggregated to peptides using median intensities. The resulting dataset, 8317 peptides, was log-transformed. Modeling incorporated median cell intensity, MS run, and treatment conditions. After removing peptides with $n/p < 2$, 4472 peptides were retained for the analysis. The peptide level data were aggregated to protein groups based on leading protein identifiers. Protein-level intensities were summarized as the median of their peptides. The initial dataset comprised 1348 protein groups across 269 cells (137 “day0” and 132 “day9”). Data was split by treatment condition, and we computed both Spearman and Pearson correlation matrices. This pipeline yielded six final matrices: two quantitative matrices (1348 proteins × 137 “day0”; 1348 proteins × 132 “day9”) and four correlation matrices (Pearson and Spearman for both conditions).

For the module detection methods that cannot tolerate missingness, proteins were filtered based on missingness thresholds of 60.6% for “day0” and 56.1% for “day9”. For the remaining proteins (760 in “day0” and 747 in “day9”), we computed both Spearman and Pearson correlation matrices. To generate complete quantitative profiles, missing values in the filtered matrices were imputed using a sample-wise k-nearest neighbors (k-NN) approach ($k = 15$). This pipeline yielded six final matrices: two quantitative matrices (760 proteins × 137 “day0”; 747 proteins × 132 “day9” treatments) and four correlation matrices (Pearson and Spearman for both treatment conditions).

**omicsGMF** Peptide-level data were obtained following the same pre-processing and quality control steps applied to the PSM data in the scplainer workflow. Log-transformed peptide intensities were filtered to allow a maximum of 90% missingness. We applied generalized matrix factorization (GMF) using a Gaussian family model to account for technical covariates, including median cell intensity, Channel, and MS Set. The optimal number of latent components was determined through deviance residual analysis (using runRankGMF with 20 components) and set to 6. Batch correction was achieved by subtracting the technical components ($X\beta$) from the observed intensities. The resulting batch-corrected peptide matrix was aggregated to protein groups using median intensity summarization. After splitting by treatment conditions, we computed Spearman and Pearson correlation matrices. This pipeline yielded six final matrices: two quantitative matrices and four correlation matrices for both “day0” and “day9” treatment conditions.

##### Schoof et al. (2021)

**No batch correction** There was no batch corrected peptide level data, so we applied minimal processing described for the scplainer workflow but excluded batch effect removal. PSM-level data were pre-processed by treating zeros as NAs. PSMs were filtered to remove decoys, contaminants, and entries with a mean sample-to-carrier ratio <20%, isolation interference <30%, or FDR >1%. Cells were excluded if they had <1200 peptides, median log intensities <3. PSMs were then aggregated to peptides using median intensities. The resulting dataset, 15443 peptides, was log-transformed. The peptide level data were aggregated to protein groups based on leading protein identifiers. Protein-level intensities were summarized as the median of their peptides. The initial dataset comprised 1966 protein groups across 607 cells (85 LSC and 522 CD38+). Data was split by cell type, and we computed both Spearman and Pearson correlation matrices. This pipeline yielded six final matrices: two quantitative matrices (1966 proteins × 85 LSC; 1966 proteins × 522 CD38+) and four correlation matrices (Pearson and Spearman for both cell types).

**Original** Quantified data were retrieved at the protein level. The initial dataset comprised 2723 protein groups across 543 cells (76 LSC and 467 CD38+). In the original study, the data were normalized by the sample median at the protein level. Missing values were imputed by k-NN (k = 5). Batch effects were corrected at the protein level by median normalization.

Data was split by cell types. We then computed both Spearman and Pearson correlation matrices. This pipeline yielded six final matrices: two quantitative matrices (2723 proteins × 76 LSC; 2723 proteins × 467 CD38+) and four correlation matrices (Pearson and Spearman for both conditions).

**scplainer** PSM-level data were pre-processed by treating zeros as NAs. PSMs were filtered to remove decoys, contaminants, and entries with a mean sample-to-carrier ratio <20%, isolation interference <30%, or FDR >1%. Cells were excluded if they had <1200 peptides or median log intensities <3. PSMs were then aggregated to peptides using median intensities. The resulting dataset, 15443 peptides, was log-transformed. Modeling incorporated median cell intensity, MS run, and cell types. After removing peptides with $n/p < 3$, 9538 peptides were retained for the analysis. The peptide level data were aggregated to protein groups based on leading protein identifiers. Protein-level intensities were summarized as the median of their peptides. The initial dataset comprised 1966 protein groups across 607 cells (85 LSC and 522 CD38+). Data was split by cell type, and we computed both Spearman and Pearson correlation matrices. This pipeline yielded six final matrices: two quantitative matrices (1966 proteins $\times$ 85 LSC; 1966 proteins $\times$ 522 CD38+) and four correlation matrices (Pearson and Spearman for both cell types).

For the module detection methods that cannot tolerate missingness, proteins were filtered based on missingness thresholds of 62.4% for LSC and 62.7% for CD38+. For the remaining proteins (1142 in LSC and 1117 in CD38+), we computed both Spearman and Pearson correlation matrices. To generate complete quantitative profiles, missing values in the filtered matrices were imputed using a sample-wise k-nearest neighbors (k-NN) approach ($k = 15$). This pipeline yielded six final matrices: two quantitative matrices (1142 proteins $\times$ 85 LSC; 1117 proteins $\times$ 522 CD38+ cell types) and four correlation matrices (Pearson and Spearman for both conditions).

**omicsGMF** Peptide-level data were obtained following the same pre-processing and quality control steps applied to the PSM data in the scplainer workflow. Log-transformed peptide intensities were filtered to allow a maximum of 90% missingness. We applied generalized matrix factorization (GMF) using a Gaussian family model to account for technical covariates, including median cell intensity and MS run. The optimal number of latent components was determined through deviance residual analysis (using runRankGMF with 20 components) and set to 3. Batch correction was achieved by subtracting the technical components ($X\beta$) from the observed intensities. The resulting batch-corrected peptide matrix was aggregated to protein groups based on ‘Master.Protein.Accessions’ using median intensity summarization. After splitting by cell type (LSC and BLAST CD38+), we computed Spearman and Pearson correlation matrices. This pipeline yielded six final matrices: two quantitative matrices and four correlation matrices for both cell populations.

##### Krull et al. (2024)

**No batch correction** There was no batch corrected peptide level data, so we applied minimal processing described for the scplainer workflow but excluded batch effect removal. PSM-level data were pre-processed by treating zeros as NAs. PSMs were filtered to remove decoys and contaminants. Cells were excluded if they had <750 peptides or median log intensities >6.5. PSMs were then aggregated to peptides using median intensities. The resulting dataset, 6990 peptides, was log-transformed. The peptide level data were aggregated to protein groups based on leading protein identifiers. Protein-level intensities were summarized as the median of their peptides. The initial dataset comprised 1490 protein groups across 129 cells. Data was split by treatment condition, and we computed both Spearman and Pearson correlation matrices. This pipeline yielded six final matrices: two quantitative matrices (1490 proteins $\times$ 62 control; 1490 proteins $\times$ 67 IFN$\gamma$ treated cells) and four correlation matrices (Pearson and Spearman for both conditions).

**Original** Quantified data were retrieved at the protein level. The initial dataset comprised 1553 protein groups across 143 cells (71 control and 72 IFN$\gamma$ treated cells). In the original study, the data were normalized using directLFQ. Missing values were imputed by the lowest intensity in the dataset. No batch correction method was used other than directLFQ normalization.

Data was split by treatment condition. We then computed both Spearman and Pearson correlation matrices. This pipeline yielded six final matrices: two quantitative matrices (1553 proteins $\times$ 71 control; 1553 proteins $\times$ 72 IFN$\gamma$ treated cells) and four correlation matrices (Pearson and Spearman for both conditions).

**scplainer** PSM-level data were pre-processed by treating zeros as NAs. PSMs were filtered to remove decoys and contaminants. Cells were excluded if they had <750 peptides or median log intensities >6.5.

PSMs were then aggregated to peptides using median intensities. The resulting dataset, 6990 peptides, was log-transformed. Modeling incorporated median cell intensity, MS run, and cell type. After removing peptides with $n/p < 2$, 4440 peptides were retained for the analysis. The peptide level data were aggregated to protein groups based on leading protein identifiers. Protein-level intensities were summarized as the median of their peptides. The initial dataset comprised 1490 protein groups across 129 cells. Data was split by treatment condition, and we computed both Spearman and Pearson correlation matrices. This pipeline yielded six final matrices: two quantitative matrices (1490 proteins $\times$ 62 control; 1490 proteins $\times$ 67 IFN$\gamma$ treated cells) and four correlation matrices (Pearson and Spearman for both conditions).

For the module detection methods that cannot tolerate missingness, proteins were filtered based on missingness thresholds of 71% for control and 67% for IFN$\gamma$ treated cells. For the remaining proteins (752 in control and 762 in IFN$\gamma$ treated), we computed both Spearman and Pearson correlation matrices. To generate complete quantitative profiles, missing values in the filtered matrices were imputed using a sample-wise k-nearest neighbors (k-NN) approach ($k = 15$). This pipeline yielded six final matrices: two quantitative matrices (752 proteins $\times$ 62 control; 762 proteins $\times$ 67 IFN$\gamma$ treated cells) and four correlation matrices (Pearson and Spearman for both conditions).

**omicsGMF** Peptide-level data were obtained following the same pre-processing and quality control steps applied to the PSM data in the scplainer workflow. Log-transformed peptide intensities were filtered to allow a maximum of 95% missingness. We applied generalized matrix factorization (GMF) using a Gaussian family model to account for technical covariates, including median cell intensity and date of acquisition. The optimal number of latent components was determined through deviance residual analysis (using runRankGMF with 20 components) and set to 5. Batch correction was achieved by subtracting the technical components ($X\beta$) from the observed intensities. The resulting batch-corrected peptide matrix was aggregated to protein groups based on ‘Protein.Ids’ using median intensity summarization. After splitting by treatment condition (control and IFN$\gamma$ treated), we computed Spearman and Pearson correlation matrices. This pipeline yielded six final matrices: two quantitative matrices and four correlation matrices for both cell populations.

##### Specht et al. (2021)

**No batch correction** Quantified data were retrieved at the peptide level and aggregated to protein groups based on leading protein identifiers. Protein-level intensities were summarized as the median of their peptides. The initial dataset comprised 3042 protein groups across 1490 cells (1096 macrophages and 394 monocytes). Data was split by cell type, and proteins were filtered based on missingness thresholds of 73% for macrophages and 75% for monocytes; these specific cut-offs were empirically determined to maximize proteome coverage while ensuring pairwise observations for the generation of complete correlation matrices. For the remaining proteins (690 in macrophages and 728 in monocytes), we computed both Spearman and Pearson correlation matrices. To generate complete quantitative profiles, missing values in the filtered matrices were imputed using a sample-wise k-nearest neighbors (k-NN) approach ($k = 15$). This pipeline yielded six final matrices: two quantitative matrices (690 proteins $\times$ 1096 macrophages; 728 proteins $\times$ 394 monocytes) and four correlation matrices (Pearson and Spearman for both conditions).

**Original** Quantified data were retrieved at the protein level. The initial dataset comprised 3042 protein groups across 1490 cells (1096 macrophages and 394 monocytes). In the original study, the data were normalized by the sample median and feature mean at the peptide and protein levels. Missing values were imputed by k-NN (k = 3). Batch effects were corrected at the PSM level using reference channel and at the protein level using ComBat.

Data was split by cell type. We then computed both Spearman and Pearson correlation matrices. This pipeline yielded six final matrices: two quantitative matrices (3042 proteins $\times$ 1096 macrophages; 3042 proteins $\times$ 394 monocytes) and four correlation matrices (Pearson and Spearman for both cell types).

**scplainer** PSM-level data were pre-processed by treating zeros as NAs. PSMs were filtered to remove decoys, contaminants, and entries with a sample-to-carrier ratio <5%, spectral purity <60%, or FDR >1%. Cells were excluded if they had <600 peptides, median log intensities <6, or a CV >60%. PSMs were then aggregated to peptides using median intensities. The resulting dataset, 12030 peptides, was log-transformed. Modeling incorporated median cell intensity, MS run, and cell type. After removing peptides with $n/p < 2$, 5385 peptides were retained for the analysis. The peptide level data were aggregated to protein groups based on leading protein identifiers. Protein-level intensities were summarized as the median of their peptides. The initial dataset comprised 2554 protein groups across 1469 cells (1073 macrophages and 396 monocytes). Data was split by cell type, and we computed both Spearman and Pearson correlation matrices. This pipeline yielded six final matrices: two quantitative matrices (2554 proteins $\times$ 1073 macrophages; 2554 proteins $\times$ 396 monocytes) and four correlation matrices (Pearson and Spearman for both conditions).

For the module detection methods that cannot tolerate missingness, proteins were filtered based on missingness thresholds of 76% for macrophages and 74% for monocytes. For the remaining proteins (630 in macrophages and 602 in monocytes), we computed both Spearman and Pearson correlation matrices. To generate complete quantitative profiles, missing values in the filtered matrices were imputed using a sample-wise k-nearest neighbors (k-NN) approach ($k = 15$). This pipeline yielded six final matrices: two quantitative matrices (630 proteins $\times$ 1073 macrophages; 602 proteins $\times$ 396 monocytes) and four correlation matrices (Pearson and Spearman for both conditions).

**omicsGMF** Peptide-level data were obtained following the same pre-processing and quality control steps applied to the PSM data in the scplainer workflow. Log-transformed peptide intensities were filtered to allow a maximum of 90% missingness. We applied generalized matrix factorization (GMF) using a Gaussian family model to account for technical covariates, including median cell intensity, TMT Channel, and MS Set. The optimal number of latent components was determined through deviance residual analysis (using runRankGMF with 20 components) and set to 5. Batch correction was achieved by subtracting the technical components ($X\beta$) from the observed intensities. The resulting batch-corrected peptide matrix was aggregated to protein groups using median intensity summarization. After splitting by cell type (macrophages and monocytes), we computed Spearman and Pearson correlation matrices. This pipeline yielded six final matrices: two quantitative matrices and four correlation matrices for both cell populations.

##### Woo et al. (2022)

**No batch correction** Quantified data were retrieved at the peptide level and aggregated to protein groups based on leading protein identifiers. Protein-level intensities were summarized as the median of their peptides. The initial dataset comprised 1984 protein groups across 103 cells (54 control and 49 LPS-treated cells). Data was split by treatment condition, and proteins were filtered based on missingness thresholds of 69% for control and 66% for 48 hours LPS treated cells; these specific cut-offs were empirically determined to maximize proteome coverage while ensuring pairwise observations for the generation of complete correlation matrices. For the remaining proteins (109 in control and 216 in 48 hours LPS-treated cells), we computed both Spearman and Pearson correlation matrices. To generate complete quantitative profiles, missing values in the filtered matrices were imputed using a sample-wise k-nearest neighbors (k-NN) approach ($k = 15$). This pipeline yielded six final matrices: two quantitative matrices (109 proteins $\times$ 54 control; 216 proteins $\times$ 49 LPS-treated cells) and four correlation matrices (Pearson and Spearman for both conditions).

**Original** Quantified data were retrieved at the protein level. The initial dataset comprised 1888 protein groups across 103 cells (54 control and 49 LPS-treated cells). This data was not imputed in the original pre-processing. In the original study, the data were quantile normalized and batch effects were corrected at the protein level using ComBat. For the module detection methods that cannot tolerate missingness, proteins were filtered based on missingness thresholds of 71% for control and 66% for 48 hours LPS treated cells.

Data was split by treatment condition. We then computed both Spearman and Pearson correlation matrices. This pipeline yielded six final matrices: two quantitative matrices (361 proteins × 54 control; 606 proteins × 49 LPS-treated cells) and four correlation matrices (Pearson and Spearman for both conditions).

**scplainer** PSM-level data were pre-processed by treating zeros as NAs. PSMs were filtered to remove decoys and contaminants. Cells were excluded if they had <400 peptides. PSMs were then aggregated to peptides using median intensities. The resulting dataset, 9926 peptides, was log-transformed. Modeling incorporated median cell intensity, MS run, and treatment condition. After removing peptides with $n/p < 2$, 4040 peptides were retained for the analysis. The peptide level data were aggregated to protein groups based on leading protein identifiers. Protein-level intensities were summarized as the median of their peptides. The initial dataset comprised 972 protein groups across 92 cells. Data was split by treatment condition, and we computed both Spearman and Pearson correlation matrices. This pipeline yielded six final matrices: two quantitative matrices (972 proteins × 44 control; 972 proteins × 48 LPS-treated cells) and four correlation matrices (Pearson and Spearman for both conditions).

For the module detection methods that cannot tolerate missingness, proteins were filtered based on missingness thresholds of 69% for both conditions. For the remaining proteins (363 in control and 615 in 48 hours LPS treated cells), we computed both Spearman and Pearson correlation matrices. To generate complete quantitative profiles, missing values in the filtered matrices were imputed using a sample-wise k-nearest neighbors (k-NN) approach ($k = 15$). This pipeline yielded six final matrices: two quantitative matrices (363 proteins × 44 control; 615 proteins × 48 LPS-treated cells) and four correlation matrices (Pearson and Spearman for both conditions).

**omicsGMF** Peptide-level data were obtained following the same pre-processing and quality control steps applied to the PSM data in the scplainer workflow. Log-transformed peptide intensities were filtered to allow a maximum of 90% missingness. We applied generalized matrix factorization (GMF) using a Gaussian family model to account for technical covariates, including median cell intensity and Chip. The optimal number of latent components was determined through deviance residual analysis (using runRankGMF with 20 components) and set to 7. Batch correction was achieved by subtracting the technical components ($X\beta$) from the observed intensities. The resulting batch-corrected peptide matrix was aggregated to protein groups based on Leading.razor.protein using median intensity summarization. After splitting by treatment condition (control and 48 hours LPS treated), we computed Spearman and Pearson correlation matrices. This pipeline yielded six final matrices: two quantitative matrices and four correlation matrices for both cell populations.

#### Supplementary Note 2: Module detection methods

This note describes the nine module detection methods evaluated in this study and the choices we made when implementing them. For each method we state what algorithm looks for, how it is implemented here, and which settings were varied in the parameter grid search (Table 3).

##### Hierarchical clustering

Hierarchical clustering operates on a protein-by-protein dissimilarity matrix, computed as $d = 1 - r$, where $r$ is the Pearson or Spearman correlation coefficient. Hierarchical clustering builds a nested hierarchy of clusters; each protein starts as its own cluster, and the two most similar clusters are merged repeatedly until a single cluster remains. We use average linkage, which defines the distance between two clusters as the mean distance over all pairs of proteins across them. Modules are extracted from the resulting dendrogram with dynamic tree cutting by setting minimum module size parameter. We varied correlation type (Pearson or Spearman) and minimum module size.

##### Agglomerative nesting

Agglomerative nesting operates on a protein-by-protein similarity matrix, computed as $d = 1 - r$, where $r$ is the Pearson or Spearman correlation coefficient. Agglomerative nesting follows the same average-linkage procedure as hierarchical clustering, but is computed with a different implementation. The two implementations construct the underlying dendrogram with different internal merge orderings and branch arrangements. Similarly, modules are extracted from the resulting dendrogram with dynamic tree cutting by setting minimum module size parameter. We varied correlation type (Pearson or Spearman) and minimum module size.

##### Differential hierarchical clustering

This method targets proteins whose correlation structure is rewired between two conditions, rather than proteins that are correlated in a single condition. We re-implemented the approach of Khan et al. (2025) in R. Correlations are computed separately per condition and their squared difference ($Rd^2$) is used as the input dissimilarity, so that a pair of proteins is clustered together only if their relationship changes. Two filters are applied: a protein must be observed in at least 30 cells overall and have at least 4 valid observations in each condition. Only proteins in the top 50% of the mean change distribution are retained for clustering, focusing on the most dynamic part of the proteome. Modules are extracted from the resulting dendrogram with dynamic tree cutting by setting minimum module size parameter. We varied correlation type (Pearson or Spearman) and minimum module size.

##### Weighted gene co-expression network analysis (WGCNA)

WGCNA treats the correlation matrix as a weighted network. Correlations are first raised to a power, $a_{ij} = |r_{ij}|^{\beta}$ (soft threshold), which emphasize the contrast between strong and weak correlations without imposing a hard cutoff; $\beta$ is chosen with `pickSoftThreshold` over $\beta = 1 : 20$ as the smallest power for which the network approximates scale-free topology, so the choice is data-driven rather than fixed. The adjacency is then converted into a topological overlap measure (TOM) dissimilarity, which considers not only whether two proteins are directly correlated but also whether they share neighbors in the network; this makes modules more robust to individual spurious correlations. Modules are extracted from the resulting dendrogram with dynamic tree cutting by setting minimum module size parameter. We varied correlation type (Pearson or Spearman), network-type (signed or unsigned) and minimum module size.

##### Differential co-expression (DiffCoEx)

DiffCoEx extends WGCNA to the two-condition setting, and is the network-based counterpart to the differential hierarchical clustering. A signed adjacency $\text{sign}(r) \cdot r^2$ is computed per condition, preserving the direction of a correlation with its magnitude, and modules are detected on the dissimilarity derived from the difference between the two adjacencies, $|Adj_1 - Adj_2|/2$. A single $\beta$ is selected for both conditions: we take the smallest power satisfying the scale-free criterion in both, so that the differential measure is not driven by one condition simply having higher baseline connectivity. Modules are extracted from the resulting dendrogram with dynamic tree cutting by setting minimum module size parameter. We varied correlation type (Pearson or Spearman) and minimum module size.

##### Independent component analysis-based clustering (ICAclust)

ICAclust operates on a protein-by-cell quantitative matrix (Table 2). It assumes that the observed protein profiles are mixtures of a smaller number of underlying source signals, which may correspond to distinct biological processes. Unlike principal component analysis, which extracts orthogonal axes of maximal variance, ICA extracts components that are maximally non-Gaussian and statistically independent. We first run singular value decomposition (SVD) to obtain the cumulative variance explained, and set the number of components $K$ to the smallest number reaching a user-defined variance threshold (`var_thr`); this prunes low-variance noise before decomposition. Proteins are then clustered by their loading profiles across the $K$ components using hierarchical clustering with Ward's method, and modules are extracted with dynamic tree cutting. Clustering is thus driven by shared component loadings rather than by pairwise correlation. We varied variance threshold (0.5-0.8) and minimum module size.

##### Self-organizing maps (SOM)

SOM operates on a protein-by-cell quantitative matrix (Table 2). It is an unsupervised neural network that projects high-dimensional data onto a low-dimensional grid while preserving topology: proteins with similar quantitative profiles across cells are assigned to the same grid unit or to neighboring units. Each unit is treated as a module. The partition reflects the overall structure of the data rather than pairwise correlations. Units smaller than the minimum module size are discarded. We varied grid dimensions (6, 7 and 8) and minimum module size.

##### Spectral clustering

Spectral clustering operates on a protein-by-cell quantitative matrix (Table 2). It represents proteins as nodes of a graph and clusters them in a space derived from the graph's eigenvectors rather than in the original correlation space. We build the affinity graph which uses a k-nearest-neighbor construction; this keeps the graph sparse and preserves local neighborhood structure, so that similarity is judged relative to each protein's own neighborhood. The normalized graph Laplacian (`type = 3`) is computed and the data projected onto its first $K$ eigenvectors, after which cluster assignment is driven by graph connectivity rather than global distance. Modules below the minimum module size are pruned. We varied number of clusters and minimum module size.

##### Penalized weighted normalized cut (PWNCut)

PWNCut operates on a protein-by-cell quantitative matrix (Table 2). It also treats the feature space as a weighted graph, and partitions it by minimizing the edge weight between modules relative to the weight within them. Its distinguishing property in this study is that it produces overlapping modules: rather than assigning each protein to a single module, it returns a membership weight matrix $W$. We convert $W$ into module assignments by thresholding, assigning protein $i$ to module $k$ when $w_{ik}$ exceeds the threshold. We varied number of clusters and membership threshold.

#### Supplementary Note 3: Batch effects and protein correlations

We analyzed the macrophage cells of the Specht et al. (2021) to illustrate how batch effects can lead technical protein-protein correlations that propagate into detected protein modules. In the uncorrected data, the combined correlation of protein pair is negative despite within batch correlations are consistently positive (Supplementary Figure 5.1). Following scplainer batch correction, combined and within batch correlations agree in sign and magnitude.

#### Supplementary Figure 5.1: Batch effects reverse a protein-protein correlation

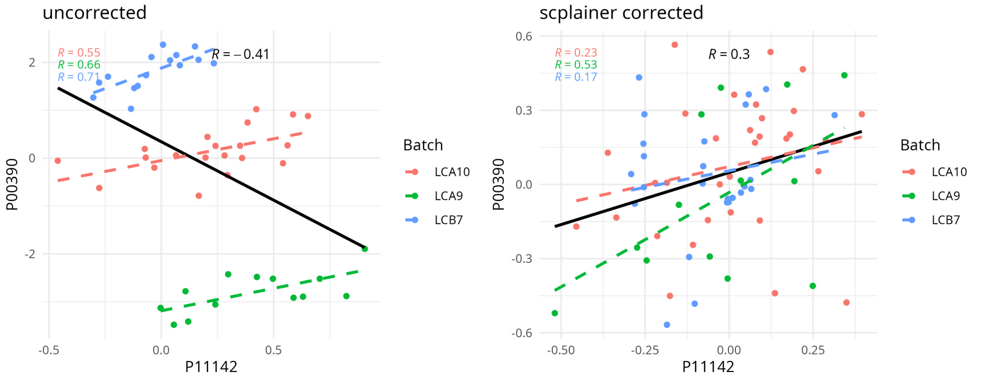

Supplementary Figure 5.1. Batch-driven correlation between an example protein pair before and after batch correction. Scatter plots show the joint relative abundance of proteins P11142 and P00390 across cell from the macrophage cells of Specht et al. (2021), colored by batches in uncorrected data (left) and scplainer corrected data (right). Pearson correlation coefficients are reported for each batch (colored) and the combined data (black).

In the uncorrected data, the combined correlation of protein pair is positive despite within batch correlations are consistently less correlated (Supplementary Figure 5.2). Following scplainer batch correction, combined and within batch correlations agree in magnitude.

#### Supplementary Figure 5.2: Batch effects inflate a protein-protein correlation

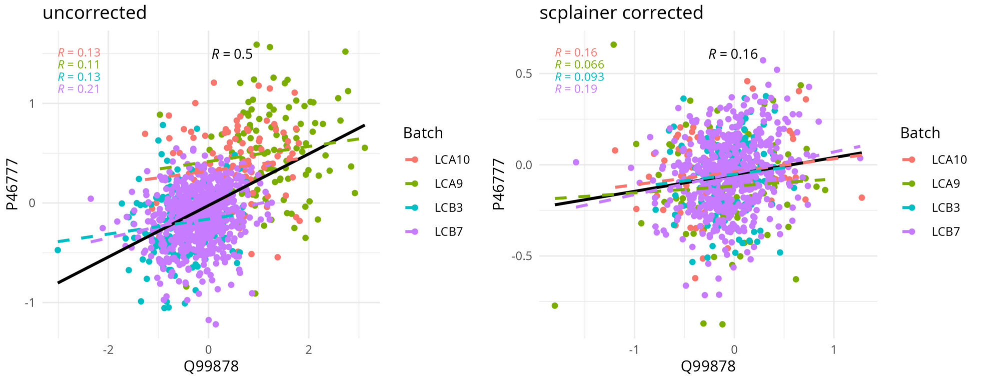

Supplementary Figure 5.2. Batch-driven correlation between an example protein pair before and after batch correction. Scatter plots show the joint relative abundance of proteins P46777 and P99878 across cell from the macrophage cells of Specht et al. (2021), colored by batches in uncorrected data (left) and scplainer corrected data (right). Pearson correlation coefficients are reported for each batch (colored) and the combined data (black).

We detected protein modules using uncorrected data to show how such confounded correlations propagate to the module level. We then visualized correlation matrix before and after batch correction by a heatmap (Supplementary Figure 5.3). Correlations are stronger in the uncorrected data than after scplainer batch correction, illustrating how batch effects can inflate pairwise correlations to drive formation of batch effect driven protein modules.

#### Supplementary Figure 5.3: A batch-driven protein module before and after correction

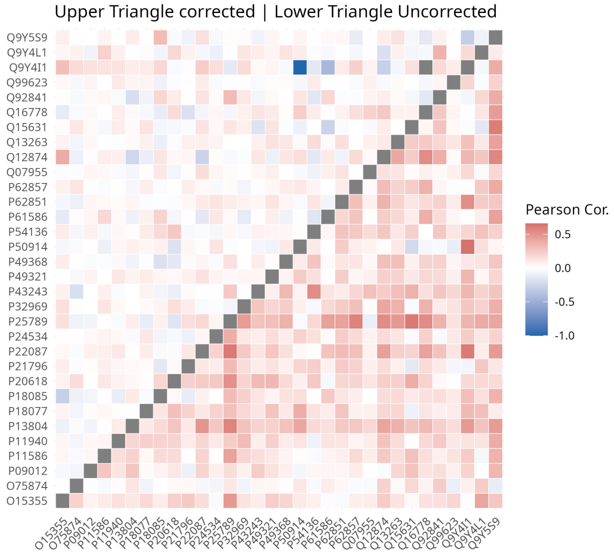

Supplementary Figure 5.3. An example batch-driven protein module before and after correction. Heatmap shows pairwise Pearson correlation coefficients among the proteins of a module detected in the uncorrected data. The lower triangle shows correlations computed from the uncorrected data; the upper triangle shows correlations for the same protein pairs after scplainer batch correction.
